# UniCon-IGS: A Reproducible Snakemake Workflow for Universal (3-domain) Amplicon Analysis with Internal Genomic Standards

**DOI:** 10.64898/2026.12.04.771461

**Authors:** Nathan LR Williams, Qicheng Bei, Alexandra E. Jones-Kellett, Yubin Raut, Jed Fuhrman, Jesse McNichol

**Affiliations:** Department of Biological Sciences–Marine and Environmental Biology, University of Southern California, Los Angeles, CA 90026, United States; Department of Earth, Atmospheric, and Planetary Sciences, Massachusetts Institute of Technology, Cambridge, MA 02139, United States; Biology Department, Woods Hole Oceanographic Institution, Woods Hole, MA 02543 United States; Department of Oceanography, University of Hawai‘i at Mānoa, Honolulu, HI 96822, USA; Biology Department, St. Francis Xavier University, Antigonish, NS B2G 2W5, Canada

## Abstract

Obtaining quantitative measurements of microscopic plankton in marine systems is critical for understanding how they impact global biogeochemical cycles. PCR amplicon sequencing is commonly used to quantify marine biodiversity, but methodological choices (PCR primers and size fractionation) often result in the separate quantification of Eukaryotes and Prokaryotes, despite being part of one interacting ecosystem. This separate quantification distorts our perspective of natural ecosystems, resulting in datasets that are not intercomparable. In addition, amplicon sequencing is often analysed only as relative abundances which are difficult to convert to absolute quantities. Recently, methods have been developed for 3-domain universal primers (515F-Y/926R) that simultaneously quantify Prokaryotes and Eukaryotes in one PCR assay. To improve access to bioinformatic methods for such datasets, we present UniCon-IGS - a fully reproducible snakemake implementation of a previously published bash workflow. To obtain a holistic ecosystem census, our pipeline corrects and merges 16S and 18S data into a 3-domain table and optionally applies internal genomic standard corrections to obtain absolute gene copies per unit sample. UniCon-IGS retains >70% of 18S sequences (compared to negligible recovery by standard pipelines), recovers mock communities as expected, and produces absolute abundances that agree with flow cytometry measurements. In addition, a newly devised web-interface simplifies configuration and database preparation, with presets enabling direct intercomparison with the Global rRNA Universal Metabarcoding of Plankton (GRUMP) database. In addition, we have designed UniCon-IGS to be easily modifiable (e.g. for different primers or internal standards), making it a tool of broad utility for scientists conducting metabarcoding assays.

## Introduction

Scientists have quantified microorganisms for over a hundred years^1^, and this quantification is integral to our understanding of how they impact essential planetary processes that make Earth habitable^2,3^. Specifically in the ocean, quantification of plankton has led to the realization that they govern essential processes such as the carbon cycle^4–6^. In the earliest research on marine planktonic organisms, quantitative counts of zooplankton and phytoplankton were made with net sampling and light microscopy^7,8^. Much later, direct counts of marine heterotrophic bacteria were made using membrane filtration and epifluorescence microscopy^9,10^. Subsequently, flow cytometry saw the rapid enumeration of picocyanobacteria^11,12^, and imaging flow cytometry, such as the Imaging FlowCytoBot (IFCB), allowed for taxonomically resolved enumeration of larger eukaryotic nano- and microplankton^13^. While these enumeration methods were groundbreaking for the field of ocean microbiology, for the most part, it is difficult to discern many taxa from one another within the realm of larger plankton, let alone the small prokaryotic plankton, which are the most abundant in the ocean.

While these traditional methods are still very relevant, the development of small subunit (16S or 18S) ribosomal RNA sequences as a phylogenetic marker^14^ and subsequent sequencing of environmental rRNA sequences using conserved broad-range PCR primers^15–17^ has ushered in a new era in microbial ecology, leading to the discovery of a plethora of previously-unknown plankton that are key to the oceans biogeochemical cycles. With the advent of high throughput sequencing, it is now possible to use rRNA or other marker genes to cheaply and efficiently quantify plankton communities in the ocean. Modern “denoising” algorithms, such as the Divisive Amplicon Denoising Algorithm (DADA) in the statistical package DADA2^18^, allow these sequences to be differentiated into amplicon sequence variants (ASVs), which have the specific advantage of being single-nucleotide resolution amplicons with reproducible identities^19^. These can allow accurate quantification of many species of microbial prokaryotes and eukaryotes, particularly with the addition of genomic internal standards, such as in a recent study which, with the addition of three genomic standards at the point of cell lysis during DNA extraction, have shown to quantify marine cyanobacteria with a strong correlation to an entirely independent measure of cyanobacteria with flow cytometry^20^, resulting in a much more robust profile of the community.

When quantifying plankton by PCR, there are numerous regions of the rRNA genes that can be targeted. However, most primers only capture one group of organisms robustly (e.g., V9 region for eukaryotes). Therefore, many subdisciplines in biological oceanography choose primers that target regions which only capture their organism/group of interest. This limits one’s view of the organisms that are present in the sample and subsequently the broader ecological interactions that are occurring. This is akin to an ecologist attempting to understand the Savannah ecosystem by counting grass-eating herbivores alone while ignoring the grass itself as well as the predators which eat the herbivores. Therefore, to improve the understanding of microbial life through the analysis of PCR generated amplicons, we have advocated for the use of the 515F-Y/926R universal primers^21^, which target the V4-V5 region of SSU rRNA and simultaneously amplify both the 16S and 18S rRNA genes. The resulting data provides taxonomic profiles of archaea, bacteria and eukaryotes, as well as 16S plastid-derived sequences (representing the chloroplasts of eukaryotic phytoplankton). These primers have been tested in-silico against 300 million metagenomic reads^22^ as well as eukaryotic and prokaryotic mock communities^21,23^. These previous works showed that they not only outperform other widely used primer sets capturing the most plankton sequences in the sunlit ocean (perfectly matching ∼96% of all rRNA sequences)^22^, but they also accurately and quantitatively reflect the composition of rRNA genes in marine samples^20,21,23–25^. There has also been little to no differences observed between community composition when sequencing 515F-Y/926R amplicon libraries with different technologies^26^.

While this three domain sequence approach is powerful, there exist multiple bioinformatic hurdles that cannot be overcome with standard amplicon pipelines. The first two challenges arise because of the difference in the lengths of 515F-Y/926R 16S and 18S amplicons: 16S amplicons are approximately ∼412 bp long (dominant range 400-430 bp) and the 18S amplicons are ∼ 590 bp (dominant range from 575 - 595 bp)^27,28^. When sequencing on a 2 x 250 or 2 x 300 paired end (PE) platform, 16S forward and reverse reads can be trimmed for quality and then merged by overlapping the inside ends of the sequence with a small overlap in the middle, as in standard pipelines^29^. However, given that most 18S sequences are greater than 500 bp in length and that they also need to be trimmed for quality, a required 12 bp overlap will not occur in most cases. Therefore, when applying standard pipelines (requiring very close matches of overlapping forward and reverse reads) to this primer pair, the vast majority of 18S amplicon reads are unable to be merged and so are discarded. Additionally, the difference in length creates an inherent sequencing bias that occurs against the longer 18S amplicon reads on short-read sequencing platforms (noting also that in our experience there is little PCR bias against the shorter amplicons)^30^. Finally, there is no one database that accurately and comprehensively assigns taxonomy to prokaryotes, eukaryotes and eukaryotic plastids derived from diverse aquatic phytoplankton.

To overcome these hurdles, we have designed *The **Uni**versal Ampli**con** pipeline with corrections for 3-domain sequencing / **I**nternal **G**enomic **S**tandards* (UniCon-IGS). A key difference in our pipeline compared to others, is an initial splitting step that separates amplicon reads into 16S and 18S bins. It then denoises, merges and assigns 16S sequence taxonomy using DADA2^18^ and the SILVA database^27^, while it concatenates the 18S sequences with BBTools^31^, denoises them with DADA2, and assigns them taxonomy with PR2^32^. These tables are then merged and a correction is made to adjust for 18S sequencing bias, which increases the 18S read count and decreases the 16S read count. The goal of this correction is to produce data where ratios between 16S and 18S will match that of what was measured prior to sequencing (e.g., with a bioanalyzer trace or similar) which will yield a 3-domain table that is closer to the true ratios present in natural samples. Finally, in more and more ‘omics and amplicon studies^20,24,25,33,34^, genomic internal standards are being used to quantify amplicons in an absolute sense (e.g. copies per unit volume, as opposed to simply relative abundances due to unknown losses in DNA extraction and an unknown PCR amplification factor), by adding them to samples before cell lysis during DNA extractions. Therefore, we have also incorporated a script to calculate copies per unit sample (volume, weight, surface area, etc) if internal standards are used.

Another key advantage of our pipeline is its reproducible software implementation and easy user configuration. The pipeline is fully implemented in snakemake^35^ which allows the user to easily transition between database/software versions, configure core run parameters (e.g., different primer regions), and to submit jobs easily on HPC frameworks (e.g., slurm). We have also built a user-friendly configuration page built in a web-interface (https://www.nathanlrwilliams.com/eASV-Pipeline-Tutorial/), simplifying one of the most difficult aspects of running bioinformatic pipelines – configuration and sample metadata preparation. Our page guides the user through configuration which produces a downloadable directory that is then uploaded to the analysis directory to run the pipeline. Finally, if the user wishes to run the pipeline with the default settings, it will produce ASVs which are directly comparable to the Global rRNA Universal Metabarcoding of Plankton database (GRUMP)^36^, a database of amplicons generated using the 515F-Y/926R primer pair from over 1500 samples in the global ocean, and can be searched for within the GRUMP explorer for global analysis (https://www.nathanlrwilliams.com/GRUMP/). None of these features currently exist in an amplicon pipeline elsewhere.

## Materials and Methods

### Overview

In the design of UniCon-IGS, we sought to overcome several major shortcomings of standard amplicon pipelines that are relevant when processing both 16S and 18S amplicons generated with the 515F-Y/926R primer pair^21^ or other similar universal primers such as 926wf/1392R^37^. The unique features that enable UniCon to deal with such data include: 1) a splitting step, that separates the 16S and 18S reads into different directories so that they can be processed appropriately for their sequence type, 2) a concatenation step for the 18S reads (as they are too long to be merged), and 3) a correction that deals with the length based bias that occurs against 18S amplicons during sequencing. Additionally, because many studies now incorporate internal genomic standards, we designed the pipeline to automatically calculate recovery ratios and convert relative abundances into absolute copies per unit sample (e.g. volume filtered, weight, etc), if given the appropriate data. Finally, we have adapted the original bash implementation of UniCon (https://github.com/jcmcnch/eASV-pipeline-for-515Y-926R) to run in Snakemake^35^, a workflow management system that allows for an easily configured, run, scaled and reproduced pipeline.

### Configuration Webpage

While the repository for the Snakemake workflow is on GitHub (https://github.com/Nwilliams96/UniCon-IGS), one of the most challenging aspects for naïve users is generation of configuration and sample metadata files appropriate to their data. To simplify this process, we have created a configuration webpage (https://www.nathanlrwilliams.com/UniCon-IGS/) which guides users through installation and configuration of their analysis. At the end of this process, a folder is downloaded which includes the config, samples.tsv, and all other necessary information for the pipeline to run. This is then uploaded manually by the user into their working directory (e.g. with scp for a remote server), which is a clone of the GitHub repository labelled after their project name, and contains the appropriate file structure, Snakemake rules, environments, and scripts.

### Configuration file

UniCon is centred around a config file that contains the variable **projectName** which titles the working directory, and is a prefix for outputs, reports, exported files, and computing jobs (making later organization and comparison of output files easier). The config also contains the variable **rawdatadir** which is the directory containing the demultiplexed paired FASTQ files as well as the variables **R1file_ending** and **R2file_ending**, which are the filename suffixes appended to each sample name, allowing the snakemake workflow to locate the forward and reverse FASTQ files in the directory defined by the variable **rawdatadir**. A shared location for software environments is defined by the variable **conda_envs_dir**, which directs the pipeline to the users’ Conda environments and the preferred QIIME2 environment, which can be set with variable **qiime2version**. This is useful as it avoids redundant downloads saving space and time, and ensures that all software will work and be consistent and compatible with the pipeline. The locations of databases are defined by the variable **database_dir** and the pipeline is able to automatically download, train databases *de novo* or use existing databases specified by the user. A number of DADA2 variables can be tweaked within the config by variables such as truncation length (**trunc_len_f/r**), maximum expected errors (**mex_ee_f/r**), minimum overlaps required for merging (**min_overlap**), number of mismatches permitted in the overlap (**max_merge_mismatch**), pooling method (**pooling_method**), number of reads used to learn the DADA2 error model (**n_reads_learn**), and chimera method (**chimera_method**). For information on these parameters please see the DADA2 documentation^18^. Furthermore, the config page has a toggle for genomic internal standards. If selected, it modifies the configuration file so the workflow knows they were used, and opens a configuration section to enter the 16S or 18S copy number, length, and composition of each standard, all of which are key to calculating absolutes as described below. Finally, the config also has a section to enter the picomoles of 16S and 18S molecules measured within the sequencing pool prior to sequencing (e.g. by bioanalyzer or similar), so that 18S bias corrections can be made downstream.

### Samples file

The config website also has a section to generate the samples.tsv file. This file controls which samples are processed, connects Sample IDs to FASTQ filenames, stores sample metadata and (when enabled) provides the amount of genomic internal standard added to each sample in nanograms. It also includes a user-configurable ‘normalisation value’ so that the internal standards will be transformed into the desired units, e.g., the litres of water filtered if calculated for filtered seawater (or other values such as e.g. grams sediment). It also includes the columns condition, latitude, longitude, and depth, which are attributes that can be used to subset and arrange samples when using QIIME2 viewer or within the final report. This file can be altered to include more columns at the user’s discretion for their records, and the preset environmental variables are not required for the pipeline to function.

### DADA2, 18S bias, and internal standard corrections

During the final stages of the pipeline, we make a number of corrections that are unique to UniCon. These include a correction for DADA2 loss and bias against 18S, as well as normalisation using the internal standard recovery ratios. This results in four numerical count columns in the output: **Raw_Sequence_Counts**, **Corrected_dada2_Sequence_Counts**, **Corrected_Sequence_Counts**, and **Copies_mean_BP_DR_TT_recovery_ratio**. The pipeline will only calculate Copies_mean_BP_DR_TT_recovery_ratio if use of internal standards box is checked during configuration. **Copies_mean_BP_DR_TT_recovery_ratio** is not pre-set but is a column name that is generated dynamically from the configured standards that are given to the samples.tsv file (i.e., in this example representing the average of the estimates from the three internal standards BP, DR. and TT). During the internal standard correction, the pipeline uses the internal standard IDs and full SSU rRNA sequences that are supplied in the config files, paired with configured primers and trim lengths to construct a BLAST database containing both full reference and, for 18S standards, the same concatenated forward and reverse read sequence that is generated during the 18S section of the pipeline. Internal standard ASVs are matched to the references at ≥ 99% identity and 100% query coverage and are then used to calculate each genomic internal standards recovery ratio, which are in turn used to calculate absolute abundances (see equations below).

### Database training

UniCon-IGS uses two databases, SILVA^27^ and PR2^32^, for annotation of 16S, plastid 16S and 18S sequences. To avoid needing consistent maintenance, we have included options that are set at configuration allowing the user to: a) use a classifier they have trained (which means to fit a Naive Bayes model using reference sequences and their known taxonomy) and stored locally, b) download a trained classifier and supply the pipeline with a location to store it, or c) use RESCRIPt, to download and train a classifier with the primers. For the 515F-Y/926R primers, a database trained with the primers is used, but for non-default primers, SILVA’s full-length prokaryotic SSU classifier is used. This enables the most flexibility for users to input whichever database version they wish to use, without the user having to wait for developers to update the pipeline.

### Separating 16S and 18S reads with BBSplit

The first script runs Cutadapt^38^, which identifies reads that include the config specified primers, using no-indels to disallow insertions or deletions in primers. The script allows for a 20% mismatch, because the 515F-Y/926R primers are degenerate, occurring in several combinations. If the primer is not found, the sequence is deleted.

After primer removal, Snakemake runs BBSplit^31^ to divide the mixed 16S and 18S reads into separate directories. BBSplit maps the reads simultaneously against a pre-built SILVA-^27^ and PR2-derived^32^ reference database (downloaded and stored from OSF) using BBMap. BBMap first uses k-mer seed matches to identify candidate mapping locations and then calculates a global alignment score between the read as well as each candidate reference sequence. BBSplit assigns each read pair to the reference set producing the best-supported alignment, with reads mapping equally well to multiple reference sets handled according to its cross-reference ambiguity settings. The mapping settings we use are purposefully permissive (**minratio=0.30** and **minid=0.30**) because we only intend for broad separation of 16S and 18S reads rather than taxonomic classification, and do not want to lose any reads unnecessarily at this stage°. In BBMap, **minratio** specifies the minimum fraction of the maximum possible alignment score required to retain a candidate mapping, whereas **minid** is converted internally into an approximate alignment-score threshold. It then compares scores across databases and picks the best-scoring reference set. The outputs are separate FASTQ files for 16S and 18S in different directories.

### Trimming, denoising, chimera removal and taxonomy assignment in QIIME2

Once BBSplit has split reads, the pipeline then runs a different set of prokaryote and eukaryote scripts resulting in two separate output directories: (**results/02-proks**) and (**results/02-euks**), respectively. The first prokaryote script creates a manifest (a tab-delimited file that links the sample ID to the locations of its corresponding FASTQ files). FASTQ files are then imported as a single QIIME 2 artifact and a script is run to produce a figure to visualize read quality in the QIIME 2 viewer. DADA2^18^ is then used to filter, denoise, merge and remove chimeras from the 16S reads. The default configuration truncates the forward and reverse reads to 220 and 180 bp, respectively, although these, and other DADA2 parameters can be changed in the configuration file. We have chosen these trim lengths as they were the longest we could use when processing the GRUMP data^36^ (a large amplicon database with more than 1500 samples taken from the global ocean) through our pipeline, and the truncation lengths needed to be consistent so that all data, notably the eukaryote sequences which are truncated and then concatenated, are comparable (amplicons from the same sequence will result in the exact same ASV, but different truncation lengths would yield different ASVs). If the user keeps these settings, their data will also be comparable to GRUMP.

After truncation, DADA2 filters the reads using the configured quality and expected error criteria (**max_ee**, which we set as 1), learns an error model, infers denoised forward and reverse sequences, merges sufficiently overlapping sequences (12bp overlap with 0 errors), and removes chimeras. This yields exact amplicon sequence variants (ASVs). DADA2 results are then exported as a table, to be used in later corrections. Because we have set strict parameters and will not accept any mismatches in the overlap (and in the rare case of large 16S amplicons that won’t overlap), we have added a separate DADA2 step: all unmerged 16S reads are retained and concatenated with 10 N’s that are temporarily inserted for denoising and chimera handling. The data that was merged is removed from this file, and taxonomy is then annotated as described below. This table is then added to the final Results-Export directory as a supplementary file should a user wish to inspect the taxonomy of non-merging 16S sequences.

Taxonomy is assigned using QIIME2’s **classify-sklearn** naïve Bayes classifier, which is trained on k-mer features from the appropriate reference database. The 16S ASVs are classified independently against both SILVA (preset to v144) and PR2 (preset to v5.1.1). SILVA is used as the baseline taxonomy, while the PR2 assignment will replace the SILVA assignment, only when the PR2 lineage contains the string “**:plas”** (which defines the sequence as having come from a plastid), and its classification threshold is above 0.7, by default. This approach confirms that the chloroplasts identified by SILVA are correct and it also recovers chloroplast sequences that SILVA misidentifies. For SILVA version 144 only, the classifier provides assignment through to the genus level. Separately, the species labels are provided as SILVA-derived assignments when an ASV has an unambiguous exact match in the SILVA 144 species reference and the genus of the match agrees with genus assigned by the classifier. One of the last scripts that is run in the PROK section assigns a finer resolution taxonomy to picocyanobacteria using ProPortal^39^, which resolves to the ecotype level.

The pipeline simultaneously runs the eukaryotic scripts which include again, some preliminary housekeeping scripts. First, a paired end manifest is created and the 18S reads are imported into QIIME2 and a QIIME2 quality visualisation is generated. Next, all reads are trimmed using BBduk to a fixed length (as mentioned earlier, 220 F and 180 R are essential for comparability to our large oceanic metabarcoding database GRUMP but can be changed in the config if desired). Here, BBTools^31^ concatenates the forward and reverse reads together because 18S amplicons are too long to merge via overlap. It is set to use **pad=0** so that there are no Ns or gaps inserted between reads. DADA2 applies the configured expected error filtering, learns an error model, infers the denoised composite ASVs, and removes chimeras. Taxonomy is assigned with PR2 and is currently set to default PR2 v5.1.1.

### Data table merging

Next the 16S and 18S data tables are merged. Within this merge step we add a calculation that accounts for the loss of sequences during denoising and for the bias in sequencing that occurs against the longer 18S sequences (see equations in the corrections section). Once this merging has completed, we run a script to tidy the data frame in an organized long format with columns for each level of taxonomy and information on what database was used to assign taxonomy for that sequence. Both the corrected data and the uncorrected data are included for use at the user’s discretion.

### Correction equations

#### Correction for bias against 18S amplicons during cluster generation in sequencing

We implement two corrections to the data before either calculating relative abundance, or absolute abundance based off internal standard recovery. The first is to adjust for a known, run-specific, bias against longer 18S rRNA sequences during Illumina sequencing^30^, and the second adjusts for differential losses between samples via random variations in sample quality using the DADA2 output statistics^18^. Briefly, for the first adjustment, a measure of the quantity of each 16S and 18S is taken with a Bioanalyzer, Tape Station or equivalent. These fractions are calculated as:

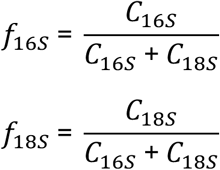

where *f*_16*S*_ and *f*_18*S*_ are the respective rRNA fractions, and *C*_16*S*_ and *C*_18*S*_ are the measured concentrations in nmol L^-1^. These are considered the “expected” outcome from the sequencing run. The same fractions were then calculated after the BBSplit step, which sorts 16S rRNA and 18S rRNA sequences into separate bins in the analysis pipeline, as shown in Figure 1, using the number of 16S and 18S rRNA sequences measured by the sequencer. These sequence fractions were calculated as:

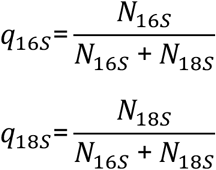

where *q*_16*S*_ and *q*_18*S*_ are the respective sequence fractions, and *N*_16*S*_ and *N*_18*S*_ are the total numbers of 16S and 18S sequences. A correction factor for each sequence type is then calculated as:

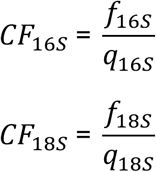

**Figure 1.**
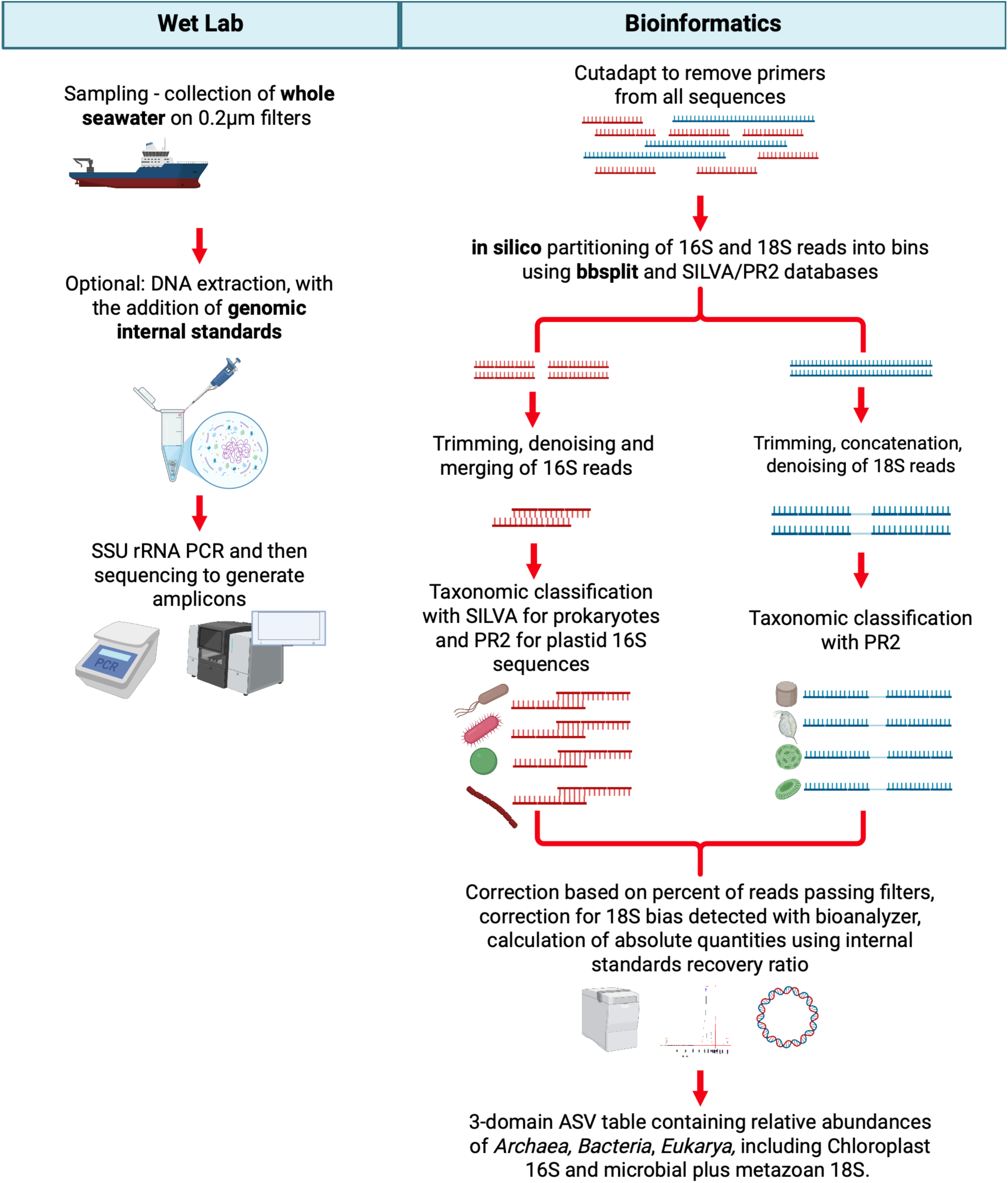
Wet lab and Bioinformatic pipelines.

#### DADA2 correction

The second adjustment is for random variations in sample quality and uses the DADA2 output statistics. To calculate the ratio of reads that passed DADA2 chimera detection, the total number of non-chimeric reads is divided by the initial number of input reads:

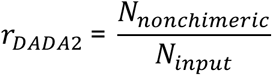

The output read abundance for each sample was then corrected as:

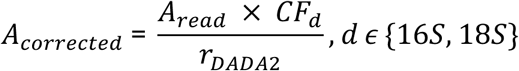

where *A_read_* is the observed read abundance and *CF_d_* is the correction factor for the corresponding 16S or 18S sequence type.

#### Internal Standard Correction

The internal-standard correction generally follows the approach described in *Lin et al., 2019*^40^. This normalization is applied to the DADA2 and bias-corrected data. Copies per unit of ASVs are calculated with the internal standards in two steps. First, the recovery ratio is calculated as:

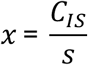

where *C_IS_* is the number of reads recovered for the target ASV after bias correction. The number of internal-standard genome copies added, *s*, was calculated from the mass and genome length of the standard as:

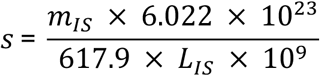

where *m_IS_* is the total internal-standard DNA added in nanograms, *L_IS_* is the internal-standard genome length in base pairs, 6.022 × 10^23^ is Avogadro’s constant, 617.9 is the approximate average molar mass of one base pair in grams per mole, and 10^9^ is the conversion factor from nanograms to grams. ASV copies per L is then calculated by:

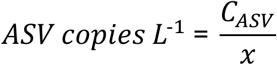

Where *C_ASV_*, is the number of reads recovered for any ASV after bias correction. This equation gives the number of genome copies per unit sample (in this case, per L, but as mentioned above the pipeline is agnostic to the sample normalisation value).

### Final report generation

The final script generates a html report of the read recovery from raw reads to the final product, detailing where reads were lost so that users can troubleshoot easily, should there be concerns about data quality or quantity. It gives an analysis overview, detailing the samples processed, the total reads before and after denoising, the final total unique ASVs and the number of reads retained as a percentage. It also has a reproducibility section which details the parameters used, along with an 18S bias correction factor summary, the amount of ASVs that were cross checked as plastid 16S, a summary of the DADA2 settings used, and the settings used in the configuration such as database and environment versions and paths. Additionally, it includes a summary of the BBSplit assignment, with a drop down of a sample by sample analysis which shows how many reads were removed at the primer-trimming stage and then were unassigned by BBSplit. It also has a summary of where reads were removed by DADA2, including at the filtering, denoising, pair-merging and chimera-removal stages. The report also includes simple summaries of the data, including a bar chart of the 3 domains relative abundance by sample, how many sequences were assigned to 16S, 18S, plastid 16S, mitochondrial 16S, and how many were completely unassigned. Finally, it also includes an interactive taxonomic bar plot, as well as an assessment of how the internal standards performed if they were included.

## Results

### Pipeline performance

We tested the pipelines performance on data from the AMT29 cruise, a published dataset containing samples from a transect in the Atlantic Ocean, that included genomic internal standards^34^. AMT29 had 54 configured samples, and across these samples the median read retention was 74%. At the primer trimming step, 0.6% of reads were lost because the primers were not identified within the sequences and at the BBSplit step, 0.04% of reads were not assigned to either the prokaryotic or eukaryotic bin. The most reads lost in the pipeline, however, were lost during the denoising by DADA2. During filtering, 18.9% of the 26,716,858 16S sequences and 17.0% of the 914,928 18S sequences were removed. At the denoising step, a small amount of 16S sequences were removed (0.5%) compared to 8.5% of the 18S reads. During the pair-merging step, which only applies to the 16S sequences, 1.7% of sequences did not merge without any errors (to ensure high-quality data, DADA2 expects an overlap of 12bp, with zero mismatches) and were removed. Finally, 5.2% of the 16S and 0.2% of the 18S sequences were counted as chimeras and were removed. This resulted in a total retention of 20,148, 816 (75.4%) of 16S reads (9,357 of these reads were from plastids) and 710,759 (77.7%) of 18S reads during the DADA2 denoising process. Per sample data is available in the post run report, and for AMT29 report, see supplementary materials.

To compare the performance of UniCon-IGS to other pipelines, we also analysed the AMT29 data with two common pipelines, nf-core^40^, and Microbiome Helper 2^41^, using the same DADA2 parameters that we did with UniCon. Microbiome Helper 2 retained 0.4% of the 392,873 18S sequences detected by BBSplit, while nf-core retained 0.2%. In comparison, UniCon retained 75.8% of eukaryotic reads, supporting the need for concatenation of the 18S amplicons. The small percentage of 18S that were retained by nf-core and Microbiome Helper 2 analysis were on average 316.6 bp and 310.4 bp long, and represented mainly unidentified eukaryotes, and within the Microbiome Helper 2 analysis a small number of dinoflagellates.

Finally, we tested UniCon’s performance on mock communities for which we had replicates that were sequenced on the same run. This showed the pipeline created no biases for either the even or mixed communities (Figure 2 A-F). When comparing the 16S staggered mock community results to the expected results based on known quantities in the mocks, we observed a Pearson’s r value of 0.942 and a slope of 0.856, and, when comparing the 18S staggered mock community results to the expected results, we observed a Pearson’s r value of 0.862 and a slope of 1.053. This indicates that UniCon robustly processes reads as expected that the anticipated organisms are detected, and that the data are quantitative.

**Figure 2.**
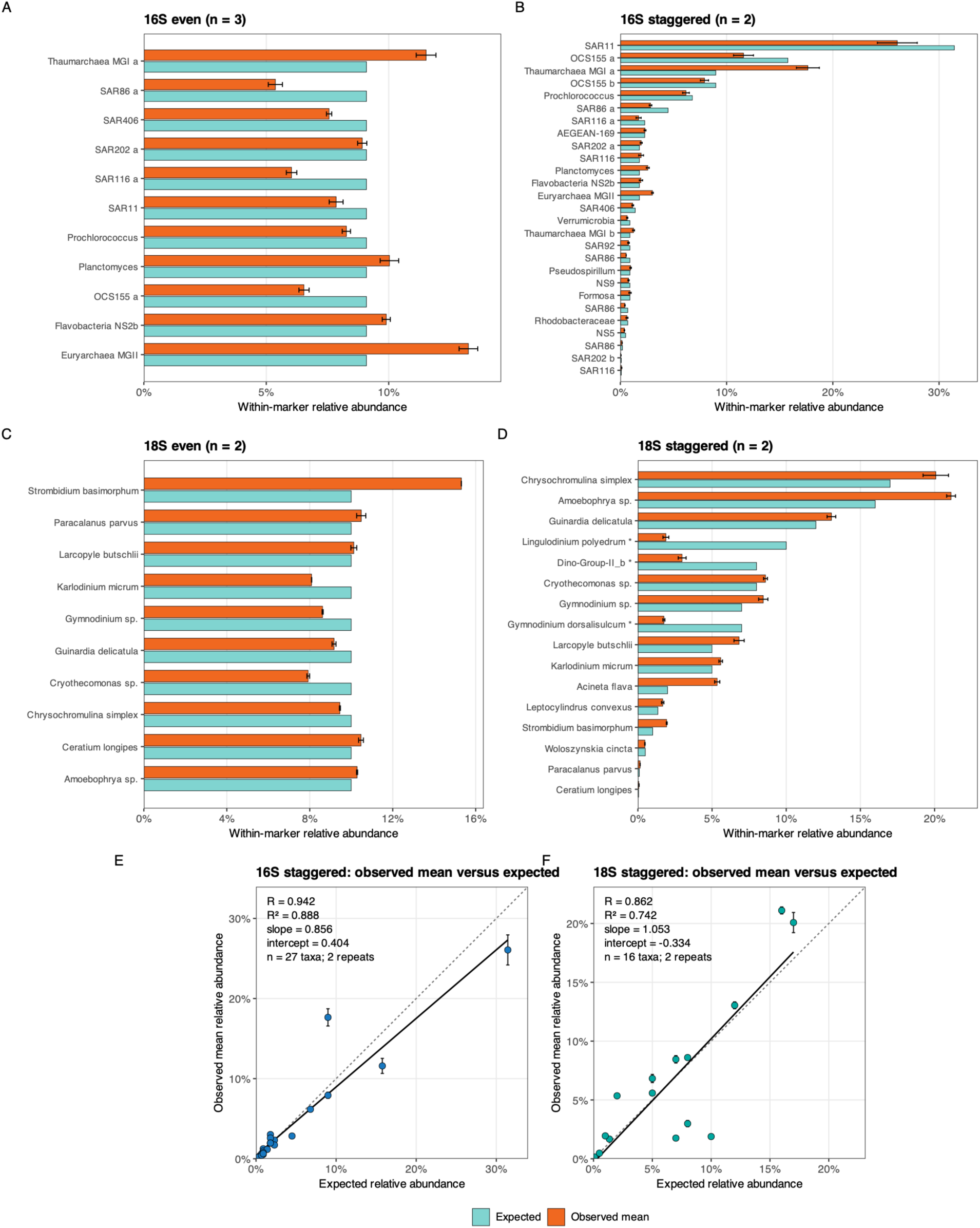
Mock performance. **A)** 16S even mock community, **B)** 16S staggered mock community, **C)** 18S even mock community, **D)** 18S staggered mock community **E)** Regression of 16S staggered mock community, and **F)** Regression of 18S staggered mock community. Mocks are from GRADIENTS 4, as this dataset contained replicate mocks. For all panels the errors bars are depicting the standard error of the technical replicates.

### 18S Sequencing bias

Firstly, we validated the 18S bias and DADA2 correction factors by comparing the total *Synechococcus* amplicons (divided by 2 because most *Synechococcus* have 2 copies of 16S^4243^) uncorrected, DADA2 corrected, and DADA2 plus 18S bias corrected, each normalised with internal standards, to co-localized *Synechococcus* flow cytometry data (taken with a Becton Dickinson FACSort) along the cruise (Figure 3, A-C). While all data had the same Pearson’s r values of 0.975, the slope closest to 1 was the combined DADA2 plus 18S bias corrected data (m = 0.894). The raw data normalised with internal standards was above the line with slope of 1.142 meaning that this under-estimated *Synechococcus*, and the DADA2 (only) corrected was under the line with a slope of 0.823, meaning that it over-estimated *Synechococcus*, which was slightly corrected by reducing the 16S count with the 18S bias correction.

**Figure 3.**
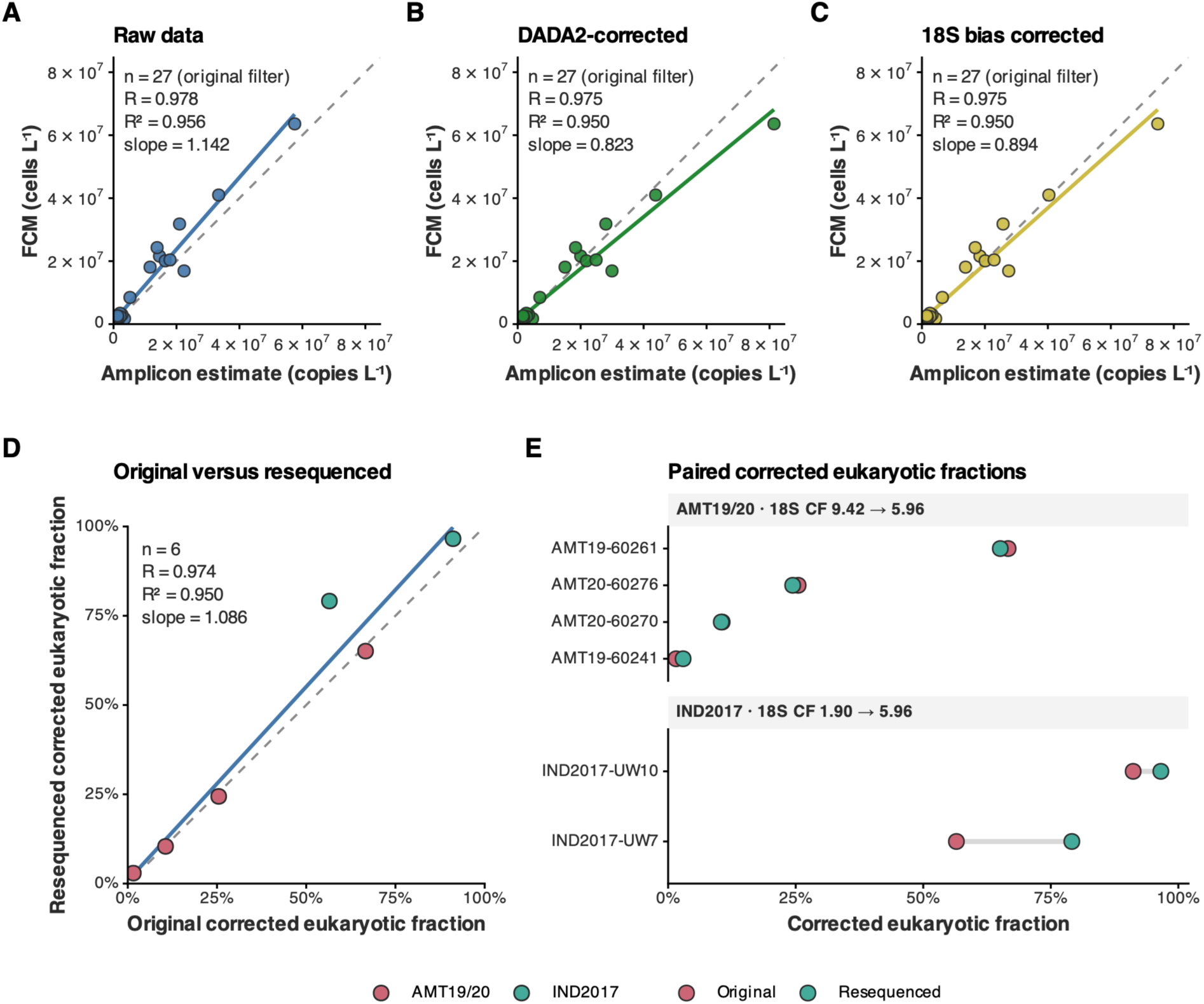
**A-C** are regressions of total *Synechococcus* corrected with internal standards for **A** the raw data, **B** the DADA2 - only corrected and **C** the DADA2 and 18S biased corrected data, against the *Synechococcus* flow cytometry. **D** is a regression of the resequenced and original GRUMP samples with AMT19/20 coloured red and IND2017 coloured blue. **E** is a dot plot of the original (red) and resequenced (blue) GRUMP samples.

To further assess the accuracy of the correction factor, we re-sequenced several samples from the GRUMP dataset^36^ to obtain a new correction factor and compare the two datasets. We chose samples from two of the original sequencing pools but now pooled them together. This meant that we had to calculate a new correction factor, as the original ratio of 16S:18S molecules in the pool would be different to the new one. We used samples from the GRUMP cruise transects AMT19 and AMT20 which had an original correction factor of 0.83 for 16S sequences and 9.42 for 18S sequences, as well as samples from IND 2017 which had an original correction factor of 0.89 for 16S sequences and 1.90 for 18S sequences^36^. The new correction factor was 0.57 for 16S sequences and 5.96 for 18S sequences. With a dramatically different correction factor (3-fold increase for IND 2017 and a ∼30 % decrease for AMT19 and AMT20), the corrected relative abundances of eukaryotes in the original vs. re-sequenced samples were statistically indistinguishable, (linear regression: m = 1.086, p < 0.05, R^2^ = 0.95) (Figure 3, D and E).

### Internal Standard Performance

We assessed the internal standard corrected data by comparing it to flow cytometry (taken with a Becton Dickinson FACSort flow cytometer) for cyanobacteria. We observed a Pearson’s r value of 0.815 and a slope of 1.18 for *Prochlorococcus* and a Pearson’s r value of 0.942 and a slope of and 0.887 *Synechococcus* (Figure 4 C-F). This indicates that internal standard corrected data not only correlates well with a completely independent measure of the same organism, but the quantities are also remarkably similar.

**Figure 4.**
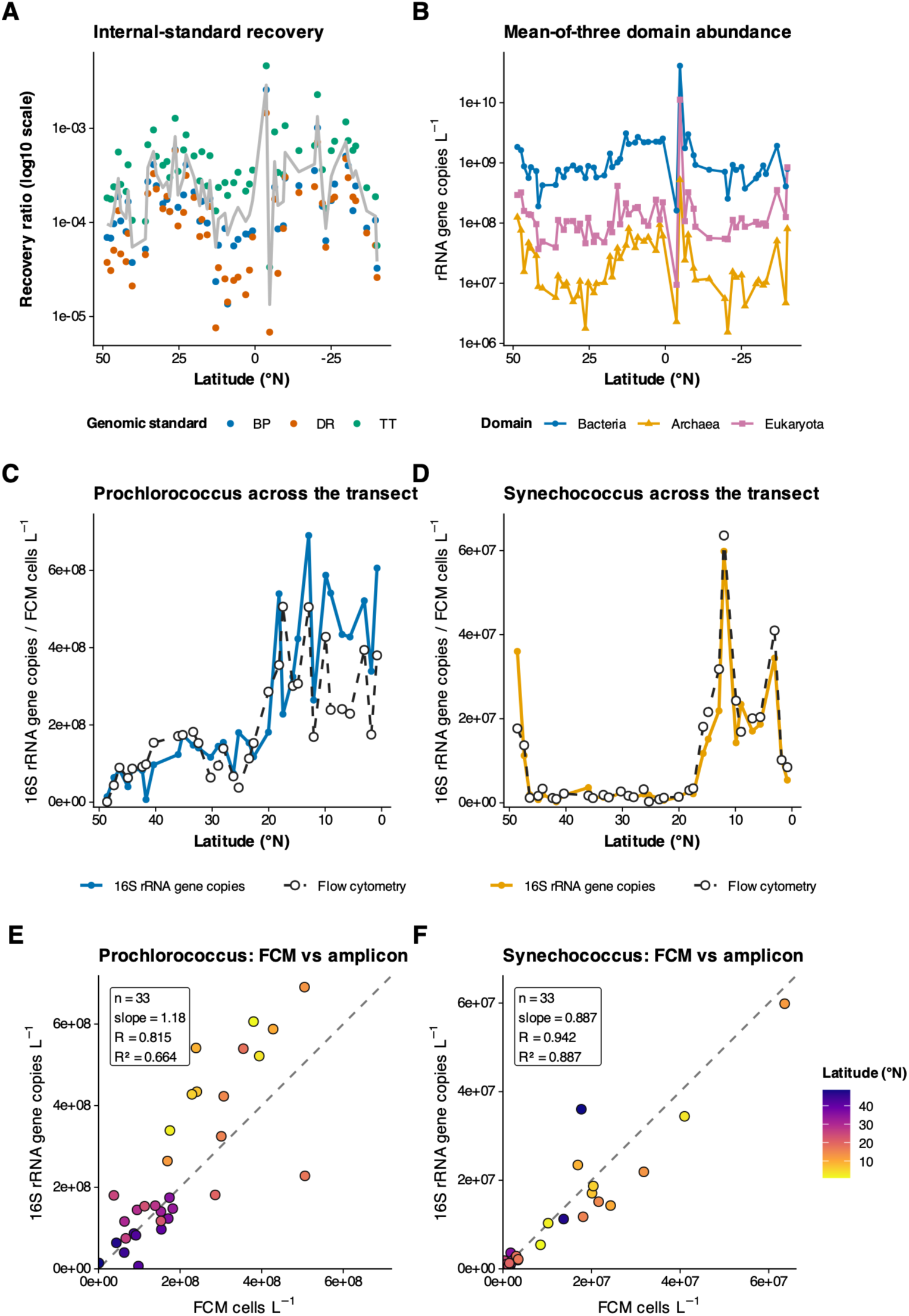
Internal standard validation. **A)** Internal standard recovery ratio variation, grey line is the mean of the three ratios and was used to calculate absolute abundances. **B)** Absolute gene copy numbers L^-1^ of 16S (Bacteria and Archaea) and 18S (Eukaryota). **C) and D)** total *Prochlorococcus* **(C)** and *Synechococcus* **(D)** calculated by 16S rRNA gene amplicons L^-1^ (line) and flow cytometry (points). **E) and F)** Regressions of total *Prochlorococcus* **(E)** and *Synechococcus* **(F)** calculated by 16S rRNA gene amplicons L^-1^ (line) and flow cytometry (points).

## Discussion

### UniCon retains 18S sequences and performs better than other standard pipelines for 3-domain amplicon datasets

Because most standard amplicon pipelines are not designed to retain 18S ASVs when using the 515F-Y/926R universal primers^21^, producing a pipeline that can address this bioinformatic limitation was the major focus of our study. We first assessed UniCon’s performance by investigating where reads were lost at each stage of the pipeline. We observed that negligible number of reads were unassigned and lost during the BBSplit step (0.4%), and that most reads were lost during the DADA2 stage of the pipeline (∼25%).

When DADA2 processes reads, there are four major steps where reads will be removed to optimize the quality of the data, including filtering, denoising, pair-merging (16S only) and chimera removal. Filtering consists of removing reads that contain ambiguous bases, reads truncated below the required length, and reads that exceed the expected error threshold (MaxEE = 2), which is calculated via the quality scores across a read^18^. At this step, a similar amount of 16S and 18S reads were lost (18.9% and 17.0%), indicating that the 16S and 18S reads had analogous quality within this sequencing run. In comparison, at the denoising stage, where DADA2 dereplicates the reads and uses the divisive amplicon denoising algorithm to remove statistically rare and low-quality reads, many more 18S reads were lost than 16S (8.5% compared to 0.5%). The cause of this could be the low 18S per sample sequencing depth, resulting in less repeated evidence supporting each 18S sequence.

Merging, which only happens to the 16S reads because the 18S reads are concatenated, saw 1.7% of the 16S reads lost. Here, DADA2 expects there to be a 12bp overlap with no mismatches. Over 50% of the reads that didn’t merge had a 1-2 bp mismatch in their overlap. The other 50% may have been removed because the matching forward or reverse read may not have passed denoising, or because they didn’t have a 12bp overlap, caused mostly by a truncation length of 220 bp forward and 180 bp reverse. This truncation length means that the primer-removed inserts can be no longer than 388 bp in order to successfully overlap (220+180-12 = 388). Indeed, roughly 1.70% of 515F-Y/926R amplicons in the SILVA database are longer than the 388 bp^27^. Ideally, no truncation would be required, and no reads would be removed due to the limitation of them needing to be 388 bp or shorter, however, when we tested this, even more reads were lost, but at the denoising stage because we allowed poor quality reads to enter the denoising algorithm. To ensure that the least possible amount of data is lost, we included another, separate DADA2 step that concatenates reads that are not merged, and stores them in a supplementary table. We urge users to treat this supplementary table with caution because it not only contains the reads that did not merge because they didn’t have a 12 bp overlap, but it also contains the ones with mismatches in the overlap. So, we have opted for the final output to not include these sequences, but rather they be supplied for the user to decide if they are real and to be used in their analysis.

During chimera removal, fewer 18S reads were removed than 16S reads (0.2% 18S compared to 7% 16S). DADA2 identifies a chimera when a denoised sequence can be reconstructed from the left and right portions of two more-abundant parent sequences. The large difference in sequences that were removed as chimeras may be attributed to many of the potential chimeras having already been removed when denoising. Another possible reason could be the lower depth of 18S reads, which would result fewer detectable “parent” ASVs, or the 16S dataset may contain more abundant repeated sequences.

To test if the UniCon retained more 18S sequences than other commonly used pipelines, we compared UniCon’s performance to nf-core^40^ and Microbiome-Helper-2^41^. We found that little to no 18S sequences were retained by these pipelines with their standard settings in comparison to 75.8% of the 18S sequences being retained by UniCon. These sequences were retained because no attempt to merge them was made, and they were all concatenated (almost all of the 18S amplicons would otherwise be greater than 388bp in length).

Finally, we processed mock communities using UniCon. Overall, we observed excellent performance with a Pearson’s r value of observed vs expected abundances being 0.942 and of 0.862 and slopes of 0.856 and 1.053 for the 16S and 18S staggered mocks respectively (Figure 2). Of note, the three poorly performing dinoflagellate results all have primer mismatches. When these were removed in a study by *Yeh 2021 et al.,*^30^ it greatly improved the R value and slope of this correlation. These results show that there is a tight relationship between the input, known, abundances in the mock communities and the final processed sequences, very similar to those observed by *Parada et al., 2016*, and *Yeh et al., 2018, 2021*^21,23,30^.

### Reproducible correction for the 18S bias allows for recovery of accurate 3-domain ASV tables

When sequencing amplicons produced by the 515-F/926R primers there is a bias against 18S amplicons because they are longer than 16S amplicons. When sequencing on Illumina platforms, the amplicon molecules undergo bridge amplification on the flow cell. The longer 18S molecules form successful, detectable clusters less effectively than the shorter 16S molecules. This bias works slightly differently, but still exists, on AVITI platforms. On AVITI platforms the circularised library molecule constructed by rolling-circle amplification (RCA) to repeatedly copy the original circle into a compact “polony”. Here the DNA polymerase can traverse shorter templates quicker. Therefore, in our pipeline, we correct for the known bias by taking a measurement of the molar ratio between 16S and 18S amplicons, and then the ratio of the 16S and 18S amplicons obtained after the BBSplit step. We are thus able to decrease the 16S reads and increase the 18S reads to obtain the same ratio we had prior to sequencing. After calculating these correction factors for the GRUMP dataset^36^, we observed that they can range from 1.9 to 9.4 for 18S, and 0.59 to 0.90 for 16S.

To validate this correction factor, we re-analysed GRUMP samples from two different runs by resequencing them. We found that the two different correction factors resulted in remarkably similar output data (Figure 3, D and E) showing the robust nature of the correction factor. We do, however, recognize that some users may still wish to not use the merged 16S and 18S data (with the respective corrections). To account for this use case, we have two columns that are produced by the pipeline: **raw_sequence_counts** and **dada2_corrected_sequence_counts**. These two additional columns give the user the choice to use the raw data or the corrected data either corrected solely for sequences lost in the DADA2 pipeline or for both this and the 18S bias. We also recognise that people may not have access to a BioAnalyzer or a TapeStation to measure a molecular ratio of 16S and 18S sequences. We propose that an alternative could be to run a molar even 16S and 18S mock community with an expected 16S:18S ratio of 1:1. A correction could then be made based on how far away that mock is from the 1:1. While unfortunately there was no mixed mock for AMT29, we have tested this with other datasets, for example a recent study in the Labrador Sea (a productive system with a high amount of 18S due to a lot of eukaryotic phytoplankton), and the mock calculated correction for 16S and 18S was 0.73 and 1.60, while the bioanalyzer corrections were 0.70 and 1.94, respectively (Williams, Bei and Fuhrman – unpublished). This bias can also be reduced by performing a gel-based size selection, which has been shown to result in no taxonomic bias^26^, however, this may require a separate 18S genomic standard if the user is hoping to achieve absolute abundances.

We also investigated which correction (raw data, DADA2 loss corrected data and DADA2 loss plus 18S bias corrected data) obtained absolute results that were closest to an independent measure of the cyanobacteria *Synechococcus* made with flow cytometry. The raw data normalised with internal standards was above the line with slope of 1.142, meaning that this under-estimated *Synechococcus*. This under-estimation occurred because many reads were removed during the DADA2 step of the pipeline, and the DADA2 (only) corrected was under the line with a slope of 0.823, meaning that it over-estimated data. Additionally, the data was then inflated by ∼25% to account for reads lost during the DADA2 step, which was improved by reducing the 16S count with the 18S bias correction, resulting in a slope (m = 0.894) closest to the 1:1 of all the corrections. It should be noted that the ratio of 16S:18S will change per sample, particularly in productive regions where there are frequent eukaryotic phytoplankton blooms, or if the samples cross different biomes such as from a polar region to a gyre.

### UniCon-IGS robustly processes data with genomic internal standards, yielding ASV tables quantifying absolute gene copies of taxa per unit sample

While relative abundances of amplicon sequencing data have proven to be critical for our understanding of microbial ecology, they obfuscate the data, leaving important details unknown, and can create misleading conclusions^44^. Therefore, we encourage the use of genomic internal standards which obtain absolute gene copies per unit sample^20,24,25^. Currently, no amplicon sequencing pipelines account for the usage of internal standards, so, we built internal standard correction into UniCon. In short, we create a database of internal standards, using information provided by the user in the configuration online interface, and then we blast the ASVs within the data against this database, resulting in the obtained sequences. These are used along with the knowledge of how many sequences of those internal standards were added by the user to calculate a recovery ratio, which can then be used to calculate absolute abundances of all gene copies per unit volume. It should be noted however, that the recovery ratios of these internal standards can differ substantially (Figure 4 A).

The differences in recovery ratio could occur for a range of reasons. One explanation could be that GC content varies between the three internal standards used. *Blautia producta* has a whole genome GC of 45.72%, it’s amplicon 52.43%, *Deinococcus radiodurans* has 66.66% in its genome and 54.28% in the amplicon, and *Thermus thermophilus* has 69.40% in its genome and 63.79% in its amplicon. GC bias can impact denaturation and primer extension during the amplicon library preparation, and organisms with a higher GC content can have a lower recovery^45,46^. Interestingly however, this does not seem to be the case with our data, considering that *Thermus thermophilus*, which has the highest GC content of all three internal standards, also had the highest recovery ratio. Despite all this, the average of the three genomic internal standard recovery ratios yielded absolute results that were very close to flow cytometry in both our study and that by *Jones-Kellet et al 2024*^20^. Other factors that may impact the recovery ratio and may impact it for others include primer template thermodynamics, DNA integrity, stock quantification and stochastic sampling. Nevertheless, considering that single-cell genomes from uncultured surface-ocean bacteria are often in the mid-30% range, and deep-ocean taxa are around 60%^47,48^, we recommend using the average recovery ratio of the three internal standards^20^. We have included equivalent figures to Figure 4 A and B in the automatically generated pipeline report, so that users can quickly assess the performance of their internal standards.

Within this AMT29 run, we noticed two samples which had outlier recovery ratios (just below the equator Figure 4 – DNA-tag-35 and 36). DNA-tag-35 had the highest recovery ratio, with all three standards having an unusually high recovery, while the samples still had ∼390,000 raw reads, which could potentially mean that the amount of internal standard added to the sample could have been incorrect, or incorrectly reported. DNA-tag-36 had very high absolute abundances for all 3 domains. *Blautia* was not detected in this sample, and *Deinococcus* and *Thermus* both had very low recovery ratios, which, when dividing the biological reads by this small recovery ratio, inflates the calculated absolute abundance.

This sample had ∼486,000 raw reads. Given that the sequencing appears as it should, as did the relative abundance data, it is likely that this was a wet lab mishap. These lessons are worth considering when implementing one’s own internal standard incorporation, and proper quality control checks into the recovery ratio and expected outcomes should be implemented.

Finally, we measured the performance of the internal standard correction scripts that are used by UniCon, by comparing the absolute picocyanobacteria data to flow cytometry data. We found the comparing *Prochlorococcus* ASV copies L^-1^ to FCM a Pearson’s r of 0.815 and a slope of 1.18 and when comparing *Synechococcus* a Pearson’s r value of 0.887 and a slope of 0.942, which is comparable to flow cytometry comparisons in *Jones-Kellet et al., 2024*^20^, flow cytometry corrected values in *Williams et al., 2025*^25^ and comparisons between flow cytometry and single copy genes from metagenomes in *Bei et al., 2025*^34^ (with all these reports concluding that the internal standard correction works well). We suggest this as a regular routine check if an independent absolute quantity is available, such as flow cytometry or microscopy data^49,50^.

## Conclusions

In this study we have created a reproducible, user-friendly pipeline to process amplicon data from the 515F-Y/926R primer pair. Our workflow now includes a configuration webpage that simplifies the run process for new and experienced users alike. We emphasize that if the users’ amplicons have been generated using the 515F-Y/926R primer pair and the preset configuration options are kept, then the end result will yield amplicons that are directly comparable (same ASVs) to the GRUMP dataset ^36^, a large-scale global survey of ocean plankton. This means that interested users can compare their data to a global amplicon dataset down to the ASV level. One could also download existing data of interest that uses this primer pair, run it through this pipeline, and have data that is also comparable to GRUMP, which is a major step forward in analysing microbiome data as a unified community of microbiologists. Although originally intended for these primers, our pipeline is designed to be easily configurable by the end user through editing the configuration file or underlying Snakemake rules. As a result, this pipeline can be easily modified for different primer regions or study types such as soil or animal-associated microbiomes. This is also the first amplicon pipeline that incorporates genomic internal standards. By providing an automated workflow and simplified configuration, we extend the availability of absolute abundance-based metabarcoding assays, which is also a major step forward for the microbiology community.

## Supporting information

Supplemental Material 2 AMT29 Report

## Acknowledgements

We first thank Mike Lee for the idea of using BBSplit to separate the 16S and 18S sequences. We also thank past Fuhrman lab members including Yi-Chen Yeh, David Needham, Colette Fletcher-Hoppe, Melody Aleman, and Shengwei Hou for their ideas in the process of developing the original pipeline. We would like to thank past Fuhrman lab manager Laura E. Furtado in her direction and assistance in extracting the AMT29 DNA, as well as for preparing and testing the genomic internal standards. We also extend our gratitude to the officers and crew of the RRS Discovery for their assistance sampling the AMT29 samples. Finally, we thank Chase C James for his ideas surrounding the configuration website.

## Data Accessibility and Benefit-Sharing

AMT29 - SRP565348. GRADIENTS 4 (mocks) – SRP491364 GRUMP data - https://zenodo.org/records/15446784.

## Author Contributions

NLRW and JM created the pipeline and migrated it to snakemake. QB and AEJK helped to implement the internal standard correction and calculation, and JF supported with concepts surrounding the pipeline creation, including fine tuning parameters, internal standard calculations and 18S bias calculation. NLRW wrote the original draft of the manuscript. All authors contributed to editing and writing the manuscript.

## Funding

N.L.R.W, Q.B, and J.F were supported by the Simons Foundation (CBIOMES-549943 to J.A.F.) and the National Science Foundation (NSF-OCE-1737409 to J.A.F.). The Atlantic Meridional Transect was funded by the UK Natural Environment Research Council 493 through its AtlantiS program (grant number NE/Y005589/1). Y.R. and A.E.J.K was supported by a grant from the Simons Foundation to Michael J. Follows (CBIOMES-549931). J.M. is supported by a Simons Foundation grant (CBIOMES-00009484).

## Notes

### Competing Interest Statement

The authors have declared no competing interest.

