## Supplemental Material 1 for "UniCon-IGS: A Reproducible Snakemake Workflow for Universal (3-domain) Amplicon Analysis with Internal Genomic Standards"

### Supplementary Material: UniCon-IGS: A Reproducible Snakemake Workflow for **Uni**versal (3-domain) Ampli**con** Analysis with **I**nternal **G**enomic **S**tandards Authors:


Authors: Nathan LR Williams[1*], Qicheng Bei[1], Alexandra E. Jones-Kellett[2,3,4], Yubin Raut[2], Jed Fuhrman[1], Jesse McNichol[5*]

Affiliations:

[1]Department of Biological Sciences–Marine and Environmental Biology, University of Southern California, Los Angeles, CA 90026, United States

[2]Department of Earth, Atmospheric, and Planetary Sciences, Massachusetts Institute of Technology, Cambridge, MA 02139, United States

[3]Biology Department, Woods Hole Oceanographic Institution, Woods Hole, MA 02543 United States

[4]Department of Oceanography, University of Hawai‘i at Mānoa, Honolulu, HI 96822, USA

[5]Biology Department, St. Francis Xavier University, Antigonish, NS B2G 2W5, Canada

*Corresponding Authors:

- nathanwi@usc.edu; 230A, 3616 Trousdale Pkwy, Los Angeles, CA, USA, 90089
- mcnichol@alum.mit.edu; St. Francis Xavier University, Antigonish, NS, Canada

### Supplementary Methods

#### *Test dataset (AMT29) collection, extraction and library preparation*

For the Atlantic Meridional Transect (AMT29) water was collected at the surface between 2–5 meters by niskin bottle and 1L of whole seawater was pumped through a 0.22µm Sterivex filter. Next, 500 µL RNA Later Solution (Invitrogen by Thermo Fisher Scientific) was added to the Sterivex filter for sample preservation prior to storage at -80°C.

For AMT29, RNAlater® was centrifuged out of the Sterivex filter, and then the filter was rinsed with TE buffer. Suspended DNA was then desalted and recovered from RNAlater® and TE buffer mix by centrifugal ultrafiltration (Centricon, three cycles). Desalted nucleic acid was added back to the crude extract for further purification. Sterivex filter casings were cracked open using sterile (ethanol and flamed) pliers into petri dishes. The filter was removed from plastic housing, cut into small strips using sterile blades and forceps, and added to bead beating tubes along with the liquid nucleic acid fraction and RLT lysis buffer from the AllPrep DNA/RNA mini kit (Qiagen, Valencia, CA, USA). Cells were lysed using bead beating with equal amounts (0.15g) of 0.1, 0.2-, and 0.5-mm zircon beads, followed by total nucleic acid purification with the AllPrep DNA/RNA mini kit (Qiagen). For quantitative analysis, three genomic standards (Thermus thermophilus ATCC BAA-163, Blautia producta ATCC27340, and Deinococcus radiodurans ATCC13939) were added to the lysis buffer after bead beating (crude DNA extraction), targeting approximately 1% of total DNA content as internal standards. DNA extraction and purification generally followed manufacturer directions, with the detailed DNA extraction and purification protocol available at https://www.protocols.io/workspaces/fuhrman-lab.

Relative abundance information was generated by PCR amplification of extracted DNA using the 515F-Y (5'-GTGYCAGCMGCCGCGGTAA), 926R (5'-CCGYCAATTYMTTTRAGTTT) universal rRNA gene primer pair [19] which amplifies 16S, chloroplast 16S, and 18S rRNA simultaneously. Mock communities were added to the sequencing run as described in [21]. Briefly, PCR master mix consisted of 12.5 µl of PCR water (VWR), 10µl of 5' used GoTaq master mix (Promega) (0.5 U Taq, 45mM KCl, 2.5mM Mg2+, 200µm each dNTP), 1.5µl of 1:1, 515F-Y:926R barcoded primer mix (0.3mM each primer), and 1µl of DNA per reaction at a concentration of 1ng/µl for a final volume of 25µl. PCR was performed under the following conditions: initial denaturing at 95°C for 120 seconds, followed by 30 cycles of 95°C for 45 seconds, 50°C for 45 seconds, and 68°C for 90 seconds, with a final elongation step at 68°C for 300 seconds. PCR products were stored at 4°C before being cleaned using the Agencourt AMPure XP PCR purification protocol. Finally, DNA concentration was quantified using the Pico-Green dsDNA Quant-iT Assay Kit. We used barcoded rRNA gene primers that had linkers so they made sequencing libraries directly. Pooled amplicons for each run were cleaned and concentrated with SPRIselect (Beckman Coulter) beads. The cleaned pool was quantified using the Qubit dsDNA HS Assay Kit. Finally, the 16S and 18S rRNA amplicon concentrations in the pool were determined with a Bioanalyzer Chip: High Sensitivity DNA Kit. AMT29 was sequenced on the Element Biosciences AVITI at UMGC (2 × 300 PE). This same library prep and sequencing was used to also sequence a selection of GRUMP samples (AMT19-60261, 60241, AMT20-60276, 60270, IND2017-UW10, UW7) that had different 18S-biased correction factors in a new pool, to obtain a new correction factor and determine if the new correction factor gave the same result as the old one.

##### *Comparison to other pipelines*

To compare the eASV pipeline with established amplicon-processing workflows, the same paired-end AMT29 libraries, were independently processed using nf-core/ampliseq v2.17.0 [37] and the Microbiome Helper 2 marker-gene workflow [38]. To make the processing parameters comparable, reads were truncated to 220bp in the forward and 180 bp in the reverse direction for both workflows. Nf-core/ampliseq was run using Nextflow v26.04.2 with the Conda execution profile. ASVs were inferred using the pipeline’s default DADA2 workflow [28], and taxonomy was assigned against SILVA release 138.2. The exported ASV abundance table and taxonomic assignments were retained for comparison. The Microbiome Helper 2 analysis used its QIIME 2 paired-end DADA2 workflow. Taxonomy was assigned using a primer-specific QIIME 2 naïve Bayes classifier with a confidence threshold of 0.7.

##### *Mock Communities*

We assessed mock communities from a sequencing run which had replicates of the mocks, which was published by *Jones-Kelett 2024*. Mock composition is detailed in the tables below:

**Table 1. Composition of the 16S rRNA mock communities.**

| Mock taxon | Proportion in staggered community (%) | Proportion in even community (%) |
| --- | --- | --- |
| **SAR11 Surface 1 (Alpha)** | 31.50 | 9.091 |
| **OCS155_a (Actino)** | 15.80 | 9.091 |
| **OCS155_b (Actino)** | 9.01 | 0 |
| **Thaumarchaea MGI_a** | 9.01 | 9.091 |
| ***Prochlorococcus*** | 6.76 | 9.091 |
| **SAR86_a (Gamma)** | 4.50 | 9.091 |
| **SAR116_a (Alpha)** | 2.25 | 9.091 |
| **AEGEAN-169 (Alpha)** | 2.25 | 0 |
| **Planctomycetes** | 1.80 | 9.091 |
| **SAR116_b (Alpha)** | 1.80 | 0 |

| | | |
|---|---|---|
| **Flavobacteria** | 1.80 | 9.091 |
| **SAR202_a (Chloroflexi)** | 1.80 | 9.091 |
| **Euryarchaea MGII** | 1.80 | 9.091 |
| **Marine Group A (also known as SAR406)** | 1.35 | 9.091 |
| **Flavobacteria_NS9** | 0.901 | 0 |
| **SAR86_b (Gamma)** | 0.901 | 0 |
| **Verrumicrobia** | 0.901 | 0 |
| **SAR92 (Gamma)** | 0.901 | 0 |
| **Flavobacteria_Formosa** | 0.901 | 0 |
| ***Pseudospirillum* (Gamma)** | 0.901 | 0 |
| **Thaumarchaea MGI_b** | 0.901 | 0 |
| **SAR86_c (Gamma)** | 0.676 | 0 |
| **Rhodobacteriaceae (Alpha)** | 0.676 | 0 |
| **Flavobacteria_NS5** | 0.450 | 0 |
| **SAR86_d (Gamma)** | 0.220 | 0 |
| **SAR116_c (Alpha)** | 0.113 | 0 |
| **SAR202_b (Chloroflexi)** | 0.113 | 0 |

**Table 2. Composition of the 18S rRNA mock communities.**

| Mock taxon | Proportion in staggered community (%) | Proportion in even community (%) |
| --- | --- | --- |
| **Prymnesiales** | 17.00 | 10 |
| **Dino-Group-II_a** | 16.00 | 10 |
| **Coscinodiscophyceae_a** | 12.00 | 10 |
| ***Lingulodinium*** | 10.00 | 0 |
| **Dino-Group-II_b** | 8.00 | 10 |
| **Cryomonodida** | 8.00 | 0 |
| ***Gyrodinium*** | 7.00 | 10 |
| ***Gymnodinium*** | 7.00 | 0 |
| **Dino-Group-I** | 5.00 | 10 |
| ***Larcopyle*** | 5.00 | 10 |
| **Suctoria** | 2.00 | 0 |
| **Coscinodiscophyceae_b** | 1.35 | 0 |
| **Oligotrichia** | 1.00 | 10 |
| **Dinophyceae_X** | 0.50 | 0 |
| **Crustacea** | 0.10 | 10 |
| ***Neoceratium*** | 0.05 | 10 |

##### *Cell counts using flow cytometry*

For AMT29, 250 ml seawater samples were collected from Niskin bottles, stored at 4°C, and then analysed within 2 hours of collection. Samples were measured using a Becton Dickinson FACSort flow cytometer to enumerate *Prochlorococcus* and *Synechococcus* cells/volume seawater.
