## Supplemental Material 2 AMT29 Report for "UniCon-IGS: A Reproducible Snakemake Workflow for Universal (3-domain) Amplicon Analysis with Internal Genomic Standards"

DB-Test-Existing-AMT29 pipeline report

UniCon-IGS

515Y/926R amplicon workflow

### DB-Test-Existing-AMT29

Pipeline summary generated 2026-11-12 14:16 PST

OverviewParametersDADA2CompositionTaxaUnmerged 16SInternal standards


Run at a glance

#### Analysis overview

**54**configured samples

**16,121,249**reads assigned by 16S/18S split

**11,898,321**non-chimeric reads after DADA2

**13,741**observed ASVs

**74.0%**median DADA2 retention

This is a rapid quality-control summary, not a substitute for inspecting unusual samples, QIIME 2 quality visualizations, or the full result tables.

Reproducibility

#### Parameters used

##### Reference databases and preparation

| Database | Setting | Value |
| --- | --- | --- |
| SILVA | Declared release | 144 |
| SILVA | Preparation method | Use existing databases |
| SILVA | Classifier path | `/project2/fuhrman_1138/databases/eASV-Snakemake/databases/classification/SILVA/SILVA_144_SSURef_NR99_uniform_classifier_V4V5-515f-926r.qza` |
| SILVA | Storage directory | `/project2/fuhrman_1138/databases/eASV-Snakemake/databases/classification/SILVA` |
| SILVA | Reference region | `as supplied; verify compatibility with your primers` |
| PR2 | Declared release | 5.1.1 |
| PR2 | Preparation method | Use existing databases |
| PR2 | Classifier path | `/project2/fuhrman_1138/databases/eASV-Snakemake/databases/classification/PR2/pr2_version_5.1.1_SSU_dada2.clean.culled.derep-sliced_GTGYCAGCMGCCGCGGTAA_CCGYCAATTYMTTTRAGTTT_dereplicated_final_classifier_qiime2-2026.7.qza` |
| PR2 | Storage directory | `/project2/fuhrman_1138/databases/eASV-Snakemake/databases/classification/PR2` |
| PR2 | Reference region | `as supplied; verify compatibility with your primers` |

Releases are declared in the configuration. Artifact validation does not verify the reference release or training region of a user-supplied classifier. Existing and downloaded classifiers must match the intended reference and QIIME 2 environment; training-region settings affect only local RESCRIPt training.

##### 16S and 18S correction factors

These are the exact multiplicative factors used to reconcile the starting 16S/18S amplicon molar mixture with the proportions assigned by BBsplit. Each factor is the starting molar fraction divided by the observed read fraction; DADA2 retention correction is applied separately downstream.

| Path | Amplicon amount (pM) | Starting molar fraction | BBsplit-assigned reads | Observed read fraction | Correction factor used |
| --- | --- | --- | --- | --- | --- |
| 16S | 3165.4 | 87.7% | 15,728,376 | 97.6% | **0.89872** |
| 18S | 444.7 | 12.3% | 392,873 | 2.4% | **5.05469** |

##### SILVA 144 species matching

Species labels are added only when a genus-classified SILVA 16S ASV has an unambiguous exact sequence match in SILVA 144 and the matched genus agrees with the QIIME 2 genus assignment. A blank Species value can mean that no exact match was found, the exact match was ambiguous, or the genus checks disagreed; it does not mean that the ASV has no close relatives.

**10,027**16S ASVs checked

**8,391**SILVA ASVs eligible

**89**unambiguous exact matches

**80**species labels added

**9**exact matches withheld by genus check

**8,302**unmatched or ambiguous

##### PR2 plastid cross-check

Every unique 16S ASV was independently classified with PR2. PR2 replaces SILVA only when the PR2 lineage contains the explicit `:plas` marker and meets the configured confidence threshold. This can rescue chloroplast ASVs that the selected SILVA classifier placed among bacteria while preserving SILVA for all non-plastid calls. The complete per-ASV decision table is included in Results-Export.

**10,027**16S ASVs screened with PR2

**793**confident PR2 plastid ASVs

**714**confirmed SILVA chloroplast ASVs

**79**plastid ASVs rescued by PR2

**9,357**abundance assigned to rescued ASVs

**52**samples containing rescued ASVs

| Decision | ASVs |
| --- | --- |
| PR2 plastid calls at any confidence | 1,625 |
| PR2 plastid calls accepted at confidence ≥ 0.7 | 793 |
| PR2-rescued plastids not called chloroplast by SILVA | 79 |
| SILVA chloroplast calls not confirmed by PR2 | 436 |
| Low-confidence PR2 plastid candidates not accepted | 397 |

##### Effective DADA2 settings used

This table records the values actually applied by the pipeline. For an older config without a `dada2` block, the workflow defaults are shown.

| Path | Parameter | Value | What it controls |
| --- | --- | --- | --- |
| 16S paired | `trunc_len_f` | `220` | Fixed forward-read truncation length; 0 disables fixed-length truncation |
| 16S paired | `trunc_len_r` | `180` | Fixed reverse-read truncation length; 0 disables fixed-length truncation |
| 16S paired | `max_ee_f` | `2` | Maximum expected errors in a forward read |
| 16S paired | `max_ee_r` | `2` | Maximum expected errors in a reverse read |
| 16S paired | `trunc_q` | `2` | Quality score that triggers read truncation |
| 16S paired | `min_overlap` | `12` | Minimum overlap required to merge a read pair |
| 16S paired | `max_merge_mismatch` | `0` | Maximum mismatches allowed while merging paired reads |
| 16S supplemental | `trim_overhang` | `False` | Trim non-overlapping tails before testing a pair for merging |
| 16S paired | `pooling_method` | `independent` | Sample pooling used during ASV inference |
| 16S paired | `chimera_method` | `consensus` | Chimera-detection strategy |
| 16S paired | `min_fold_parent_over_abundance` | `1` | Minimum parent abundance used for chimera detection |
| 16S paired | `n_reads_learn` | `1000000` | Reads used to train the error model |
| 18S concatenated | `R1_length_before_concatenation` | `220` | Forward bases retained before concatenation |
| 18S concatenated | `R2_length_before_concatenation` | `180` | Reverse bases retained before concatenation |
| 18S concatenated | `max_ee` | `2` | Maximum expected errors in a concatenated read |
| 18S concatenated | `trunc_q` | `0` | Quality score that triggers read truncation |
| 18S concatenated | `pooling_method` | `independent` | Sample pooling used during ASV inference |
| 18S concatenated | `chimera_method` | `consensus` | Chimera-detection strategy |
| 18S concatenated | `min_fold_parent_over_abundance` | `1` | Minimum parent abundance used for chimera detection |
| 18S concatenated | `n_reads_learn` | `1000000` | Reads used to train the error model |

##### Complete configuration

|  |  |
| --- | --- |
| PR2version | `5.1.1` |
| R1file\_ending | `.R1.fastq.gz` |
| R2file\_ending | `.R2.fastq.gz` |
| SILVAversion | `144` |
| conda\_envs\_dir | `/project2/fuhrman_1138/Project_Nathan_Williams/eASV-conda-envs` |
| dada2.eukaryotes.chimera\_method | `consensus` |
| dada2.eukaryotes.max\_ee | `2` |
| dada2.eukaryotes.min\_fold\_parent\_over\_abundance | `1` |
| dada2.eukaryotes.n\_reads\_learn | `1000000` |
| dada2.eukaryotes.pooling\_method | `independent` |
| dada2.eukaryotes.trunc\_q | `0` |
| dada2.prokaryotes.chimera\_method | `consensus` |
| dada2.prokaryotes.max\_ee\_f | `2` |
| dada2.prokaryotes.max\_ee\_r | `2` |
| dada2.prokaryotes.min\_fold\_parent\_over\_abundance | `1` |
| dada2.prokaryotes.min\_overlap | `12` |
| dada2.prokaryotes.n\_reads\_learn | `1000000` |
| dada2.prokaryotes.pooling\_method | `independent` |
| dada2.prokaryotes.trunc\_len\_f | `220` |
| dada2.prokaryotes.trunc\_len\_r | `180` |
| dada2.prokaryotes.trunc\_q | `2` |
| database\_dir | `/project2/fuhrman_1138/databases/eASV-Snakemake/databases/` |
| database\_resources.PR2.build\_root | `.snakemake/database-build/PR2/7a83ee5dedfbcc79` |
| database\_resources.PR2.checksum |  |
| database\_resources.PR2.classifier | `/project2/fuhrman_1138/databases/eASV-Snakemake/databases/classification/PR2/pr2_version_5.1.1_SSU_dada2.clean.culled.derep-sliced_GTGYCAGCMGCCGCGGTAA_CCGYCAATTYMTTTRAGTTT_dereplicated_final_classifier_qiime2-2026.7.qza` |
| database\_resources.PR2.directory | `/project2/fuhrman_1138/databases/eASV-Snakemake/databases/classification/PR2` |
| database\_resources.PR2.lock | `.snakemake/database-ready/pr2-7a83ee5dedfbcc79.ready.lock` |
| database\_resources.PR2.mode | `existing` |
| database\_resources.PR2.ready | `.snakemake/database-ready/pr2-7a83ee5dedfbcc79.ready` |
| database\_resources.PR2.reference\_mode | `as supplied; verify compatibility with your primers` |
| database\_resources.PR2.staged | `.snakemake/database-build/PR2/7a83ee5dedfbcc79/classifier.qza` |
| database\_resources.PR2.url |  |
| database\_resources.PR2.version | `5.1.1` |
| database\_resources.SILVA.build\_root | `.snakemake/database-build/SILVA/84c47d49cfbb0f8b` |
| database\_resources.SILVA.checksum |  |
| database\_resources.SILVA.classifier | `/project2/fuhrman_1138/databases/eASV-Snakemake/databases/classification/SILVA/SILVA_144_SSURef_NR99_uniform_classifier_V4V5-515f-926r.qza` |
| database\_resources.SILVA.directory | `/project2/fuhrman_1138/databases/eASV-Snakemake/databases/classification/SILVA` |
| database\_resources.SILVA.lock | `.snakemake/database-ready/silva-84c47d49cfbb0f8b.ready.lock` |
| database\_resources.SILVA.mode | `existing` |
| database\_resources.SILVA.ready | `.snakemake/database-ready/silva-84c47d49cfbb0f8b.ready` |
| database\_resources.SILVA.reference\_mode | `as supplied; verify compatibility with your primers` |
| database\_resources.SILVA.staged | `.snakemake/database-build/SILVA/84c47d49cfbb0f8b/classifier.qza` |
| database\_resources.SILVA.url |  |
| database\_resources.SILVA.version | `144` |
| fwdPrimer | `GTGYCAGCMGCCGCGGTAA` |
| intstds | `BP, DR, TT` |
| pr2\_classifier | `/project2/fuhrman_1138/databases/eASV-Snakemake/databases/classification/PR2/pr2_version_5.1.1_SSU_dada2.clean.culled.derep-sliced_GTGYCAGCMGCCGCGGTAA_CCGYCAATTYMTTTRAGTTT_dereplicated_final_classifier_qiime2-2026.7.qza` |
| pr2\_reference\_mode | `amplicon` |
| projectName | `DB-Test-Existing-AMT29` |
| qiime2\_environment.identity | `dfb8e9a62d66` |
| qiime2\_environment.kind | `yaml` |
| qiime2\_environment.requested | `../envs/rachis-qiime2-linux-64-2026.7.yml` |
| qiime2\_environment.specification | `../envs/rachis-qiime2-linux-64-2026.7.yml` |
| qiime2version | `../envs/rachis-qiime2-linux-64-2026.7.yml` |
| rawdatadir | `/project2/fuhrman_1138/GRUMP/01-raw-fastq-dna/AMT29-DNA-cDNA` |
| revPrimer | `CCGYCAATTYMTTTRAGTTT` |
| samplesheet | `config/samples.tsv` |
| silva\_classifier | `/project2/fuhrman_1138/databases/eASV-Snakemake/databases/classification/SILVA/SILVA_144_SSURef_NR99_uniform_classifier_V4V5-515f-926r.qza` |
| silva\_reference\_mode | `amplicon` |
| studyName | `DB-Test-Existing-AMT29` |
| trunclens.truncR1 | `220` |
| trunclens.truncR2 | `180` |
| use\_internal\_standards | `True` |
| use\_preexisting\_bbsplit\_database | `True` |
| use\_preexisting\_pr2\_database | `True` |
| use\_preexisting\_silva\_database | `True` |

Read processing and DADA2

#### Reads before filtering and quality control

These are raw paired-end records reported by Cutadapt before primer removal or other pipeline filtering. One read pair is counted once so it remains comparable with the amplicon counts retained after DADA2.

0223,413446,826670,238893,651

AMT29-02: 234,763AMT29-02AMT29-03: 189,982AMT29-03AMT29-04: 148,303AMT29-04AMT29-05: 218,181AMT29-05AMT29-06: 154,475AMT29-06AMT29-07: 106,861AMT29-07AMT29-08: 73,513AMT29-08AMT29-09: 32,743AMT29-09AMT29-10: 36,244AMT29-10AMT29-11: 344,893AMT29-11AMT29-12: 387,787AMT29-12AMT29-13: 328,147AMT29-13AMT29-14: 268,493AMT29-14AMT29-15: 252,842AMT29-15AMT29-16: 189,061AMT29-16AMT29-17: 546,428AMT29-17AMT29-18: 215,421AMT29-18AMT29-19: 320,475AMT29-19AMT29-20: 352,051AMT29-20AMT29-21: 216,650AMT29-21AMT29-22: 248,145AMT29-22AMT29-23: 278,611AMT29-23AMT29-24: 181,215AMT29-24AMT29-25: 392,159AMT29-25AMT29-26: 193,862AMT29-26AMT29-27: 263,686AMT29-27AMT29-28: 317,113AMT29-28AMT29-29: 230,570AMT29-29AMT29-30: 290,839AMT29-30AMT29-31: 372,479AMT29-31AMT29-32: 269,484AMT29-32AMT29-33: 317,630AMT29-33AMT29-34: 506,039AMT29-34AMT29-35: 536,334AMT29-35AMT29-36: 663,732AMT29-36AMT29-37: 893,651AMT29-37AMT29-38: 529,726AMT29-38AMT29-39: 261,260AMT29-39AMT29-40: 598,126AMT29-40AMT29-41: 526,228AMT29-41AMT29-42: 306,395AMT29-42AMT29-43: 341,230AMT29-43AMT29-44: 407,911AMT29-44AMT29-45: 244,636AMT29-45AMT29-46: 77,669AMT29-46AMT29-47: 313,109AMT29-47AMT29-48: 177,267AMT29-48AMT29-49: 479,413AMT29-49AMT29-50: 361,884AMT29-50AMT29-51: 320,955AMT29-51AMT29-52: 278,052AMT29-52AMT29-53: 312,883AMT29-53AMT29-54: 62,534AMT29-54AMT29-55: 53,148AMT29-55

#### Primer trimming and BBsplit assignment

Primer-trimming loss counts read pairs discarded by Cutadapt before BBsplit, primarily because the required primers were not detected. BBsplit loss counts the trimmed read pairs that were not assigned to either the 16S or 18S reference bin. Each percentage is calculated from the immediately preceding stage.

##### Whole-run BBsplit summary

Counts are summed across samples. Percentages use the pooled stage counts, not the average of sample percentages.

| Sample | Raw pairs | Primer-trimming loss | Pairs entering BBsplit | BBsplit unassigned | Assigned 16S | Assigned 18S | Total assigned |
| --- | --- | --- | --- | --- | --- | --- | --- |
| All samples | 16,225,288 | 96,602 (0.6%) | 16,128,686 | 7,437 (0.0%) | 15,728,376 | 392,873 | 16,121,249 |


Show BBsplit results by sample

| Sample | Raw pairs | Primer-trimming loss | Pairs entering BBsplit | BBsplit unassigned | Assigned 16S | Assigned 18S | Total assigned |
| --- | --- | --- | --- | --- | --- | --- | --- |
| AMT29-02 | 234,763 | 884 (0.4%) | 233,879 | 238 (0.1%) | 227,156 | 6,485 | 233,641 |
| AMT29-03 | 189,982 | 1,017 (0.5%) | 188,965 | 109 (0.1%) | 182,110 | 6,746 | 188,856 |
| AMT29-04 | 148,303 | 850 (0.6%) | 147,453 | 93 (0.1%) | 142,554 | 4,806 | 147,360 |
| AMT29-05 | 218,181 | 1,600 (0.7%) | 216,581 | 253 (0.1%) | 207,690 | 8,638 | 216,328 |
| AMT29-06 | 154,475 | 826 (0.5%) | 153,649 | 90 (0.1%) | 149,509 | 4,050 | 153,559 |
| AMT29-07 | 106,861 | 501 (0.5%) | 106,360 | 34 (0.0%) | 103,713 | 2,613 | 106,326 |
| AMT29-08 | 73,513 | 368 (0.5%) | 73,145 | 48 (0.1%) | 71,129 | 1,968 | 73,097 |
| AMT29-09 | 32,743 | 143 (0.4%) | 32,600 | 9 (0.0%) | 31,986 | 605 | 32,591 |
| AMT29-10 | 36,244 | 146 (0.4%) | 36,098 | 40 (0.1%) | 35,398 | 660 | 36,058 |
| AMT29-11 | 344,893 | 1,885 (0.5%) | 343,008 | 515 (0.2%) | 332,011 | 10,482 | 342,493 |
| AMT29-12 | 387,787 | 2,360 (0.6%) | 385,427 | 349 (0.1%) | 374,443 | 10,635 | 385,078 |
| AMT29-13 | 328,147 | 2,473 (0.8%) | 325,674 | 334 (0.1%) | 316,559 | 8,781 | 325,340 |
| AMT29-14 | 268,493 | 1,323 (0.5%) | 267,170 | 106 (0.0%) | 260,774 | 6,290 | 267,064 |
| AMT29-15 | 252,842 | 1,065 (0.4%) | 251,777 | 75 (0.0%) | 247,044 | 4,658 | 251,702 |
| AMT29-16 | 189,061 | 1,027 (0.5%) | 188,034 | 40 (0.0%) | 183,502 | 4,492 | 187,994 |
| AMT29-17 | 546,428 | 2,186 (0.4%) | 544,242 | 349 (0.1%) | 535,499 | 8,394 | 543,893 |
| AMT29-18 | 215,421 | 748 (0.3%) | 214,673 | 116 (0.1%) | 208,583 | 5,974 | 214,557 |
| AMT29-19 | 320,475 | 1,746 (0.5%) | 318,729 | 48 (0.0%) | 315,255 | 3,426 | 318,681 |
| AMT29-20 | 352,051 | 2,010 (0.6%) | 350,041 | 169 (0.0%) | 341,877 | 7,995 | 349,872 |
| AMT29-21 | 216,650 | 1,560 (0.7%) | 215,090 | 62 (0.0%) | 211,575 | 3,453 | 215,028 |
| AMT29-22 | 248,145 | 1,184 (0.5%) | 246,961 | 64 (0.0%) | 243,367 | 3,530 | 246,897 |
| AMT29-23 | 278,611 | 1,199 (0.4%) | 277,412 | 76 (0.0%) | 272,727 | 4,609 | 277,336 |
| AMT29-24 | 181,215 | 942 (0.5%) | 180,273 | 41 (0.0%) | 165,070 | 15,162 | 180,232 |
| AMT29-25 | 392,159 | 1,511 (0.4%) | 390,648 | 95 (0.0%) | 384,269 | 6,284 | 390,553 |
| AMT29-26 | 193,862 | 711 (0.4%) | 193,151 | 53 (0.0%) | 190,315 | 2,783 | 193,098 |
| AMT29-27 | 263,686 | 1,412 (0.5%) | 262,274 | 127 (0.0%) | 258,628 | 3,519 | 262,147 |
| AMT29-28 | 317,113 | 1,849 (0.6%) | 315,264 | 74 (0.0%) | 310,014 | 5,176 | 315,190 |
| AMT29-29 | 230,570 | 1,769 (0.8%) | 228,801 | 43 (0.0%) | 225,502 | 3,256 | 228,758 |
| AMT29-30 | 290,839 | 1,404 (0.5%) | 289,435 | 41 (0.0%) | 286,658 | 2,736 | 289,394 |
| AMT29-31 | 372,479 | 1,533 (0.4%) | 370,946 | 108 (0.0%) | 368,112 | 2,726 | 370,838 |
| AMT29-32 | 269,484 | 1,398 (0.5%) | 268,086 | 42 (0.0%) | 262,062 | 5,982 | 268,044 |
| AMT29-33 | 317,630 | 1,232 (0.4%) | 316,398 | 67 (0.0%) | 313,001 | 3,330 | 316,331 |
| AMT29-34 | 506,039 | 3,318 (0.7%) | 502,721 | 153 (0.0%) | 493,523 | 9,045 | 502,568 |
| AMT29-35 | 536,334 | 4,356 (0.8%) | 531,978 | 119 (0.0%) | 525,498 | 6,361 | 531,859 |
| AMT29-36 | 663,732 | 4,001 (0.6%) | 659,731 | 189 (0.0%) | 620,743 | 38,799 | 659,542 |
| AMT29-37 | 893,651 | 5,921 (0.7%) | 887,730 | 148 (0.0%) | 876,468 | 11,114 | 887,582 |
| AMT29-38 | 529,726 | 3,370 (0.6%) | 526,356 | 167 (0.0%) | 514,408 | 11,781 | 526,189 |
| AMT29-39 | 261,260 | 1,713 (0.7%) | 259,547 | 125 (0.0%) | 252,397 | 7,025 | 259,422 |
| AMT29-40 | 598,126 | 3,681 (0.6%) | 594,445 | 115 (0.0%) | 583,342 | 10,988 | 594,330 |
| AMT29-41 | 526,228 | 3,239 (0.6%) | 522,989 | 216 (0.0%) | 506,193 | 16,580 | 522,773 |
| AMT29-42 | 306,395 | 1,157 (0.4%) | 305,238 | 128 (0.0%) | 300,738 | 4,372 | 305,110 |
| AMT29-43 | 341,230 | 1,894 (0.6%) | 339,336 | 159 (0.0%) | 333,941 | 5,236 | 339,177 |
| AMT29-44 | 407,911 | 2,486 (0.6%) | 405,425 | 419 (0.1%) | 387,767 | 17,239 | 405,006 |
| AMT29-45 | 244,636 | 1,843 (0.8%) | 242,793 | 109 (0.0%) | 236,802 | 5,882 | 242,684 |
| AMT29-46 | 77,669 | 492 (0.6%) | 77,177 | 27 (0.0%) | 75,537 | 1,613 | 77,150 |
| AMT29-47 | 313,109 | 1,514 (0.5%) | 311,595 | 154 (0.0%) | 303,055 | 8,386 | 311,441 |
| AMT29-48 | 177,267 | 1,077 (0.6%) | 176,190 | 141 (0.1%) | 167,864 | 8,185 | 176,049 |
| AMT29-49 | 479,413 | 2,079 (0.4%) | 477,334 | 251 (0.1%) | 459,568 | 17,515 | 477,083 |
| AMT29-50 | 361,884 | 2,913 (0.8%) | 358,971 | 367 (0.1%) | 348,125 | 10,479 | 358,604 |
| AMT29-51 | 320,955 | 3,139 (1.0%) | 317,816 | 93 (0.0%) | 311,496 | 6,227 | 317,723 |
| AMT29-52 | 278,052 | 2,771 (1.0%) | 275,281 | 140 (0.1%) | 268,555 | 6,586 | 275,141 |
| AMT29-53 | 312,883 | 3,643 (1.2%) | 309,240 | 171 (0.1%) | 298,942 | 10,127 | 309,069 |
| AMT29-54 | 62,534 | 646 (1.0%) | 61,888 | 51 (0.1%) | 59,315 | 2,522 | 61,837 |
| AMT29-55 | 53,148 | 487 (0.9%) | 52,661 | 87 (0.2%) | 46,007 | 6,567 | 52,574 |

#### QIIME 2 sequence-quality profiles

These profiles are reconstructed directly from the seven-number summaries stored in the QIIME 2 `demux summarize` visualizations. The dark line is the median quality score at each base, the darker band spans the 25th–75th percentiles, and the lighter band spans the 9th–91st percentiles. The paired 18S plots show reads before length trimming and concatenation; the final 18S plot shows the concatenated reads supplied to DADA2.

16S forward reads (R1)

010203040155109164218272Base positionQuality score

16S reverse reads (R2)

010203040157113168224280Base positionQuality score

18S forward reads before concatenation

010203040155109164218272Base positionQuality score

18S reverse reads before concatenation

010203040157113168224280Base positionQuality score

Concatenated 18S reads entering DADA2

010203040181161240320400Base positionQuality score

#### Where reads were lost in DADA2

Each loss is shown as a read count and the percentage lost from the immediately preceding stage. Filtering covers DADA2 quality filtering and truncation; denoising applies the learned error model; pair merging applies only to paired 16S reads; and the final loss is chimera removal. The 18S reads were concatenated before entering single-end DADA2, so pair merging is not applicable to that path.

##### Whole-run DADA2 summary

Counts are summed within each path. Percentages are calculated from these pooled counts.

| Path | DADA2 input | Filtering loss | Denoising loss | Pair-merging loss | Chimera-removal loss | Final reads | Total retention |
| --- | --- | --- | --- | --- | --- | --- | --- |
| 16S paired | 15,728,376 | 2,977,805 (18.9%) | 62,922 (0.5%) | 213,790 (1.7%) | 873,202 (7.0%) | 11,600,657 | 73.8% · good |
| 18S concatenated | 392,873 | 66,756 (17.0%) | 27,737 (8.5%) | Not applicable | 716 (0.2%) | 297,664 | 75.8% · good |


Show DADA2 losses by sample

Use this table to identify whether an individual sample loses most reads during filtering, denoising, paired-read merging, or chimera removal. Values below 40% total retention are highlighted for review; these thresholds are guides rather than automatic pass/fail criteria.

| Sample | Path | DADA2 input | Filtering loss | Denoising loss | Pair-merging loss | Chimera-removal loss | Final reads | Total retention |
| --- | --- | --- | --- | --- | --- | --- | --- | --- |
| AMT29-02 | 16S paired | 227,156 | 45,820 (20.2%) | 757 (0.4%) | 2,295 (1.3%) | 7,742 (4.3%) | 170,542 | 75.1% · good |
| AMT29-02 | 18S concatenated | 6,485 | 1,123 (17.3%) | 303 (5.7%) | Not applicable | 0 (0.0%) | 5,059 | 78.0% · good |
| AMT29-03 | 16S paired | 182,110 | 36,502 (20.0%) | 974 (0.7%) | 2,385 (1.6%) | 6,442 (4.5%) | 135,807 | 74.6% · good |
| AMT29-03 | 18S concatenated | 6,746 | 1,202 (17.8%) | 498 (9.0%) | Not applicable | 0 (0.0%) | 5,046 | 74.8% · good |
| AMT29-04 | 16S paired | 142,554 | 29,469 (20.7%) | 830 (0.7%) | 1,515 (1.3%) | 4,207 (3.8%) | 106,533 | 74.7% · good |
| AMT29-04 | 18S concatenated | 4,806 | 945 (19.7%) | 412 (10.7%) | Not applicable | 0 (0.0%) | 3,449 | 71.8% · good |
| AMT29-05 | 16S paired | 207,690 | 41,164 (19.8%) | 1,050 (0.6%) | 2,449 (1.5%) | 6,725 (4.1%) | 156,302 | 75.3% · good |
| AMT29-05 | 18S concatenated | 8,638 | 1,550 (17.9%) | 501 (7.1%) | Not applicable | 0 (0.0%) | 6,587 | 76.3% · good |
| AMT29-06 | 16S paired | 149,509 | 29,569 (19.8%) | 770 (0.6%) | 1,605 (1.3%) | 4,496 (3.8%) | 113,069 | 75.6% · good |
| AMT29-06 | 18S concatenated | 4,050 | 696 (17.2%) | 402 (12.0%) | Not applicable | 0 (0.0%) | 2,952 | 72.9% · good |
| AMT29-07 | 16S paired | 103,713 | 20,102 (19.4%) | 663 (0.8%) | 1,240 (1.5%) | 3,754 (4.6%) | 77,954 | 75.2% · good |
| AMT29-07 | 18S concatenated | 2,613 | 470 (18.0%) | 408 (19.0%) | Not applicable | 0 (0.0%) | 1,735 | 66.4% · review |
| AMT29-08 | 16S paired | 71,129 | 14,247 (20.0%) | 555 (1.0%) | 1,266 (2.2%) | 2,149 (3.9%) | 52,912 | 74.4% · good |
| AMT29-08 | 18S concatenated | 1,968 | 337 (17.1%) | 360 (22.1%) | Not applicable | 0 (0.0%) | 1,271 | 64.6% · review |
| AMT29-09 | 16S paired | 31,986 | 6,729 (21.0%) | 323 (1.3%) | 524 (2.1%) | 734 (3.0%) | 23,676 | 74.0% · good |
| AMT29-09 | 18S concatenated | 605 | 110 (18.2%) | 221 (44.6%) | Not applicable | 0 (0.0%) | 274 | 45.3% · review |
| AMT29-10 | 16S paired | 35,398 | 6,725 (19.0%) | 506 (1.8%) | 914 (3.2%) | 1,442 (5.3%) | 25,811 | 72.9% · good |
| AMT29-10 | 18S concatenated | 660 | 115 (17.4%) | 341 (62.6%) | Not applicable | 0 (0.0%) | 204 | 30.9% · low |
| AMT29-11 | 16S paired | 332,011 | 62,239 (18.7%) | 1,235 (0.5%) | 3,099 (1.2%) | 18,493 (7.0%) | 246,945 | 74.4% · good |
| AMT29-11 | 18S concatenated | 10,482 | 1,842 (17.6%) | 819 (9.5%) | Not applicable | 42 (0.5%) | 7,779 | 74.2% · good |
| AMT29-12 | 16S paired | 374,443 | 72,043 (19.2%) | 1,216 (0.4%) | 3,817 (1.3%) | 15,114 (5.1%) | 282,253 | 75.4% · good |
| AMT29-12 | 18S concatenated | 10,635 | 1,889 (17.8%) | 631 (7.2%) | Not applicable | 0 (0.0%) | 8,115 | 76.3% · good |
| AMT29-13 | 16S paired | 316,559 | 61,106 (19.3%) | 973 (0.4%) | 2,905 (1.1%) | 16,346 (6.5%) | 235,229 | 74.3% · good |
| AMT29-13 | 18S concatenated | 8,781 | 1,441 (16.4%) | 582 (7.9%) | Not applicable | 0 (0.0%) | 6,758 | 77.0% · good |
| AMT29-14 | 16S paired | 260,774 | 48,590 (18.6%) | 929 (0.4%) | 2,668 (1.3%) | 12,758 (6.1%) | 195,829 | 75.1% · good |
| AMT29-14 | 18S concatenated | 6,290 | 1,080 (17.2%) | 624 (12.0%) | Not applicable | 0 (0.0%) | 4,586 | 72.9% · good |
| AMT29-15 | 16S paired | 247,044 | 45,812 (18.5%) | 1,338 (0.7%) | 5,310 (2.7%) | 12,376 (6.4%) | 182,208 | 73.8% · good |
| AMT29-15 | 18S concatenated | 4,658 | 795 (17.1%) | 643 (16.6%) | Not applicable | 0 (0.0%) | 3,220 | 69.1% · review |
| AMT29-16 | 16S paired | 183,502 | 32,822 (17.9%) | 1,006 (0.7%) | 2,044 (1.4%) | 10,089 (6.8%) | 137,541 | 75.0% · good |
| AMT29-16 | 18S concatenated | 4,492 | 686 (15.3%) | 529 (13.9%) | Not applicable | 0 (0.0%) | 3,277 | 73.0% · good |
| AMT29-17 | 16S paired | 535,499 | 103,716 (19.4%) | 1,848 (0.4%) | 8,325 (1.9%) | 31,066 (7.4%) | 390,544 | 72.9% · good |
| AMT29-17 | 18S concatenated | 8,394 | 1,474 (17.6%) | 822 (11.9%) | Not applicable | 40 (0.7%) | 6,058 | 72.2% · good |
| AMT29-18 | 16S paired | 208,583 | 40,771 (19.5%) | 861 (0.5%) | 2,337 (1.4%) | 9,629 (5.8%) | 154,985 | 74.3% · good |
| AMT29-18 | 18S concatenated | 5,974 | 1,011 (16.9%) | 538 (10.8%) | Not applicable | 58 (1.3%) | 4,367 | 73.1% · good |
| AMT29-19 | 16S paired | 315,255 | 61,938 (19.6%) | 1,105 (0.4%) | 3,599 (1.4%) | 17,231 (6.9%) | 231,382 | 73.4% · good |
| AMT29-19 | 18S concatenated | 3,426 | 624 (18.2%) | 515 (18.4%) | Not applicable | 0 (0.0%) | 2,287 | 66.8% · review |
| AMT29-20 | 16S paired | 341,877 | 66,406 (19.4%) | 1,037 (0.4%) | 3,924 (1.4%) | 19,752 (7.3%) | 250,758 | 73.3% · good |
| AMT29-20 | 18S concatenated | 7,995 | 1,462 (18.3%) | 715 (10.9%) | Not applicable | 0 (0.0%) | 5,818 | 72.8% · good |
| AMT29-21 | 16S paired | 211,575 | 40,401 (19.1%) | 797 (0.5%) | 2,468 (1.4%) | 10,629 (6.3%) | 157,280 | 74.3% · good |
| AMT29-21 | 18S concatenated | 3,453 | 665 (19.3%) | 482 (17.3%) | Not applicable | 0 (0.0%) | 2,306 | 66.8% · review |
| AMT29-22 | 16S paired | 243,367 | 45,503 (18.7%) | 1,115 (0.6%) | 2,631 (1.3%) | 8,269 (4.3%) | 185,849 | 76.4% · good |
| AMT29-22 | 18S concatenated | 3,530 | 574 (16.3%) | 438 (14.8%) | Not applicable | 0 (0.0%) | 2,518 | 71.3% · good |
| AMT29-23 | 16S paired | 272,727 | 50,794 (18.6%) | 925 (0.4%) | 2,880 (1.3%) | 14,109 (6.5%) | 204,019 | 74.8% · good |
| AMT29-23 | 18S concatenated | 4,609 | 771 (16.7%) | 479 (12.5%) | Not applicable | 0 (0.0%) | 3,359 | 72.9% · good |
| AMT29-24 | 16S paired | 165,070 | 30,324 (18.4%) | 965 (0.7%) | 2,179 (1.6%) | 4,933 (3.7%) | 126,669 | 76.7% · good |
| AMT29-24 | 18S concatenated | 15,162 | 1,905 (12.6%) | 428 (3.2%) | Not applicable | 0 (0.0%) | 12,829 | 84.6% · good |
| AMT29-25 | 16S paired | 384,269 | 77,087 (20.1%) | 2,030 (0.7%) | 9,359 (3.1%) | 16,796 (5.7%) | 278,997 | 72.6% · good |
| AMT29-25 | 18S concatenated | 6,284 | 1,110 (17.7%) | 578 (11.2%) | Not applicable | 0 (0.0%) | 4,596 | 73.1% · good |
| AMT29-26 | 16S paired | 190,315 | 36,857 (19.4%) | 886 (0.6%) | 2,227 (1.5%) | 9,477 (6.3%) | 140,868 | 74.0% · good |
| AMT29-26 | 18S concatenated | 2,783 | 496 (17.8%) | 405 (17.7%) | Not applicable | 0 (0.0%) | 1,882 | 67.6% · review |
| AMT29-27 | 16S paired | 258,628 | 51,175 (19.8%) | 2,165 (1.0%) | 9,063 (4.4%) | 15,525 (7.9%) | 180,700 | 69.9% · review |
| AMT29-27 | 18S concatenated | 3,519 | 707 (20.1%) | 455 (16.2%) | Not applicable | 0 (0.0%) | 2,357 | 67.0% · review |
| AMT29-28 | 16S paired | 310,014 | 61,906 (20.0%) | 1,199 (0.5%) | 3,756 (1.5%) | 11,648 (4.8%) | 231,505 | 74.7% · good |
| AMT29-28 | 18S concatenated | 5,176 | 986 (19.0%) | 490 (11.7%) | Not applicable | 0 (0.0%) | 3,700 | 71.5% · good |
| AMT29-29 | 16S paired | 225,502 | 44,246 (19.6%) | 1,002 (0.6%) | 2,295 (1.3%) | 11,086 (6.2%) | 166,873 | 74.0% · good |
| AMT29-29 | 18S concatenated | 3,256 | 590 (18.1%) | 453 (17.0%) | Not applicable | 0 (0.0%) | 2,213 | 68.0% · review |
| AMT29-30 | 16S paired | 286,658 | 55,169 (19.2%) | 1,142 (0.5%) | 3,422 (1.5%) | 13,299 (5.9%) | 213,626 | 74.5% · good |
| AMT29-30 | 18S concatenated | 2,736 | 468 (17.1%) | 378 (16.7%) | Not applicable | 0 (0.0%) | 1,890 | 69.1% · review |
| AMT29-31 | 16S paired | 368,112 | 69,611 (18.9%) | 1,526 (0.5%) | 7,902 (2.7%) | 26,962 (9.3%) | 262,111 | 71.2% · good |
| AMT29-31 | 18S concatenated | 2,726 | 446 (16.4%) | 421 (18.5%) | Not applicable | 0 (0.0%) | 1,859 | 68.2% · review |
| AMT29-32 | 16S paired | 262,062 | 48,337 (18.4%) | 1,135 (0.5%) | 2,875 (1.4%) | 12,166 (5.8%) | 197,549 | 75.4% · good |
| AMT29-32 | 18S concatenated | 5,982 | 980 (16.4%) | 468 (9.4%) | Not applicable | 0 (0.0%) | 4,534 | 75.8% · good |
| AMT29-33 | 16S paired | 313,001 | 63,184 (20.2%) | 1,310 (0.5%) | 3,453 (1.4%) | 14,609 (6.0%) | 230,445 | 73.6% · good |
| AMT29-33 | 18S concatenated | 3,330 | 634 (19.0%) | 545 (20.2%) | Not applicable | 0 (0.0%) | 2,151 | 64.6% · review |
| AMT29-34 | 16S paired | 493,523 | 89,751 (18.2%) | 1,965 (0.5%) | 8,153 (2.0%) | 33,308 (8.5%) | 360,346 | 73.0% · good |
| AMT29-34 | 18S concatenated | 9,045 | 1,526 (16.9%) | 709 (9.4%) | Not applicable | 0 (0.0%) | 6,810 | 75.3% · good |
| AMT29-35 | 16S paired | 525,498 | 103,406 (19.7%) | 1,517 (0.4%) | 6,503 (1.5%) | 32,652 (7.9%) | 381,420 | 72.6% · good |
| AMT29-35 | 18S concatenated | 6,361 | 1,315 (20.7%) | 528 (10.5%) | Not applicable | 0 (0.0%) | 4,518 | 71.0% · good |
| AMT29-36 | 16S paired | 620,743 | 118,046 (19.0%) | 2,532 (0.5%) | 11,072 (2.2%) | 37,575 (7.7%) | 451,518 | 72.7% · good |
| AMT29-36 | 18S concatenated | 38,799 | 6,214 (16.0%) | 917 (2.8%) | Not applicable | 576 (1.8%) | 31,092 | 80.1% · good |
| AMT29-37 | 16S paired | 876,468 | 164,281 (18.7%) | 3,611 (0.5%) | 17,004 (2.4%) | 66,676 (9.6%) | 624,896 | 71.3% · good |
| AMT29-37 | 18S concatenated | 11,114 | 2,016 (18.1%) | 848 (9.3%) | Not applicable | 0 (0.0%) | 8,250 | 74.2% · good |
| AMT29-38 | 16S paired | 514,408 | 97,366 (18.9%) | 1,724 (0.4%) | 6,828 (1.6%) | 23,663 (5.8%) | 384,827 | 74.8% · good |
| AMT29-38 | 18S concatenated | 11,781 | 2,207 (18.7%) | 667 (7.0%) | Not applicable | 0 (0.0%) | 8,907 | 75.6% · good |
| AMT29-39 | 16S paired | 252,397 | 56,310 (22.3%) | 773 (0.4%) | 2,754 (1.4%) | 13,239 (6.9%) | 179,321 | 71.0% · good |
| AMT29-39 | 18S concatenated | 7,025 | 1,635 (23.3%) | 521 (9.7%) | Not applicable | 0 (0.0%) | 4,869 | 69.3% · review |
| AMT29-40 | 16S paired | 583,342 | 106,140 (18.2%) | 1,343 (0.3%) | 6,290 (1.3%) | 35,915 (7.6%) | 433,654 | 74.3% · good |
| AMT29-40 | 18S concatenated | 10,988 | 1,901 (17.3%) | 490 (5.4%) | Not applicable | 0 (0.0%) | 8,597 | 78.2% · good |
| AMT29-41 | 16S paired | 506,193 | 96,279 (19.0%) | 1,404 (0.3%) | 5,920 (1.4%) | 31,887 (7.9%) | 370,703 | 73.2% · good |
| AMT29-41 | 18S concatenated | 16,580 | 3,158 (19.0%) | 719 (5.4%) | Not applicable | 0 (0.0%) | 12,703 | 76.6% · good |
| AMT29-42 | 16S paired | 300,738 | 53,280 (17.7%) | 1,199 (0.5%) | 4,169 (1.7%) | 19,804 (8.2%) | 222,286 | 73.9% · good |
| AMT29-42 | 18S concatenated | 4,372 | 722 (16.5%) | 497 (13.6%) | Not applicable | 0 (0.0%) | 3,153 | 72.1% · good |
| AMT29-43 | 16S paired | 333,941 | 59,150 (17.7%) | 1,660 (0.6%) | 3,881 (1.4%) | 23,113 (8.6%) | 246,137 | 73.7% · good |
| AMT29-43 | 18S concatenated | 5,236 | 820 (15.7%) | 391 (8.9%) | Not applicable | 0 (0.0%) | 4,025 | 76.9% · good |
| AMT29-44 | 16S paired | 387,767 | 70,723 (18.2%) | 845 (0.3%) | 3,610 (1.1%) | 27,577 (8.8%) | 285,012 | 73.5% · good |
| AMT29-44 | 18S concatenated | 17,239 | 2,702 (15.7%) | 743 (5.1%) | Not applicable | 0 (0.0%) | 13,794 | 80.0% · good |
| AMT29-45 | 16S paired | 236,802 | 42,486 (17.9%) | 908 (0.5%) | 2,938 (1.5%) | 16,611 (8.7%) | 173,859 | 73.4% · good |
| AMT29-45 | 18S concatenated | 5,882 | 936 (15.9%) | 434 (8.8%) | Not applicable | 0 (0.0%) | 4,512 | 76.7% · good |
| AMT29-46 | 16S paired | 75,537 | 13,333 (17.7%) | 698 (1.1%) | 1,320 (2.1%) | 4,865 (8.1%) | 55,321 | 73.2% · good |
| AMT29-46 | 18S concatenated | 1,613 | 234 (14.5%) | 311 (22.6%) | Not applicable | 0 (0.0%) | 1,068 | 66.2% · review |
| AMT29-47 | 16S paired | 303,055 | 52,671 (17.4%) | 1,285 (0.5%) | 4,120 (1.7%) | 20,864 (8.5%) | 224,115 | 74.0% · good |
| AMT29-47 | 18S concatenated | 8,386 | 1,341 (16.0%) | 699 (9.9%) | Not applicable | 0 (0.0%) | 6,346 | 75.7% · good |
| AMT29-48 | 16S paired | 167,864 | 29,069 (17.3%) | 1,018 (0.7%) | 2,194 (1.6%) | 10,455 (7.7%) | 125,128 | 74.5% · good |
| AMT29-48 | 18S concatenated | 8,185 | 1,258 (15.4%) | 637 (9.2%) | Not applicable | 0 (0.0%) | 6,290 | 76.8% · good |
| AMT29-49 | 16S paired | 459,568 | 83,824 (18.2%) | 1,702 (0.5%) | 6,728 (1.8%) | 32,761 (8.9%) | 334,553 | 72.8% · good |
| AMT29-49 | 18S concatenated | 17,515 | 2,862 (16.3%) | 672 (4.6%) | Not applicable | 0 (0.0%) | 13,981 | 79.8% · good |
| AMT29-50 | 16S paired | 348,125 | 61,760 (17.7%) | 1,283 (0.4%) | 3,930 (1.4%) | 21,126 (7.5%) | 260,026 | 74.7% · good |
| AMT29-50 | 18S concatenated | 10,479 | 1,742 (16.6%) | 638 (7.3%) | Not applicable | 0 (0.0%) | 8,099 | 77.3% · good |
| AMT29-51 | 16S paired | 311,496 | 55,797 (17.9%) | 1,058 (0.4%) | 3,040 (1.2%) | 22,356 (8.9%) | 229,245 | 73.6% · good |
| AMT29-51 | 18S concatenated | 6,227 | 924 (14.8%) | 378 (7.1%) | Not applicable | 0 (0.0%) | 4,925 | 79.1% · good |
| AMT29-52 | 16S paired | 268,555 | 49,180 (18.3%) | 742 (0.3%) | 3,000 (1.4%) | 17,556 (8.1%) | 198,077 | 73.8% · good |
| AMT29-52 | 18S concatenated | 6,586 | 1,106 (16.8%) | 342 (6.2%) | Not applicable | 0 (0.0%) | 5,138 | 78.0% · good |
| AMT29-53 | 16S paired | 298,942 | 55,431 (18.5%) | 672 (0.3%) | 2,038 (0.8%) | 7,375 (3.1%) | 233,426 | 78.1% · good |
| AMT29-53 | 18S concatenated | 10,127 | 1,636 (16.2%) | 321 (3.8%) | Not applicable | 0 (0.0%) | 8,170 | 80.7% · good |
| AMT29-54 | 16S paired | 59,315 | 11,017 (18.6%) | 379 (0.8%) | 902 (1.9%) | 2,178 (4.6%) | 44,839 | 75.6% · good |
| AMT29-54 | 18S concatenated | 2,522 | 376 (14.9%) | 218 (10.2%) | Not applicable | 0 (0.0%) | 1,928 | 76.4% · good |
| AMT29-55 | 16S paired | 46,007 | 8,141 (17.7%) | 431 (1.1%) | 665 (1.8%) | 1,593 (4.3%) | 35,177 | 76.5% · good |
| AMT29-55 | 18S concatenated | 6,567 | 941 (14.3%) | 173 (3.1%) | Not applicable | 0 (0.0%) | 5,453 | 83.0% · good |

#### Reads retained after DADA2

Each bar is the sample's combined non-chimeric 16S and 18S abundance after DADA2 filtering, denoising, 16S pair merging, and chimera removal.

0158,286316,573474,860633,146

AMT29-02: 175,601AMT29-02AMT29-03: 140,853AMT29-03AMT29-04: 109,982AMT29-04AMT29-05: 162,889AMT29-05AMT29-06: 116,021AMT29-06AMT29-07: 79,689AMT29-07AMT29-08: 54,183AMT29-08AMT29-09: 23,950AMT29-09AMT29-10: 26,015AMT29-10AMT29-11: 254,724AMT29-11AMT29-12: 290,368AMT29-12AMT29-13: 241,987AMT29-13AMT29-14: 200,415AMT29-14AMT29-15: 185,428AMT29-15AMT29-16: 140,818AMT29-16AMT29-17: 396,602AMT29-17AMT29-18: 159,352AMT29-18AMT29-19: 233,669AMT29-19AMT29-20: 256,576AMT29-20AMT29-21: 159,586AMT29-21AMT29-22: 188,367AMT29-22AMT29-23: 207,378AMT29-23AMT29-24: 139,498AMT29-24AMT29-25: 283,593AMT29-25AMT29-26: 142,750AMT29-26AMT29-27: 183,057AMT29-27AMT29-28: 235,205AMT29-28AMT29-29: 169,086AMT29-29AMT29-30: 215,516AMT29-30AMT29-31: 263,970AMT29-31AMT29-32: 202,083AMT29-32AMT29-33: 232,596AMT29-33AMT29-34: 367,156AMT29-34AMT29-35: 385,938AMT29-35AMT29-36: 482,610AMT29-36AMT29-37: 633,146AMT29-37AMT29-38: 393,734AMT29-38AMT29-39: 184,190AMT29-39AMT29-40: 442,251AMT29-40AMT29-41: 383,406AMT29-41AMT29-42: 225,439AMT29-42AMT29-43: 250,162AMT29-43AMT29-44: 298,806AMT29-44AMT29-45: 178,371AMT29-45AMT29-46: 56,389AMT29-46AMT29-47: 230,461AMT29-47AMT29-48: 131,418AMT29-48AMT29-49: 348,534AMT29-49AMT29-50: 268,125AMT29-50AMT29-51: 234,170AMT29-51AMT29-52: 203,215AMT29-52AMT29-53: 241,596AMT29-53AMT29-54: 46,767AMT29-54AMT29-55: 40,630AMT29-55

Basic bar plots

#### Domain composition by sample

Bars show relative abundance from `Corrected_Sequence_Counts`. Hover over a segment for its value.

Only Bacteria, Eukaryota and Archaea are displayed. Percentages use all assignments; other assignments remain in the exported data.

0%25%50%75%100%

AMT29-02 — Bacteria: 78.3%AMT29-02 — Eukaryota: 16.5%AMT29-02 — Archaea: 5.2%AMT29-02AMT29-03 — Bacteria: 76.4%AMT29-03 — Eukaryota: 20.0%AMT29-03 — Archaea: 3.6%AMT29-03AMT29-04 — Bacteria: 79.4%AMT29-04 — Eukaryota: 19.1%AMT29-04 — Archaea: 1.4%AMT29-04AMT29-05 — Bacteria: 71.0%AMT29-05 — Eukaryota: 23.0%AMT29-05 — Archaea: 6.0%AMT29-05AMT29-06 — Bacteria: 79.5%AMT29-06 — Eukaryota: 16.8%AMT29-06 — Archaea: 3.6%AMT29-06AMT29-07 — Bacteria: 82.2%AMT29-07 — Eukaryota: 14.5%AMT29-07 — Archaea: 3.3%AMT29-07AMT29-08 — Bacteria: 76.3%AMT29-08 — Eukaryota: 20.1%AMT29-08 — Archaea: 3.6%AMT29-08AMT29-09 — Bacteria: 85.3%AMT29-09 — Eukaryota: 13.0%AMT29-09 — Archaea: 1.7%AMT29-09AMT29-10 — Bacteria: 87.9%AMT29-10 — Eukaryota: 10.9%AMT29-10 — Archaea: 1.2%AMT29-10AMT29-11 — Bacteria: 82.4%AMT29-11 — Eukaryota: 16.2%AMT29-11 — Archaea: 1.4%AMT29-11AMT29-12 — Bacteria: 83.8%AMT29-12 — Eukaryota: 14.9%AMT29-12 — Archaea: 1.3%AMT29-12AMT29-13 — Bacteria: 83.4%AMT29-13 — Eukaryota: 15.5%AMT29-13 — Archaea: 1.1%AMT29-13AMT29-14 — Bacteria: 85.8%AMT29-14 — Eukaryota: 13.8%AMT29-14 — Archaea: 0.5%AMT29-14AMT29-15 — Bacteria: 87.8%AMT29-15 — Eukaryota: 11.5%AMT29-15 — Archaea: 0.7%AMT29-15AMT29-16 — Bacteria: 85.2%AMT29-16 — Eukaryota: 13.7%AMT29-16 — Archaea: 1.1%AMT29-16AMT29-17 — Bacteria: 90.0%AMT29-17 — Eukaryota: 9.7%AMT29-17 — Archaea: 0.3%AMT29-17AMT29-18 — Bacteria: 83.5%AMT29-18 — Eukaryota: 15.5%AMT29-18 — Archaea: 1.0%AMT29-18AMT29-19 — Bacteria: 92.2%AMT29-19 — Eukaryota: 7.1%AMT29-19 — Archaea: 0.8%AMT29-19AMT29-20 — Bacteria: 86.1%AMT29-20 — Eukaryota: 12.4%AMT29-20 — Archaea: 1.5%AMT29-20AMT29-21 — Bacteria: 89.3%AMT29-21 — Eukaryota: 9.2%AMT29-21 — Archaea: 1.5%AMT29-21AMT29-22 — Bacteria: 90.1%AMT29-22 — Eukaryota: 8.2%AMT29-22 — Archaea: 1.7%AMT29-22AMT29-23 — Bacteria: 88.9%AMT29-23 — Eukaryota: 9.8%AMT29-23 — Archaea: 1.3%AMT29-23AMT29-24 — Bacteria: 62.8%AMT29-24 — Eukaryota: 34.8%AMT29-24 — Archaea: 2.4%AMT29-24AMT29-25 — Bacteria: 88.4%AMT29-25 — Eukaryota: 9.6%AMT29-25 — Archaea: 2.0%AMT29-25AMT29-26 — Bacteria: 90.5%AMT29-26 — Eukaryota: 8.3%AMT29-26 — Archaea: 1.3%AMT29-26AMT29-27 — Bacteria: 88.5%AMT29-27 — Eukaryota: 7.9%AMT29-27 — Archaea: 3.5%AMT29-27AMT29-28 — Bacteria: 88.8%AMT29-28 — Eukaryota: 9.6%AMT29-28 — Archaea: 1.6%AMT29-28AMT29-29 — Bacteria: 89.9%AMT29-29 — Eukaryota: 8.2%AMT29-29 — Archaea: 1.9%AMT29-29AMT29-30 — Bacteria: 92.0%AMT29-30 — Eukaryota: 5.9%AMT29-30 — Archaea: 2.1%AMT29-30AMT29-31 — Bacteria: 92.7%AMT29-31 — Eukaryota: 4.8%AMT29-31 — Archaea: 2.4%AMT29-31AMT29-32 — Bacteria: 86.2%AMT29-32 — Eukaryota: 12.4%AMT29-32 — Archaea: 1.3%AMT29-32AMT29-33 — Bacteria: 90.1%AMT29-33 — Eukaryota: 6.1%AMT29-33 — Archaea: 3.8%AMT29-33AMT29-34 — Bacteria: 87.7%AMT29-34 — Eukaryota: 10.2%AMT29-34 — Archaea: 2.1%AMT29-34AMT29-35 — Bacteria: 91.6%AMT29-35 — Eukaryota: 7.1%AMT29-35 — Archaea: 1.3%AMT29-35AMT29-36 — Bacteria: 72.3%AMT29-36 — Eukaryota: 26.8%AMT29-36 — Archaea: 0.9%AMT29-36AMT29-37 — Bacteria: 91.3%AMT29-37 — Eukaryota: 7.4%AMT29-37 — Archaea: 1.3%AMT29-37AMT29-38 — Bacteria: 85.8%AMT29-38 — Eukaryota: 12.4%AMT29-38 — Archaea: 1.8%AMT29-38AMT29-39 — Bacteria: 84.3%AMT29-39 — Eukaryota: 14.6%AMT29-39 — Archaea: 1.1%AMT29-39AMT29-40 — Bacteria: 88.0%AMT29-40 — Eukaryota: 10.9%AMT29-40 — Archaea: 1.1%AMT29-40AMT29-41 — Bacteria: 81.8%AMT29-41 — Eukaryota: 16.7%AMT29-41 — Archaea: 1.5%AMT29-41AMT29-42 — Bacteria: 90.0%AMT29-42 — Eukaryota: 8.6%AMT29-42 — Archaea: 1.4%AMT29-42AMT29-43 — Bacteria: 90.1%AMT29-43 — Eukaryota: 9.2%AMT29-43 — Archaea: 0.7%AMT29-43AMT29-44 — Bacteria: 77.7%AMT29-44 — Eukaryota: 21.8%AMT29-44 — Archaea: 0.5%AMT29-44AMT29-45 — Bacteria: 84.9%AMT29-45 — Eukaryota: 13.7%AMT29-45 — Archaea: 1.4%AMT29-45AMT29-46 — Bacteria: 86.1%AMT29-46 — Eukaryota: 12.5%AMT29-46 — Archaea: 1.4%AMT29-46AMT29-47 — Bacteria: 83.3%AMT29-47 — Eukaryota: 15.3%AMT29-47 — Archaea: 1.3%AMT29-47AMT29-48 — Bacteria: 75.8%AMT29-48 — Eukaryota: 23.4%AMT29-48 — Archaea: 0.8%AMT29-48AMT29-49 — Bacteria: 78.9%AMT29-49 — Eukaryota: 19.7%AMT29-49 — Archaea: 1.4%AMT29-49AMT29-50 — Bacteria: 82.3%AMT29-50 — Eukaryota: 16.2%AMT29-50 — Archaea: 1.5%AMT29-50AMT29-51 — Bacteria: 86.9%AMT29-51 — Eukaryota: 12.2%AMT29-51 — Archaea: 0.9%AMT29-51AMT29-52 — Bacteria: 83.8%AMT29-52 — Eukaryota: 14.9%AMT29-52 — Archaea: 1.3%AMT29-52AMT29-53 — Bacteria: 79.0%AMT29-53 — Eukaryota: 18.9%AMT29-53 — Archaea: 2.1%AMT29-53AMT29-54 — Bacteria: 71.6%AMT29-54 — Eukaryota: 27.5%AMT29-54 — Archaea: 0.8%AMT29-54AMT29-55 — Bacteria: 40.5%AMT29-55 — Eukaryota: 55.3%AMT29-55 — Archaea: 4.2%AMT29-55

BacteriaEukaryotaArchaea

##### Sequence assignments

This breakdown uses the pipeline's `Sequence_Type` field and taxonomy labels. The broad 16S total includes prokaryotic, chloroplast, and mitochondrial 16S. The figure itself uses mutually exclusive categories, so each sequence count appears in only one bar.

**13,877,438**total 16S

**1,985,417**eukaryotic 18S

**279,599**chloroplast 16S

**4,566**mitochondrial 16S

**439**unassigned

Prokaryotic 16SProkaryotic 16S: 13,593,27313,593,273Eukaryotic 18SEukaryotic 18S: 1,985,4171,985,417Chloroplast 16SChloroplast 16S: 279,599279,599Mitochondrial 16SMitochondrial 16S: 4,5664,566UnassignedUnassigned: 439439

##### Sequence-assignment counts

| Assignment | Sequence abundance | Share of all assignments |
| --- | --- | --- |
| Total 16S | 13,877,438 | 87.5% |
| Prokaryotic 16S | 13,593,273 | 85.7% |
| Eukaryotic 18S | 1,985,417 | 12.5% |
| Chloroplast 16S | 279,599 | 1.8% |
| Mitochondrial 16S | 4,566 | 0.0% |
| Unassigned | 439 | 0.0% |
| Other | 0 | 0.0% |

**Total 16S** is a summary row and overlaps its three 16S subcategories; the remaining rows and the figure are mutually exclusive.

Taxonomic summary

#### Interactive taxonomy bar plot

This QIIME 2-style view shows each sample as a 100% stacked bar. Choose a taxonomy level, then sort by SampleID or available sample-sheet metadata such as Condition, Latitude, Longitude or Depth. Counts use `Corrected_Sequence_Counts`; hover over a segment for its taxon, rank, relative abundance, count and sample metadata.

Taxonomy level

Sort samples by


Choose samples and metadata filters

All samples start included. Choose a field and uncheck values to hide them, for example Mock under Condition. Choose SampleID to include or exclude individual samples. Selections persist when you switch fields. Samples must match every active field; checked values within a field are alternatives. Blank metadata is a selectable value.

Filter field

Select all values

Clear all values

Reset all filters


Kingdom and Phylum are SILVA ranks; Supergroup, Division and Subdivision are PR2 ranks. Other databases do not supply these ranks, so their counts appear as unassigned at that level. ProPortal ecotypes are a separate annotation, not a universal rank.

Filters affect only this taxonomy view, not the whole-run quality-control summaries or exported data. Labels below the bars show the selected sorting field; sample IDs remain available on hover. Metadata numbers sort numerically, with blanks last.

The scrollable key includes every taxon observed in the selected samples. Colours repeat in a fixed order when the palette is exhausted; hover text and names distinguish taxa sharing a colour. No rare taxa are combined into Other.

##### All observed taxa

| # | Taxon | Total abundance | Relative abundance | Samples detected |
| --- | --- | --- | --- | --- |


Interactive controls require JavaScript. This static summary includes all samples and all taxa using each record's first informative SILVA or PR2 rank.

PseudomonadotaPseudomonadota: 7,654,1857,654,185CyanobacteriotaCyanobacteriota: 3,165,4263,165,426BacteroidotaBacteroidota: 1,420,0031,420,003AlveolataAlveolata: 1,009,7191,009,719OpisthokontaOpisthokonta: 582,644582,644FidelibacterotaFidelibacterota: 306,755306,755ActinomycetotaActinomycetota: 270,989270,989ThermoplasmatotaThermoplasmatota: 252,918252,918StramenopilesStramenopiles: 231,567231,567HaptophytaHaptophyta: 204,203204,203VerrucomicrobiotaVerrucomicrobiota: 155,647155,647Incertae\_SedisIncertae\_Sedis: 104,658104,658PlanctomycetotaPlanctomycetota: 67,30467,304ChlorophytaChlorophyta: 52,15852,158BdellovibrionotaBdellovibrionota: 44,41444,414RhizariaRhizaria: 38,81538,815BacteriaBacteria: 35,42535,425MinisyncoccotaMinisyncoccota: 31,77831,778Candidatus\_DadaibacteriotaCandidatus\_Dadaibacteriota: 31,68131,681FusobacteriotaFusobacteriota: 29,22629,226DesulfobacterotaDesulfobacterota: 26,21126,211EukaryotaEukaryota: 22,89422,894TelonemiaTelonemia: 17,47817,478KiritimatiellotaKiritimatiellota: 13,85013,850BalneolotaBalneolota: 13,27813,278PicozoaPicozoa: 11,50911,509PAUC34fPAUC34f: 10,94510,945MyxococcotaMyxococcota: 9,9119,911VulcanimicrobiotaVulcanimicrobiota: 9,6389,638Chloroflexota--otherChloroflexota--other: 8,1298,129Bdellovibrionota--otherBdellovibrionota--other: 6,3766,376KathablepharidaceaKathablepharidacea: 4,7484,748CryptophytaCryptophyta: 4,7094,709PrasinodermophytaPrasinodermophyta: 4,4774,477ThermoproteotaThermoproteota: 2,1312,131TSARTSAR: 1,9471,947CentroplasthelidaCentroplasthelida: 1,0341,034ArchaeplastidaArchaeplastida: 686686ChlamydiotaChlamydiota: 561561DiscobaDiscoba: 558558BacillotaBacillota: 504504GemmatimonadotaGemmatimonadota: 414414UnassignedUnassigned: 404404NanobdellotaNanobdellota: 275275RhodothermotaRhodothermota: 199199FibrobacterotaFibrobacterota: 169169MycoplasmatotaMycoplasmatota: 154154NitrospinotaNitrospinota: 120120LentisphaerotaLentisphaerota: 9494NB1-jNB1-j: 9393StreptophytaStreptophyta: 7676Candidatus\_BabelotaCandidatus\_Babelota: 3434ClostridiotaClostridiota: 2727AcidobacteriotaAcidobacteriota: 2323Rhizaria:nuclRhizaria:nucl: 2222ChlorobiotaChlorobiota: 1616DesulfotomaculotaDesulfotomaculota: 1515Cryptophyta:nuclCryptophyta:nucl: 1313SpirochaetotaSpirochaetota: 1313DiscoseaDiscosea: 1313Bacillota--otherBacillota--other: 1111NitrospirotaNitrospirota: 1010Candidatus\_PoribacteriotaCandidatus\_Poribacteriota: 66Candidatus\_HydrogenedentotaCandidatus\_Hydrogenedentota: 44Candidatus\_SumerlaeotaCandidatus\_Sumerlaeota: 22

| # | Taxon | Total abundance | Samples detected |
| --- | --- | --- | --- |
| 1 | Pseudomonadota | 7,654,185 | 54 |
| 2 | Cyanobacteriota | 3,165,426 | 54 |
| 3 | Bacteroidota | 1,420,003 | 54 |
| 4 | Alveolata | 1,009,719 | 54 |
| 5 | Opisthokonta | 582,644 | 54 |
| 6 | Fidelibacterota | 306,755 | 54 |
| 7 | Actinomycetota | 270,989 | 54 |
| 8 | Thermoplasmatota | 252,918 | 54 |
| 9 | Stramenopiles | 231,567 | 54 |
| 10 | Haptophyta | 204,203 | 54 |
| 11 | Verrucomicrobiota | 155,647 | 54 |
| 12 | Incertae\_Sedis | 104,658 | 54 |
| 13 | Planctomycetota | 67,304 | 54 |
| 14 | Chlorophyta | 52,158 | 54 |
| 15 | Bdellovibrionota | 44,414 | 54 |
| 16 | Rhizaria | 38,815 | 52 |
| 17 | Bacteria | 35,425 | 54 |
| 18 | Minisyncoccota | 31,778 | 54 |
| 19 | Candidatus\_Dadaibacteriota | 31,681 | 54 |
| 20 | Fusobacteriota | 29,226 | 53 |
| 21 | Desulfobacterota | 26,211 | 54 |
| 22 | Eukaryota | 22,894 | 45 |
| 23 | Telonemia | 17,478 | 51 |
| 24 | Kiritimatiellota | 13,850 | 50 |
| 25 | Balneolota | 13,278 | 46 |
| 26 | Picozoa | 11,509 | 49 |
| 27 | PAUC34f | 10,945 | 50 |
| 28 | Myxococcota | 9,911 | 53 |
| 29 | Vulcanimicrobiota | 9,638 | 46 |
| 30 | Chloroflexota--other | 8,129 | 45 |
| 31 | Bdellovibrionota--other | 6,376 | 51 |
| 32 | Kathablepharidacea | 4,748 | 43 |
| 33 | Cryptophyta | 4,709 | 39 |
| 34 | Prasinodermophyta | 4,477 | 36 |
| 35 | Thermoproteota | 2,131 | 27 |
| 36 | TSAR | 1,947 | 19 |
| 37 | Centroplasthelida | 1,034 | 22 |
| 38 | Archaeplastida | 686 | 17 |
| 39 | Chlamydiota | 561 | 28 |
| 40 | Discoba | 558 | 7 |
| 41 | Bacillota | 504 | 14 |
| 42 | Gemmatimonadota | 414 | 15 |
| 43 | Unassigned | 404 | 13 |
| 44 | Nanobdellota | 275 | 16 |
| 45 | Rhodothermota | 199 | 22 |
| 46 | Fibrobacterota | 169 | 7 |
| 47 | Mycoplasmatota | 154 | 16 |
| 48 | Nitrospinota | 120 | 5 |
| 49 | Lentisphaerota | 94 | 8 |
| 50 | NB1-j | 93 | 9 |
| 51 | Streptophyta | 76 | 4 |
| 52 | Candidatus\_Babelota | 34 | 5 |
| 53 | Clostridiota | 27 | 2 |
| 54 | Acidobacteriota | 23 | 3 |
| 55 | Rhizaria:nucl | 22 | 1 |
| 56 | Chlorobiota | 16 | 3 |
| 57 | Desulfotomaculota | 15 | 2 |
| 58 | Cryptophyta:nucl | 13 | 1 |
| 59 | Spirochaetota | 13 | 1 |
| 60 | Discosea | 13 | 1 |
| 61 | Bacillota--other | 11 | 1 |
| 62 | Nitrospirota | 10 | 1 |
| 63 | Candidatus\_Poribacteriota | 6 | 1 |
| 64 | Candidatus\_Hydrogenedentota | 4 | 1 |
| 65 | Candidatus\_Sumerlaeota | 2 | 1 |

Experimental supplement

#### Unmerged 16S linked-read rescue

The workflow automatically runs a second DADA2 pass that retains denoised read pairs that failed normal merging. Features unique to that pass were classified with SILVA and PR2 and written to a separate wide table. They are **not** included in the canonical ASV table, richness totals, taxonomic bar plots, or internal-standard correction, which prevents automatic double-counting.

**17,800**supplemental linked features

**102,188**reads represented in supplement

**54**samples with linked reads

**1,256**supplemental chloroplast features

Treat this output as a sensitivity analysis. Linked forward/reverse representations are not interchangeable with ordinary merged ASVs; inspect and validate them before adding them to a downstream dataset.

Optional analysis

#### Internal-standard correction

These offline HTML charts support hover values and horizontal scrolling. Recovery ratios and copy abundances use logarithmic y-axes so large dynamic ranges remain visible. Open a correction method below to inspect its domain-abundance plot.

###### Recovery ratios by sample (log10 scale)

5.72e-075.98e-066.26e-050.0006550.00685

AMT29-02 — BP: 6.95658e-05AMT29-03 — BP: 6.85841e-05AMT29-04 — BP: 9.72516e-05AMT29-05 — BP: 0.00018941AMT29-06 — BP: 0.000104139AMT29-07 — BP: 7.99077e-05AMT29-08 — BP: 0.000167354AMT29-09 — BP: 3.75168e-05AMT29-10 — BP: 5.19269e-05AMT29-11 — BP: 0.000270231AMT29-12 — BP: 0.000409769AMT29-13 — BP: 0.000244449AMT29-14 — BP: 0.000157673AMT29-15 — BP: 0.00017455AMT29-16 — BP: 0.000129792AMT29-17 — BP: 0.000590903AMT29-18 — BP: 0.000143926AMT29-19 — BP: 0.000195245AMT29-20 — BP: 0.000409395AMT29-21 — BP: 0.00020985AMT29-22 — BP: 0.000102433AMT29-23 — BP: 0.000166627AMT29-24 — BP: 9.79196e-05AMT29-25 — BP: 0.000177951AMT29-26 — BP: 2.34642e-05AMT29-27 — BP: 5.72772e-05AMT29-28 — BP: 8.57997e-05AMT29-29 — BP: 1.35341e-05AMT29-30 — BP: 5.61109e-05AMT29-31 — BP: 6.59327e-05AMT29-32 — BP: 7.50996e-05AMT29-33 — BP: 7.45522e-05AMT29-34 — BP: 8.12615e-05AMT29-35 — BP: 0.0025786AMT29-37 — BP: 0.000237105AMT29-38 — BP: 8.51905e-05AMT29-39 — BP: 9.21814e-05AMT29-40 — BP: 0.00029549AMT29-41 — BP: 1.85026e-06AMT29-42 — BP: 0.00024538AMT29-43 — BP: 0.000355337AMT29-44 — BP: 0.0010138AMT29-45 — BP: 0.000148394AMT29-46 — BP: 6.38889e-05AMT29-47 — BP: 0.000168604AMT29-48 — BP: 0.0002521AMT29-49 — BP: 0.000502103AMT29-50 — BP: 0.000399515AMT29-51 — BP: 0.000133565AMT29-52 — BP: 0.000243757AMT29-53 — BP: 8.70626e-05AMT29-54 — BP: 0.000106749AMT29-55 — BP: 3.26217e-05AMT29-02 — DR: 3.77505e-05AMT29-03 — DR: 3.10827e-05AMT29-04 — DR: 5.08283e-05AMT29-05 — DR: 0.000133948AMT29-06 — DR: 4.64598e-05AMT29-07 — DR: 3.83424e-05AMT29-08 — DR: 7.70655e-05AMT29-09 — DR: 2.11627e-05AMT29-10 — DR: 4.54481e-05AMT29-11 — DR: 0.000201968AMT29-12 — DR: 0.00032825AMT29-13 — DR: 0.000225595AMT29-14 — DR: 0.000139475AMT29-15 — DR: 0.000188641AMT29-16 — DR: 0.00013005AMT29-17 — DR: 0.000576642AMT29-18 — DR: 9.12622e-05AMT29-19 — DR: 0.000127086AMT29-20 — DR: 0.00031414AMT29-21 — DR: 0.000183668AMT29-22 — DR: 7.04022e-05AMT29-23 — DR: 0.000106796AMT29-24 — DR: 7.34592e-05AMT29-25 — DR: 0.00014701AMT29-26 — DR: 7.56614e-06AMT29-27 — DR: 3.3013e-05AMT29-28 — DR: 2.50316e-05AMT29-29 — DR: 1.42146e-05AMT29-30 — DR: 2.41243e-05AMT29-31 — DR: 2.61602e-05AMT29-32 — DR: 1.6999e-05AMT29-33 — DR: 3.10208e-05AMT29-34 — DR: 7.00768e-05AMT29-35 — DR: 0.00145829AMT29-36 — DR: 6.81576e-06AMT29-37 — DR: 0.000176736AMT29-38 — DR: 2.87466e-05AMT29-39 — DR: 8.62443e-05AMT29-40 — DR: 0.000303357AMT29-41 — DR: 2.69902e-06AMT29-42 — DR: 0.000206927AMT29-43 — DR: 0.000239809AMT29-44 — DR: 0.000714839AMT29-45 — DR: 0.000159566AMT29-46 — DR: 5.44839e-05AMT29-47 — DR: 0.00017383AMT29-48 — DR: 0.000183279AMT29-49 — DR: 0.000472646AMT29-50 — DR: 0.000297525AMT29-51 — DR: 0.000186568AMT29-52 — DR: 0.000170009AMT29-53 — DR: 7.74595e-05AMT29-54 — DR: 5.77569e-05AMT29-55 — DR: 2.60323e-05AMT29-02 — TT: 0.000183175AMT29-03 — TT: 0.000178368AMT29-04 — TT: 0.000240255AMT29-05 — TT: 0.00056306AMT29-06 — TT: 0.000254504AMT29-07 — TT: 0.000213146AMT29-08 — TT: 0.000412341AMT29-09 — TT: 0.000105542AMT29-10 — TT: 0.000102436AMT29-11 — TT: 0.000667051AMT29-12 — TT: 0.000956614AMT29-13 — TT: 0.000501211AMT29-14 — TT: 0.000403802AMT29-15 — TT: 0.000441764AMT29-16 — TT: 0.000298578AMT29-17 — TT: 0.00127325AMT29-18 — TT: 0.000347249AMT29-19 — TT: 0.000586792AMT29-20 — TT: 0.000847046AMT29-21 — TT: 0.000506603AMT29-22 — TT: 0.000274502AMT29-23 — TT: 0.000561606AMT29-24 — TT: 0.000243336AMT29-25 — TT: 0.000509869AMT29-26 — TT: 0.000132476AMT29-27 — TT: 0.000234979AMT29-28 — TT: 0.000263844AMT29-29 — TT: 0.000192802AMT29-30 — TT: 0.000263574AMT29-31 — TT: 0.000340244AMT29-32 — TT: 0.000214458AMT29-33 — TT: 0.000254866AMT29-34 — TT: 0.000359963AMT29-35 — TT: 0.00463003AMT29-36 — TT: 3.34145e-05AMT29-37 — TT: 0.000916764AMT29-38 — TT: 0.000339116AMT29-39 — TT: 0.000321886AMT29-40 — TT: 0.00106504AMT29-41 — TT: 4.4989e-06AMT29-42 — TT: 0.000577939AMT29-43 — TT: 0.000653969AMT29-44 — TT: 0.00227794AMT29-45 — TT: 0.000362941AMT29-46 — TT: 0.000140584AMT29-47 — TT: 0.000571409AMT29-48 — TT: 0.000718826AMT29-49 — TT: 0.00116027AMT29-50 — TT: 0.000736833AMT29-51 — TT: 0.000584687AMT29-52 — TT: 0.000648803AMT29-53 — TT: 0.000234024AMT29-54 — TT: 0.000189881AMT29-55 — TT: 5.68135e-05AMT29-02 — recovery mean: 9.68303e-05AMT29-03 — recovery mean: 9.26783e-05AMT29-04 — recovery mean: 0.000129445AMT29-05 — recovery mean: 0.000295473AMT29-06 — recovery mean: 0.000135034AMT29-07 — recovery mean: 0.000110465AMT29-08 — recovery mean: 0.00021892AMT29-09 — recovery mean: 5.47404e-05AMT29-10 — recovery mean: 6.66038e-05AMT29-11 — recovery mean: 0.00037975AMT29-12 — recovery mean: 0.000564877AMT29-13 — recovery mean: 0.000323751AMT29-14 — recovery mean: 0.00023365AMT29-15 — recovery mean: 0.000268318AMT29-16 — recovery mean: 0.00018614AMT29-17 — recovery mean: 0.000813598AMT29-18 — recovery mean: 0.000194146AMT29-19 — recovery mean: 0.000303041AMT29-20 — recovery mean: 0.000523527AMT29-21 — recovery mean: 0.00030004AMT29-22 — recovery mean: 0.000149112AMT29-23 — recovery mean: 0.000278343AMT29-24 — recovery mean: 0.000138238AMT29-25 — recovery mean: 0.000278277AMT29-26 — recovery mean: 5.45021e-05AMT29-27 — recovery mean: 0.000108423AMT29-28 — recovery mean: 0.000124892AMT29-29 — recovery mean: 7.35169e-05AMT29-30 — recovery mean: 0.000114603AMT29-31 — recovery mean: 0.000144112AMT29-32 — recovery mean: 0.000102185AMT29-33 — recovery mean: 0.000120146AMT29-34 — recovery mean: 0.000170434AMT29-35 — recovery mean: 0.00288897AMT29-36 — recovery mean: 1.34101e-05AMT29-37 — recovery mean: 0.000443535AMT29-38 — recovery mean: 0.000151018AMT29-39 — recovery mean: 0.000166771AMT29-40 — recovery mean: 0.000554629AMT29-41 — recovery mean: 3.01606e-06AMT29-42 — recovery mean: 0.000343415AMT29-43 — recovery mean: 0.000416372AMT29-44 — recovery mean: 0.00133553AMT29-45 — recovery mean: 0.000223634AMT29-46 — recovery mean: 8.63189e-05AMT29-47 — recovery mean: 0.000304614AMT29-48 — recovery mean: 0.000384735AMT29-49 — recovery mean: 0.000711671AMT29-50 — recovery mean: 0.000477958AMT29-51 — recovery mean: 0.000301607AMT29-52 — recovery mean: 0.00035419AMT29-53 — recovery mean: 0.000132849AMT29-54 — recovery mean: 0.000118129AMT29-55 — recovery mean: 3.84892e-05AMT29-02 — recovery median: 6.95658e-05AMT29-03 — recovery median: 6.85841e-05AMT29-04 — recovery median: 9.72516e-05AMT29-05 — recovery median: 0.00018941AMT29-06 — recovery median: 0.000104139AMT29-07 — recovery median: 7.99077e-05AMT29-08 — recovery median: 0.000167354AMT29-09 — recovery median: 3.75168e-05AMT29-10 — recovery median: 5.19269e-05AMT29-11 — recovery median: 0.000270231AMT29-12 — recovery median: 0.000409769AMT29-13 — recovery median: 0.000244449AMT29-14 — recovery median: 0.000157673AMT29-15 — recovery median: 0.000188641AMT29-16 — recovery median: 0.00013005AMT29-17 — recovery median: 0.000590903AMT29-18 — recovery median: 0.000143926AMT29-19 — recovery median: 0.000195245AMT29-20 — recovery median: 0.000409395AMT29-21 — recovery median: 0.00020985AMT29-22 — recovery median: 0.000102433AMT29-23 — recovery median: 0.000166627AMT29-24 — recovery median: 9.79196e-05AMT29-25 — recovery median: 0.000177951AMT29-26 — recovery median: 2.34642e-05AMT29-27 — recovery median: 5.72772e-05AMT29-28 — recovery median: 8.57997e-05AMT29-29 — recovery median: 1.42146e-05AMT29-30 — recovery median: 5.61109e-05AMT29-31 — recovery median: 6.59327e-05AMT29-32 — recovery median: 7.50996e-05AMT29-33 — recovery median: 7.45522e-05AMT29-34 — recovery median: 8.12615e-05AMT29-35 — recovery median: 0.0025786AMT29-36 — recovery median: 6.81576e-06AMT29-37 — recovery median: 0.000237105AMT29-38 — recovery median: 8.51905e-05AMT29-39 — recovery median: 9.21814e-05AMT29-40 — recovery median: 0.000303357AMT29-41 — recovery median: 2.69902e-06AMT29-42 — recovery median: 0.00024538AMT29-43 — recovery median: 0.000355337AMT29-44 — recovery median: 0.0010138AMT29-45 — recovery median: 0.000159566AMT29-46 — recovery median: 6.38889e-05AMT29-47 — recovery median: 0.00017383AMT29-48 — recovery median: 0.0002521AMT29-49 — recovery median: 0.000502103AMT29-50 — recovery median: 0.000399515AMT29-51 — recovery median: 0.000186568AMT29-52 — recovery median: 0.000243757AMT29-53 — recovery median: 8.70626e-05AMT29-54 — recovery median: 0.000106749AMT29-55 — recovery median: 3.26217e-05AMT29-02 — BP DR mean: 5.36582e-05AMT29-03 — BP DR mean: 4.98334e-05AMT29-04 — BP DR mean: 7.404e-05AMT29-05 — BP DR mean: 0.000161679AMT29-06 — BP DR mean: 7.52995e-05AMT29-07 — BP DR mean: 5.9125e-05AMT29-08 — BP DR mean: 0.00012221AMT29-09 — BP DR mean: 2.93397e-05AMT29-10 — BP DR mean: 4.86875e-05AMT29-11 — BP DR mean: 0.000236099AMT29-12 — BP DR mean: 0.000369009AMT29-13 — BP DR mean: 0.000235022AMT29-14 — BP DR mean: 0.000148574AMT29-15 — BP DR mean: 0.000181596AMT29-16 — BP DR mean: 0.000129921AMT29-17 — BP DR mean: 0.000583772AMT29-18 — BP DR mean: 0.000117594AMT29-19 — BP DR mean: 0.000161165AMT29-20 — BP DR mean: 0.000361767AMT29-21 — BP DR mean: 0.000196759AMT29-22 — BP DR mean: 8.64176e-05AMT29-23 — BP DR mean: 0.000136711AMT29-24 — BP DR mean: 8.56894e-05AMT29-25 — BP DR mean: 0.00016248AMT29-26 — BP DR mean: 1.55152e-05AMT29-27 — BP DR mean: 4.51451e-05AMT29-28 — BP DR mean: 5.54156e-05AMT29-29 — BP DR mean: 1.38743e-05AMT29-30 — BP DR mean: 4.01176e-05AMT29-31 — BP DR mean: 4.60464e-05AMT29-32 — BP DR mean: 4.60493e-05AMT29-33 — BP DR mean: 5.27865e-05AMT29-34 — BP DR mean: 7.56692e-05AMT29-35 — BP DR mean: 0.00201844AMT29-36 — BP DR mean: 3.40788e-06AMT29-37 — BP DR mean: 0.00020692AMT29-38 — BP DR mean: 5.69686e-05AMT29-39 — BP DR mean: 8.92129e-05AMT29-40 — BP DR mean: 0.000299423AMT29-41 — BP DR mean: 2.27464e-06AMT29-42 — BP DR mean: 0.000226154AMT29-43 — BP DR mean: 0.000297573AMT29-44 — BP DR mean: 0.000864322AMT29-45 — BP DR mean: 0.00015398AMT29-46 — BP DR mean: 5.91864e-05AMT29-47 — BP DR mean: 0.000171217AMT29-48 — BP DR mean: 0.00021769AMT29-49 — BP DR mean: 0.000487374AMT29-50 — BP DR mean: 0.00034852AMT29-51 — BP DR mean: 0.000160067AMT29-52 — BP DR mean: 0.000206883AMT29-53 — BP DR mean: 8.22611e-05AMT29-54 — BP DR mean: 8.2253e-05AMT29-55 — BP DR mean: 2.9327e-05AMT29-02 — BP TT mean: 0.00012637AMT29-03 — BP TT mean: 0.000123476AMT29-04 — BP TT mean: 0.000168754AMT29-05 — BP TT mean: 0.000376235AMT29-06 — BP TT mean: 0.000179321AMT29-07 — BP TT mean: 0.000146527AMT29-08 — BP TT mean: 0.000289847AMT29-09 — BP TT mean: 7.15293e-05AMT29-10 — BP TT mean: 7.71816e-05AMT29-11 — BP TT mean: 0.000468641AMT29-12 — BP TT mean: 0.000683191AMT29-13 — BP TT mean: 0.00037283AMT29-14 — BP TT mean: 0.000280738AMT29-15 — BP TT mean: 0.000308157AMT29-16 — BP TT mean: 0.000214185AMT29-17 — BP TT mean: 0.000932076AMT29-18 — BP TT mean: 0.000245587AMT29-19 — BP TT mean: 0.000391018AMT29-20 — BP TT mean: 0.00062822AMT29-21 — BP TT mean: 0.000358227AMT29-22 — BP TT mean: 0.000188467AMT29-23 — BP TT mean: 0.000364116AMT29-24 — BP TT mean: 0.000170628AMT29-25 — BP TT mean: 0.00034391AMT29-26 — BP TT mean: 7.79701e-05AMT29-27 — BP TT mean: 0.000146128AMT29-28 — BP TT mean: 0.000174822AMT29-29 — BP TT mean: 0.000103168AMT29-30 — BP TT mean: 0.000159842AMT29-31 — BP TT mean: 0.000203088AMT29-32 — BP TT mean: 0.000144779AMT29-33 — BP TT mean: 0.000164709AMT29-34 — BP TT mean: 0.000220612AMT29-35 — BP TT mean: 0.00360431AMT29-36 — BP TT mean: 1.67073e-05AMT29-37 — BP TT mean: 0.000576935AMT29-38 — BP TT mean: 0.000212154AMT29-39 — BP TT mean: 0.000207034AMT29-40 — BP TT mean: 0.000680265AMT29-41 — BP TT mean: 3.17458e-06AMT29-42 — BP TT mean: 0.00041166AMT29-43 — BP TT mean: 0.000504653AMT29-44 — BP TT mean: 0.00164587AMT29-45 — BP TT mean: 0.000255668AMT29-46 — BP TT mean: 0.000102236AMT29-47 — BP TT mean: 0.000370007AMT29-48 — BP TT mean: 0.000485463AMT29-49 — BP TT mean: 0.000831184AMT29-50 — BP TT mean: 0.000568174AMT29-51 — BP TT mean: 0.000359126AMT29-52 — BP TT mean: 0.00044628AMT29-53 — BP TT mean: 0.000160543AMT29-54 — BP TT mean: 0.000148315AMT29-55 — BP TT mean: 4.47176e-05AMT29-02 — DR TT mean: 0.000110463AMT29-03 — DR TT mean: 0.000104725AMT29-04 — DR TT mean: 0.000145542AMT29-05 — DR TT mean: 0.000348504AMT29-06 — DR TT mean: 0.000150482AMT29-07 — DR TT mean: 0.000125744AMT29-08 — DR TT mean: 0.000244703AMT29-09 — DR TT mean: 6.33522e-05AMT29-10 — DR TT mean: 7.39422e-05AMT29-11 — DR TT mean: 0.000434509AMT29-12 — DR TT mean: 0.000642432AMT29-13 — DR TT mean: 0.000363403AMT29-14 — DR TT mean: 0.000271638AMT29-15 — DR TT mean: 0.000315202AMT29-16 — DR TT mean: 0.000214314AMT29-17 — DR TT mean: 0.000924945AMT29-18 — DR TT mean: 0.000219255AMT29-19 — DR TT mean: 0.000356939AMT29-20 — DR TT mean: 0.000580593AMT29-21 — DR TT mean: 0.000345135AMT29-22 — DR TT mean: 0.000172452AMT29-23 — DR TT mean: 0.000334201AMT29-24 — DR TT mean: 0.000158397AMT29-25 — DR TT mean: 0.000328439AMT29-26 — DR TT mean: 7.00211e-05AMT29-27 — DR TT mean: 0.000133996AMT29-28 — DR TT mean: 0.000144438AMT29-29 — DR TT mean: 0.000103508AMT29-30 — DR TT mean: 0.000143849AMT29-31 — DR TT mean: 0.000183202AMT29-32 — DR TT mean: 0.000115728AMT29-33 — DR TT mean: 0.000142943AMT29-34 — DR TT mean: 0.00021502AMT29-35 — DR TT mean: 0.00304416AMT29-36 — DR TT mean: 2.01151e-05AMT29-37 — DR TT mean: 0.00054675AMT29-38 — DR TT mean: 0.000183932AMT29-39 — DR TT mean: 0.000204065AMT29-40 — DR TT mean: 0.000684199AMT29-41 — DR TT mean: 3.59896e-06AMT29-42 — DR TT mean: 0.000392433AMT29-43 — DR TT mean: 0.000446889AMT29-44 — DR TT mean: 0.00149639AMT29-45 — DR TT mean: 0.000261254AMT29-46 — DR TT mean: 9.75339e-05AMT29-47 — DR TT mean: 0.00037262AMT29-48 — DR TT mean: 0.000451053AMT29-49 — DR TT mean: 0.000816455AMT29-50 — DR TT mean: 0.000517179AMT29-51 — DR TT mean: 0.000385627AMT29-52 — DR TT mean: 0.000409406AMT29-53 — DR TT mean: 0.000155742AMT29-54 — DR TT mean: 0.000123819AMT29-55 — DR TT mean: 4.14229e-05AMT29-02AMT29-03AMT29-04AMT29-05AMT29-06AMT29-07AMT29-08AMT29-09AMT29-10AMT29-11AMT29-12AMT29-13AMT29-14AMT29-15AMT29-16AMT29-17AMT29-18AMT29-19AMT29-20AMT29-21AMT29-22AMT29-23AMT29-24AMT29-25AMT29-26AMT29-27AMT29-28AMT29-29AMT29-30AMT29-31AMT29-32AMT29-33AMT29-34AMT29-35AMT29-36AMT29-37AMT29-38AMT29-39AMT29-40AMT29-41AMT29-42AMT29-43AMT29-44AMT29-45AMT29-46AMT29-47AMT29-48AMT29-49AMT29-50AMT29-51AMT29-52AMT29-53AMT29-54AMT29-55

BPDRTTrecovery meanrecovery medianBP DR meanBP TT meanDR TT mean

##### Domain abundance by correction method

BP

###### Domain copies per unit — BP (log10 scale)

14,1381,085,43383,332,1876,397,677,722491,170,116,612

AMT29-02 — Archaea: 1.67912e+08AMT29-03 — Archaea: 1.02724e+08AMT29-04 — Archaea: 2.07251e+07AMT29-05 — Archaea: 7.25875e+07AMT29-06 — Archaea: 4.91825e+07AMT29-07 — Archaea: 3.97428e+07AMT29-08 — Archaea: 1.14783e+07AMT29-09 — Archaea: 1.20714e+07AMT29-10 — Archaea: 7.4056e+06AMT29-11 — Archaea: 1.85384e+07AMT29-12 — Archaea: 1.23134e+07AMT29-13 — Archaea: 1.33488e+07AMT29-14 — Archaea: 7.27143e+06AMT29-15 — Archaea: 9.40326e+06AMT29-16 — Archaea: 1.53907e+07AMT29-17 — Archaea: 2.44204e+06AMT29-18 — Archaea: 1.36645e+07AMT29-19 — Archaea: 1.07118e+07AMT29-20 — Archaea: 1.25643e+07AMT29-21 — Archaea: 1.46101e+07AMT29-22 — Archaea: 4.01658e+07AMT29-23 — Archaea: 2.10677e+07AMT29-24 — Archaea: 5.36552e+07AMT29-25 — Archaea: 4.00875e+07AMT29-26 — Archaea: 9.89905e+07AMT29-27 — Archaea: 1.52531e+08AMT29-28 — Archaea: 5.65141e+07AMT29-29 — Archaea: 3.12007e+08AMT29-30 — Archaea: 1.00929e+08AMT29-31 — Archaea: 1.25925e+08AMT29-32 — Archaea: 4.73871e+07AMT29-33 — Archaea: 1.51226e+08AMT29-34 — Archaea: 1.27689e+08AMT29-35 — Archaea: 2.56707e+06AMT29-37 — Archaea: 4.51782e+07AMT29-38 — Archaea: 1.12194e+08AMT29-39 — Archaea: 3.1946e+07AMT29-40 — Archaea: 2.11725e+07AMT29-41 — Archaea: 4.23091e+09AMT29-42 — Archaea: 1.64958e+07AMT29-43 — Archaea: 6.48199e+06AMT29-44 — Archaea: 2.02502e+06AMT29-45 — Archaea: 2.32206e+07AMT29-46 — Archaea: 1.69025e+07AMT29-47 — Archaea: 2.46148e+07AMT29-48 — Archaea: 6.34158e+06AMT29-49 — Archaea: 1.38477e+07AMT29-50 — Archaea: 1.32996e+07AMT29-51 — Archaea: 2.08916e+07AMT29-52 — Archaea: 1.50114e+07AMT29-53 — Archaea: 7.68609e+07AMT29-54 — Archaea: 5.20099e+06AMT29-55 — Archaea: 9.47269e+07AMT29-02 — Bacteria: 2.5177e+09AMT29-03 — Bacteria: 2.15395e+09AMT29-04 — Bacteria: 1.14897e+09AMT29-05 — Bacteria: 8.60369e+08AMT29-06 — Bacteria: 1.07901e+09AMT29-07 — Bacteria: 9.97401e+08AMT29-08 — Bacteria: 2.42337e+08AMT29-09 — Bacteria: 6.10789e+08AMT29-10 — Bacteria: 5.45926e+08AMT29-11 — Bacteria: 1.06962e+09AMT29-12 — Bacteria: 7.9697e+08AMT29-13 — Bacteria: 1.0261e+09AMT29-14 — Bacteria: 1.33198e+09AMT29-15 — Bacteria: 1.16529e+09AMT29-16 — Bacteria: 1.16231e+09AMT29-17 — Bacteria: 7.6641e+08AMT29-18 — Bacteria: 1.18979e+09AMT29-19 — Bacteria: 1.2894e+09AMT29-20 — Bacteria: 7.30126e+08AMT29-21 — Bacteria: 8.81085e+08AMT29-22 — Bacteria: 2.07199e+09AMT29-23 — Bacteria: 1.41131e+09AMT29-24 — Bacteria: 1.43461e+09AMT29-25 — Bacteria: 1.81233e+09AMT29-26 — Bacteria: 7.12887e+09AMT29-27 — Bacteria: 3.8629e+09AMT29-28 — Bacteria: 3.15087e+09AMT29-29 — Bacteria: 1.45402e+10AMT29-30 — Bacteria: 4.44488e+09AMT29-31 — Bacteria: 4.83711e+09AMT29-32 — Bacteria: 3.04811e+09AMT29-33 — Bacteria: 3.59736e+09AMT29-34 — Bacteria: 5.27385e+09AMT29-35 — Bacteria: 1.79026e+08AMT29-37 — Bacteria: 3.24399e+09AMT29-38 — Bacteria: 5.24733e+09AMT29-39 — Bacteria: 2.39533e+09AMT29-40 — Bacteria: 1.72333e+09AMT29-41 — Bacteria: 2.38249e+11AMT29-42 — Bacteria: 1.06918e+09AMT29-43 — Bacteria: 8.26185e+08AMT29-44 — Bacteria: 3.32011e+08AMT29-45 — Bacteria: 1.38205e+09AMT29-46 — Bacteria: 1.02149e+09AMT29-47 — Bacteria: 1.55153e+09AMT29-48 — Bacteria: 5.75505e+08AMT29-49 — Bacteria: 7.84954e+08AMT29-50 — Bacteria: 7.52653e+08AMT29-51 — Bacteria: 2.01948e+09AMT29-52 — Bacteria: 9.41264e+08AMT29-53 — Bacteria: 2.89595e+09AMT29-54 — Bacteria: 4.39979e+08AMT29-55 — Bacteria: 9.24389e+08AMT29-02 — Eukaryota: 5.29985e+08AMT29-03 — Eukaryota: 5.64044e+08AMT29-04 — Eukaryota: 2.76974e+08AMT29-05 — Eukaryota: 2.78864e+08AMT29-06 — Eukaryota: 2.28313e+08AMT29-07 — Eukaryota: 1.76153e+08AMT29-08 — Eukaryota: 6.37361e+07AMT29-09 — Eukaryota: 9.31309e+07AMT29-10 — Eukaryota: 6.75453e+07AMT29-11 — Eukaryota: 2.10214e+08AMT29-12 — Eukaryota: 1.41555e+08AMT29-13 — Eukaryota: 1.9084e+08AMT29-14 — Eukaryota: 2.13918e+08AMT29-15 — Eukaryota: 1.52229e+08AMT29-16 — Eukaryota: 1.86688e+08AMT29-17 — Eukaryota: 8.26833e+07AMT29-18 — Eukaryota: 2.20648e+08AMT29-19 — Eukaryota: 9.88994e+07AMT29-20 — Eukaryota: 1.05587e+08AMT29-21 — Eukaryota: 9.05079e+07AMT29-22 — Eukaryota: 1.88083e+08AMT29-23 — Eukaryota: 1.54798e+08AMT29-24 — Eukaryota: 7.94719e+08AMT29-25 — Eukaryota: 1.96715e+08AMT29-26 — Eukaryota: 6.51637e+08AMT29-27 — Eukaryota: 3.46324e+08AMT29-28 — Eukaryota: 3.39031e+08AMT29-29 — Eukaryota: 1.32121e+09AMT29-30 — Eukaryota: 2.83088e+08AMT29-31 — Eukaryota: 2.52584e+08AMT29-32 — Eukaryota: 4.39013e+08AMT29-33 — Eukaryota: 2.44933e+08AMT29-34 — Eukaryota: 6.11882e+08AMT29-35 — Eukaryota: 1.37944e+07AMT29-37 — Eukaryota: 2.63654e+08AMT29-38 — Eukaryota: 7.59199e+08AMT29-39 — Eukaryota: 4.1378e+08AMT29-40 — Eukaryota: 2.12784e+08AMT29-41 — Eukaryota: 4.86638e+10AMT29-42 — Eukaryota: 1.02662e+08AMT29-43 — Eukaryota: 8.41159e+07AMT29-44 — Eukaryota: 9.33856e+07AMT29-45 — Eukaryota: 2.23362e+08AMT29-46 — Eukaryota: 1.48398e+08AMT29-47 — Eukaryota: 2.85445e+08AMT29-48 — Eukaryota: 1.77632e+08AMT29-49 — Eukaryota: 1.9553e+08AMT29-50 — Eukaryota: 1.48273e+08AMT29-51 — Eukaryota: 2.84289e+08AMT29-52 — Eukaryota: 1.67309e+08AMT29-53 — Eukaryota: 6.92789e+08AMT29-54 — Eukaryota: 1.68967e+08AMT29-55 — Eukaryota: 1.26108e+09AMT29-30 — Eukaryota:nucl: 391221AMT29-54 — Eukaryota:nucl: 123879AMT29-02AMT29-03AMT29-04AMT29-05AMT29-06AMT29-07AMT29-08AMT29-09AMT29-10AMT29-11AMT29-12AMT29-13AMT29-14AMT29-15AMT29-16AMT29-17AMT29-18AMT29-19AMT29-20AMT29-21AMT29-22AMT29-23AMT29-24AMT29-25AMT29-26AMT29-27AMT29-28AMT29-29AMT29-30AMT29-31AMT29-32AMT29-33AMT29-34AMT29-35AMT29-36AMT29-37AMT29-38AMT29-39AMT29-40AMT29-41AMT29-42AMT29-43AMT29-44AMT29-45AMT29-46AMT29-47AMT29-48AMT29-49AMT29-50AMT29-51AMT29-52AMT29-53AMT29-54AMT29-55

ArchaeaBacteriaEukaryotaEukaryota:nucl

DR

###### Domain copies per unit — DR (log10 scale)

30,3221,728,83598,569,6685,619,958,586320,422,449,017

AMT29-02 — Archaea: 3.09425e+08AMT29-03 — Archaea: 2.2666e+08AMT29-04 — Archaea: 3.96541e+07AMT29-05 — Archaea: 1.02642e+08AMT29-06 — Archaea: 1.10242e+08AMT29-07 — Archaea: 8.28262e+07AMT29-08 — Archaea: 2.49261e+07AMT29-09 — Archaea: 2.14e+07AMT29-10 — Archaea: 8.4613e+06AMT29-11 — Archaea: 2.48041e+07AMT29-12 — Archaea: 1.53714e+07AMT29-13 — Archaea: 1.44644e+07AMT29-14 — Archaea: 8.22017e+06AMT29-15 — Archaea: 8.70087e+06AMT29-16 — Archaea: 1.53602e+07AMT29-17 — Archaea: 2.50244e+06AMT29-18 — Archaea: 2.15498e+07AMT29-19 — Archaea: 1.64569e+07AMT29-20 — Archaea: 1.63741e+07AMT29-21 — Archaea: 1.66929e+07AMT29-22 — Archaea: 5.84401e+07AMT29-23 — Archaea: 3.28705e+07AMT29-24 — Archaea: 7.15212e+07AMT29-25 — Archaea: 4.85247e+07AMT29-26 — Archaea: 3.06991e+08AMT29-27 — Archaea: 2.64639e+08AMT29-28 — Archaea: 1.93711e+08AMT29-29 — Archaea: 2.9707e+08AMT29-30 — Archaea: 2.34751e+08AMT29-31 — Archaea: 3.17374e+08AMT29-32 — Archaea: 2.0935e+08AMT29-33 — Archaea: 3.63441e+08AMT29-34 — Archaea: 1.48069e+08AMT29-35 — Archaea: 4.53918e+06AMT29-36 — Archaea: 1.02622e+09AMT29-37 — Archaea: 6.06101e+07AMT29-38 — Archaea: 3.32487e+08AMT29-39 — Archaea: 3.41452e+07AMT29-40 — Archaea: 2.06234e+07AMT29-41 — Archaea: 2.90042e+09AMT29-42 — Archaea: 1.95613e+07AMT29-43 — Archaea: 9.60468e+06AMT29-44 — Archaea: 2.87193e+06AMT29-45 — Archaea: 2.15948e+07AMT29-46 — Archaea: 1.98202e+07AMT29-47 — Archaea: 2.38748e+07AMT29-48 — Archaea: 8.72284e+06AMT29-49 — Archaea: 1.47108e+07AMT29-50 — Archaea: 1.78586e+07AMT29-51 — Archaea: 1.49563e+07AMT29-52 — Archaea: 2.15232e+07AMT29-53 — Archaea: 8.63897e+07AMT29-54 — Archaea: 9.61271e+06AMT29-55 — Archaea: 1.18704e+08AMT29-02 — Bacteria: 4.63956e+09AMT29-03 — Bacteria: 4.7527e+09AMT29-04 — Bacteria: 2.19836e+09AMT29-05 — Bacteria: 1.21661e+09AMT29-06 — Bacteria: 2.4186e+09AMT29-07 — Bacteria: 2.07864e+09AMT29-08 — Bacteria: 5.26253e+08AMT29-09 — Bacteria: 1.08279e+09AMT29-10 — Bacteria: 6.23749e+08AMT29-11 — Bacteria: 1.43114e+09AMT29-12 — Bacteria: 9.94893e+08AMT29-13 — Bacteria: 1.11186e+09AMT29-14 — Bacteria: 1.50578e+09AMT29-15 — Bacteria: 1.07825e+09AMT29-16 — Bacteria: 1.16001e+09AMT29-17 — Bacteria: 7.85365e+08AMT29-18 — Bacteria: 1.87637e+09AMT29-19 — Bacteria: 1.98095e+09AMT29-20 — Bacteria: 9.51518e+08AMT29-21 — Bacteria: 1.00669e+09AMT29-22 — Bacteria: 3.01468e+09AMT29-23 — Bacteria: 2.20196e+09AMT29-24 — Bacteria: 1.91231e+09AMT29-25 — Bacteria: 2.19377e+09AMT29-26 — Bacteria: 2.21082e+10AMT29-27 — Bacteria: 6.70209e+09AMT29-28 — Bacteria: 1.08001e+10AMT29-29 — Bacteria: 1.38441e+10AMT29-30 — Bacteria: 1.03384e+10AMT29-31 — Bacteria: 1.21911e+10AMT29-32 — Bacteria: 1.34662e+10AMT29-33 — Bacteria: 8.64554e+09AMT29-34 — Bacteria: 6.11559e+09AMT29-35 — Bacteria: 3.16561e+08AMT29-36 — Bacteria: 7.99504e+10AMT29-37 — Bacteria: 4.35206e+09AMT29-38 — Bacteria: 1.55504e+10AMT29-39 — Bacteria: 2.56023e+09AMT29-40 — Bacteria: 1.67863e+09AMT29-41 — Bacteria: 1.63327e+11AMT29-42 — Bacteria: 1.26786e+09AMT29-43 — Bacteria: 1.2242e+09AMT29-44 — Bacteria: 4.70867e+08AMT29-45 — Bacteria: 1.28529e+09AMT29-46 — Bacteria: 1.19782e+09AMT29-47 — Bacteria: 1.50488e+09AMT29-48 — Bacteria: 7.91608e+08AMT29-49 — Bacteria: 8.33876e+08AMT29-50 — Bacteria: 1.01066e+09AMT29-51 — Bacteria: 1.44575e+09AMT29-52 — Bacteria: 1.34958e+09AMT29-53 — Bacteria: 3.25498e+09AMT29-54 — Bacteria: 8.1319e+08AMT29-55 — Bacteria: 1.15837e+09AMT29-02 — Eukaryota: 9.76644e+08AMT29-03 — Eukaryota: 1.24457e+09AMT29-04 — Eukaryota: 5.29944e+08AMT29-05 — Eukaryota: 3.94328e+08AMT29-06 — Eukaryota: 5.11761e+08AMT29-07 — Eukaryota: 3.67113e+08AMT29-08 — Eukaryota: 1.38408e+08AMT29-09 — Eukaryota: 1.65101e+08AMT29-10 — Eukaryota: 7.71741e+07AMT29-11 — Eukaryota: 2.81265e+08AMT29-12 — Eukaryota: 1.76709e+08AMT29-13 — Eukaryota: 2.06789e+08AMT29-14 — Eukaryota: 2.4183e+08AMT29-15 — Eukaryota: 1.40858e+08AMT29-16 — Eukaryota: 1.86318e+08AMT29-17 — Eukaryota: 8.47282e+07AMT29-18 — Eukaryota: 3.47975e+08AMT29-19 — Eukaryota: 1.51942e+08AMT29-20 — Eukaryota: 1.37603e+08AMT29-21 — Eukaryota: 1.0341e+08AMT29-22 — Eukaryota: 2.73654e+08AMT29-23 — Eukaryota: 2.41521e+08AMT29-24 — Eukaryota: 1.05934e+09AMT29-25 — Eukaryota: 2.38117e+08AMT29-26 — Eukaryota: 2.02087e+09AMT29-27 — Eukaryota: 6.00867e+08AMT29-28 — Eukaryota: 1.16208e+09AMT29-29 — Eukaryota: 1.25796e+09AMT29-30 — Eukaryota: 6.58438e+08AMT29-31 — Eukaryota: 6.36597e+08AMT29-32 — Eukaryota: 1.9395e+09AMT29-33 — Eukaryota: 5.88648e+08AMT29-34 — Eukaryota: 7.09542e+08AMT29-35 — Eukaryota: 2.43919e+07AMT29-36 — Eukaryota: 2.96415e+10AMT29-37 — Eukaryota: 3.53713e+08AMT29-38 — Eukaryota: 2.24989e+09AMT29-39 — Eukaryota: 4.42265e+08AMT29-40 — Eukaryota: 2.07266e+08AMT29-41 — Eukaryota: 3.33606e+10AMT29-42 — Eukaryota: 1.21739e+08AMT29-43 — Eukaryota: 1.24639e+08AMT29-44 — Eukaryota: 1.32442e+08AMT29-45 — Eukaryota: 2.07724e+08AMT29-46 — Eukaryota: 1.74014e+08AMT29-47 — Eukaryota: 2.76863e+08AMT29-48 — Eukaryota: 2.44333e+08AMT29-49 — Eukaryota: 2.07716e+08AMT29-50 — Eukaryota: 1.991e+08AMT29-51 — Eukaryota: 2.03523e+08AMT29-52 — Eukaryota: 2.39886e+08AMT29-53 — Eukaryota: 7.78677e+08AMT29-54 — Eukaryota: 3.12292e+08AMT29-55 — Eukaryota: 1.58029e+09AMT29-30 — Eukaryota:nucl: 909946AMT29-54 — Eukaryota:nucl: 228959AMT29-02AMT29-03AMT29-04AMT29-05AMT29-06AMT29-07AMT29-08AMT29-09AMT29-10AMT29-11AMT29-12AMT29-13AMT29-14AMT29-15AMT29-16AMT29-17AMT29-18AMT29-19AMT29-20AMT29-21AMT29-22AMT29-23AMT29-24AMT29-25AMT29-26AMT29-27AMT29-28AMT29-29AMT29-30AMT29-31AMT29-32AMT29-33AMT29-34AMT29-35AMT29-36AMT29-37AMT29-38AMT29-39AMT29-40AMT29-41AMT29-42AMT29-43AMT29-44AMT29-45AMT29-46AMT29-47AMT29-48AMT29-49AMT29-50AMT29-51AMT29-52AMT29-53AMT29-54AMT29-55

ArchaeaBacteriaEukaryotaEukaryota:nucl

TT

###### Domain copies per unit — TT (log10 scale)

8,330582,26840,701,0652,845,042,129198,871,077,053

AMT29-02 — Archaea: 6.37694e+07AMT29-03 — Archaea: 3.94982e+07AMT29-04 — Archaea: 8.3892e+06AMT29-05 — Archaea: 2.44179e+07AMT29-06 — Archaea: 2.01248e+07AMT29-07 — Archaea: 1.48994e+07AMT29-08 — Archaea: 4.65862e+06AMT29-09 — Archaea: 4.29102e+06AMT29-10 — Archaea: 3.75404e+06AMT29-11 — Archaea: 7.51011e+06AMT29-12 — Archaea: 5.27449e+06AMT29-13 — Archaea: 6.51043e+06AMT29-14 — Archaea: 2.83928e+06AMT29-15 — Archaea: 3.71542e+06AMT29-16 — Archaea: 6.69036e+06AMT29-17 — Archaea: 1.13333e+06AMT29-18 — Archaea: 5.66361e+06AMT29-19 — Archaea: 3.56419e+06AMT29-20 — Archaea: 6.0726e+06AMT29-21 — Archaea: 6.05197e+06AMT29-22 — Archaea: 1.49883e+07AMT29-23 — Archaea: 6.25073e+06AMT29-24 — Archaea: 2.15911e+07AMT29-25 — Archaea: 1.3991e+07AMT29-26 — Archaea: 1.75332e+07AMT29-27 — Archaea: 3.71801e+07AMT29-28 — Archaea: 1.83778e+07AMT29-29 — Archaea: 2.19019e+07AMT29-30 — Archaea: 2.14862e+07AMT29-31 — Archaea: 2.44018e+07AMT29-32 — Archaea: 1.65942e+07AMT29-33 — Archaea: 4.42359e+07AMT29-34 — Archaea: 2.88258e+07AMT29-35 — Archaea: 1.42967e+06AMT29-36 — Archaea: 2.09324e+08AMT29-37 — Archaea: 1.16845e+07AMT29-38 — Archaea: 2.81846e+07AMT29-39 — Archaea: 9.14867e+06AMT29-40 — Archaea: 5.87419e+06AMT29-41 — Archaea: 1.74005e+09AMT29-42 — Archaea: 7.00377e+06AMT29-43 — Archaea: 3.52202e+06AMT29-44 — Archaea: 901239AMT29-45 — Archaea: 9.49411e+06AMT29-46 — Archaea: 7.68141e+06AMT29-47 — Archaea: 7.26304e+06AMT29-48 — Archaea: 2.22406e+06AMT29-49 — Archaea: 5.99259e+06AMT29-50 — Archaea: 7.21112e+06AMT29-51 — Archaea: 4.77243e+06AMT29-52 — Archaea: 5.63982e+06AMT29-53 — Archaea: 2.85941e+07AMT29-54 — Archaea: 2.92394e+06AMT29-55 — Archaea: 5.43911e+07AMT29-02 — Bacteria: 9.56169e+08AMT29-03 — Bacteria: 8.28212e+08AMT29-04 — Bacteria: 4.65085e+08AMT29-05 — Bacteria: 2.89422e+08AMT29-06 — Bacteria: 4.41517e+08AMT29-07 — Bacteria: 3.73922e+08AMT29-08 — Bacteria: 9.83554e+07AMT29-09 — Bacteria: 2.17116e+08AMT29-10 — Bacteria: 2.7674e+08AMT29-11 — Bacteria: 4.33315e+08AMT29-12 — Bacteria: 3.41385e+08AMT29-13 — Bacteria: 5.00446e+08AMT29-14 — Bacteria: 5.20101e+08AMT29-15 — Bacteria: 4.60431e+08AMT29-16 — Bacteria: 5.05259e+08AMT29-17 — Bacteria: 3.55684e+08AMT29-18 — Bacteria: 4.93138e+08AMT29-19 — Bacteria: 4.29028e+08AMT29-20 — Bacteria: 3.52885e+08AMT29-21 — Bacteria: 3.64972e+08AMT29-22 — Bacteria: 7.73183e+08AMT29-23 — Bacteria: 4.1873e+08AMT29-24 — Bacteria: 5.77296e+08AMT29-25 — Bacteria: 6.32524e+08AMT29-26 — Bacteria: 1.26267e+09AMT29-27 — Bacteria: 9.416e+08AMT29-28 — Bacteria: 1.02463e+09AMT29-29 — Bacteria: 1.02068e+09AMT29-30 — Bacteria: 9.46249e+08AMT29-31 — Bacteria: 9.37337e+08AMT29-32 — Bacteria: 1.0674e+09AMT29-33 — Bacteria: 1.05228e+09AMT29-34 — Bacteria: 1.19057e+09AMT29-35 — Bacteria: 9.97049e+07AMT29-36 — Bacteria: 1.6308e+10AMT29-37 — Bacteria: 8.39e+08AMT29-38 — Bacteria: 1.3182e+09AMT29-39 — Bacteria: 6.85974e+08AMT29-40 — Bacteria: 4.78127e+08AMT29-41 — Bacteria: 9.79846e+10AMT29-42 — Bacteria: 4.53949e+08AMT29-43 — Bacteria: 4.48911e+08AMT29-44 — Bacteria: 1.47762e+08AMT29-45 — Bacteria: 5.65073e+08AMT29-46 — Bacteria: 4.64219e+08AMT29-47 — Bacteria: 4.57805e+08AMT29-48 — Bacteria: 2.01836e+08AMT29-49 — Bacteria: 3.39688e+08AMT29-50 — Bacteria: 4.08093e+08AMT29-51 — Bacteria: 4.61326e+08AMT29-52 — Bacteria: 3.53636e+08AMT29-53 — Bacteria: 1.07736e+09AMT29-54 — Bacteria: 2.47352e+08AMT29-55 — Bacteria: 5.30774e+08AMT29-02 — Eukaryota: 2.01277e+08AMT29-03 — Eukaryota: 2.1688e+08AMT29-04 — Eukaryota: 1.12115e+08AMT29-05 — Eukaryota: 9.38079e+07AMT29-06 — Eukaryota: 9.34223e+07AMT29-07 — Eukaryota: 6.60391e+07AMT29-08 — Eukaryota: 2.58681e+07AMT29-09 — Eukaryota: 3.31051e+07AMT29-10 — Eukaryota: 3.424e+07AMT29-11 — Eukaryota: 8.51603e+07AMT29-12 — Eukaryota: 6.06354e+07AMT29-13 — Eukaryota: 9.30757e+07AMT29-14 — Eukaryota: 8.3529e+07AMT29-15 — Eukaryota: 6.01487e+07AMT29-16 — Eukaryota: 8.11536e+07AMT29-17 — Eukaryota: 3.83726e+07AMT29-18 — Eukaryota: 9.14532e+07AMT29-19 — Eukaryota: 3.29071e+07AMT29-20 — Eukaryota: 5.10323e+07AMT29-21 — Eukaryota: 3.74912e+07AMT29-22 — Eukaryota: 7.01849e+07AMT29-23 — Eukaryota: 4.59282e+07AMT29-24 — Eukaryota: 3.19799e+08AMT29-25 — Eukaryota: 6.86559e+07AMT29-26 — Eukaryota: 1.15418e+08AMT29-27 — Eukaryota: 8.4418e+07AMT29-28 — Eukaryota: 1.1025e+08AMT29-29 — Eukaryota: 9.2745e+07AMT29-30 — Eukaryota: 6.02653e+07AMT29-31 — Eukaryota: 4.89458e+07AMT29-32 — Eukaryota: 1.53735e+08AMT29-33 — Eukaryota: 7.16467e+07AMT29-34 — Eukaryota: 1.38132e+08AMT29-35 — Eukaryota: 7.68252e+06AMT29-36 — Eukaryota: 6.04614e+09AMT29-37 — Eukaryota: 6.81895e+07AMT29-38 — Eukaryota: 1.90721e+08AMT29-39 — Eukaryota: 1.18498e+08AMT29-40 — Eukaryota: 5.90357e+07AMT29-41 — Eukaryota: 2.0014e+10AMT29-42 — Eukaryota: 4.35879e+07AMT29-43 — Eukaryota: 4.57048e+07AMT29-44 — Eukaryota: 4.15615e+07AMT29-45 — Eukaryota: 9.13251e+07AMT29-46 — Eukaryota: 6.744e+07AMT29-47 — Eukaryota: 8.42254e+07AMT29-48 — Eukaryota: 6.22975e+07AMT29-49 — Eukaryota: 8.46153e+07AMT29-50 — Eukaryota: 8.03945e+07AMT29-51 — Eukaryota: 6.49424e+07AMT29-52 — Eukaryota: 6.28583e+07AMT29-53 — Eukaryota: 2.57734e+08AMT29-54 — Eukaryota: 9.49914e+07AMT29-55 — Eukaryota: 7.24101e+08AMT29-30 — Eukaryota:nucl: 83285.2AMT29-54 — Eukaryota:nucl: 69643.6AMT29-02AMT29-03AMT29-04AMT29-05AMT29-06AMT29-07AMT29-08AMT29-09AMT29-10AMT29-11AMT29-12AMT29-13AMT29-14AMT29-15AMT29-16AMT29-17AMT29-18AMT29-19AMT29-20AMT29-21AMT29-22AMT29-23AMT29-24AMT29-25AMT29-26AMT29-27AMT29-28AMT29-29AMT29-30AMT29-31AMT29-32AMT29-33AMT29-34AMT29-35AMT29-36AMT29-37AMT29-38AMT29-39AMT29-40AMT29-41AMT29-42AMT29-43AMT29-44AMT29-45AMT29-46AMT29-47AMT29-48AMT29-49AMT29-50AMT29-51AMT29-52AMT29-53AMT29-54AMT29-55

ArchaeaBacteriaEukaryotaEukaryota:nucl

mean BP DR TT

###### Domain copies per unit — mean BP DR TT (log10 scale)

13,540925,50563,259,2724,323,838,891295,539,011,947

AMT29-02 — Archaea: 1.20633e+08AMT29-03 — Archaea: 7.6018e+07AMT29-04 — Archaea: 1.55707e+07AMT29-05 — Archaea: 4.65314e+07AMT29-06 — Archaea: 3.79299e+07AMT29-07 — Archaea: 2.87489e+07AMT29-08 — Archaea: 8.77461e+06AMT29-09 — Archaea: 8.27326e+06AMT29-10 — Archaea: 5.7737e+06AMT29-11 — Archaea: 1.31919e+07AMT29-12 — Archaea: 8.93229e+06AMT29-13 — Archaea: 1.0079e+07AMT29-14 — Archaea: 4.90695e+06AMT29-15 — Archaea: 6.11714e+06AMT29-16 — Archaea: 1.07317e+07AMT29-17 — Archaea: 1.77362e+06AMT29-18 — Archaea: 1.01299e+07AMT29-19 — Archaea: 6.9015e+06AMT29-20 — Archaea: 9.82523e+06AMT29-21 — Archaea: 1.02184e+07AMT29-22 — Archaea: 2.7592e+07AMT29-23 — Archaea: 1.26119e+07AMT29-24 — Archaea: 3.80061e+07AMT29-25 — Archaea: 2.56349e+07AMT29-26 — Archaea: 4.26173e+07AMT29-27 — Archaea: 8.05782e+07AMT29-28 — Archaea: 3.88247e+07AMT29-29 — Archaea: 5.74389e+07AMT29-30 — Archaea: 4.94159e+07AMT29-31 — Archaea: 5.76118e+07AMT29-32 — Archaea: 3.48264e+07AMT29-33 — Archaea: 9.38374e+07AMT29-34 — Archaea: 6.08812e+07AMT29-35 — Archaea: 2.29128e+06AMT29-36 — Archaea: 5.21581e+08AMT29-37 — Archaea: 2.41513e+07AMT29-38 — Archaea: 6.32897e+07AMT29-39 — Archaea: 1.7658e+07AMT29-40 — Archaea: 1.12801e+07AMT29-41 — Archaea: 2.59554e+09AMT29-42 — Archaea: 1.17868e+07AMT29-43 — Archaea: 5.53182e+06AMT29-44 — Archaea: 1.5372e+06AMT29-45 — Archaea: 1.54082e+07AMT29-46 — Archaea: 1.25104e+07AMT29-47 — Archaea: 1.36243e+07AMT29-48 — Archaea: 4.15536e+06AMT29-49 — Archaea: 9.76995e+06AMT29-50 — Archaea: 1.11169e+07AMT29-51 — Archaea: 9.25171e+06AMT29-52 — Archaea: 1.0331e+07AMT29-53 — Archaea: 5.03709e+07AMT29-54 — Archaea: 4.69995e+06AMT29-55 — Archaea: 8.02862e+07AMT29-02 — Bacteria: 1.80879e+09AMT29-03 — Bacteria: 1.59397e+09AMT29-04 — Bacteria: 8.63216e+08AMT29-05 — Bacteria: 5.51531e+08AMT29-06 — Bacteria: 8.32143e+08AMT29-07 — Bacteria: 7.21493e+08AMT29-08 — Bacteria: 1.85255e+08AMT29-09 — Bacteria: 4.18609e+08AMT29-10 — Bacteria: 4.25625e+08AMT29-11 — Bacteria: 7.61142e+08AMT29-12 — Bacteria: 5.78131e+08AMT29-13 — Bacteria: 7.74758e+08AMT29-14 — Bacteria: 8.98857e+08AMT29-15 — Bacteria: 7.58062e+08AMT29-16 — Bacteria: 8.10461e+08AMT29-17 — Bacteria: 5.56631e+08AMT29-18 — Bacteria: 8.82026e+08AMT29-19 — Bacteria: 8.30746e+08AMT29-20 — Bacteria: 5.70954e+08AMT29-21 — Bacteria: 6.16237e+08AMT29-22 — Bacteria: 1.42336e+09AMT29-23 — Bacteria: 8.44862e+08AMT29-24 — Bacteria: 1.01619e+09AMT29-25 — Bacteria: 1.15894e+09AMT29-26 — Bacteria: 3.06912e+09AMT29-27 — Bacteria: 2.04067e+09AMT29-28 — Bacteria: 2.16462e+09AMT29-29 — Bacteria: 2.67678e+09AMT29-30 — Bacteria: 2.17627e+09AMT29-31 — Bacteria: 2.21302e+09AMT29-32 — Bacteria: 2.24016e+09AMT29-33 — Bacteria: 2.2322e+09AMT29-34 — Bacteria: 2.51453e+09AMT29-35 — Bacteria: 1.59793e+08AMT29-36 — Bacteria: 4.06353e+10AMT29-37 — Bacteria: 1.73417e+09AMT29-38 — Bacteria: 2.96006e+09AMT29-39 — Bacteria: 1.32401e+09AMT29-40 — Bacteria: 9.18136e+08AMT29-41 — Bacteria: 1.46158e+11AMT29-42 — Bacteria: 7.63958e+08AMT29-43 — Bacteria: 7.05077e+08AMT29-44 — Bacteria: 2.52031e+08AMT29-45 — Bacteria: 9.17072e+08AMT29-46 — Bacteria: 7.56054e+08AMT29-47 — Bacteria: 8.58771e+08AMT29-48 — Bacteria: 3.77104e+08AMT29-49 — Bacteria: 5.53806e+08AMT29-50 — Bacteria: 6.29127e+08AMT29-51 — Bacteria: 8.94315e+08AMT29-52 — Bacteria: 6.47788e+08AMT29-53 — Bacteria: 1.89787e+09AMT29-54 — Bacteria: 3.97594e+08AMT29-55 — Bacteria: 7.8347e+08AMT29-02 — Eukaryota: 3.80757e+08AMT29-03 — Eukaryota: 4.17406e+08AMT29-04 — Eukaryota: 2.08089e+08AMT29-05 — Eukaryota: 1.78763e+08AMT29-06 — Eukaryota: 1.76076e+08AMT29-07 — Eukaryota: 1.27424e+08AMT29-08 — Eukaryota: 4.87231e+07AMT29-09 — Eukaryota: 6.3828e+07AMT29-10 — Eukaryota: 5.26609e+07AMT29-11 — Eukaryota: 1.49589e+08AMT29-12 — Eukaryota: 1.02685e+08AMT29-13 — Eukaryota: 1.44094e+08AMT29-14 — Eukaryota: 1.44358e+08AMT29-15 — Eukaryota: 9.90299e+07AMT29-16 — Eukaryota: 1.30175e+08AMT29-17 — Eukaryota: 6.00515e+07AMT29-18 — Eukaryota: 1.63573e+08AMT29-19 — Eukaryota: 6.37195e+07AMT29-20 — Eukaryota: 8.25683e+07AMT29-21 — Eukaryota: 6.33019e+07AMT29-22 — Eukaryota: 1.29204e+08AMT29-23 — Eukaryota: 9.26682e+07AMT29-24 — Eukaryota: 5.62931e+08AMT29-25 — Eukaryota: 1.25794e+08AMT29-26 — Eukaryota: 2.80542e+08AMT29-27 — Eukaryota: 1.82954e+08AMT29-28 — Eukaryota: 2.32912e+08AMT29-29 — Eukaryota: 2.43229e+08AMT29-30 — Eukaryota: 1.38603e+08AMT29-31 — Eukaryota: 1.15559e+08AMT29-32 — Eukaryota: 3.22646e+08AMT29-33 — Eukaryota: 1.51984e+08AMT29-34 — Eukaryota: 2.9174e+08AMT29-35 — Eukaryota: 1.23125e+07AMT29-36 — Eukaryota: 1.50654e+10AMT29-37 — Eukaryota: 1.40944e+08AMT29-38 — Eukaryota: 4.28271e+08AMT29-39 — Eukaryota: 2.28714e+08AMT29-40 — Eukaryota: 1.13365e+08AMT29-41 — Eukaryota: 2.98538e+10AMT29-42 — Eukaryota: 7.33547e+07AMT29-43 — Eukaryota: 7.17856e+07AMT29-44 — Eukaryota: 7.08893e+07AMT29-45 — Eukaryota: 1.48214e+08AMT29-46 — Eukaryota: 1.09837e+08AMT29-47 — Eukaryota: 1.57994e+08AMT29-48 — Eukaryota: 1.16394e+08AMT29-49 — Eukaryota: 1.37952e+08AMT29-50 — Eukaryota: 1.23938e+08AMT29-51 — Eukaryota: 1.25896e+08AMT29-52 — Eukaryota: 1.15144e+08AMT29-53 — Eukaryota: 4.5402e+08AMT29-54 — Eukaryota: 1.52689e+08AMT29-55 — Eukaryota: 1.06884e+09AMT29-30 — Eukaryota:nucl: 191546AMT29-54 — Eukaryota:nucl: 111945AMT29-02AMT29-03AMT29-04AMT29-05AMT29-06AMT29-07AMT29-08AMT29-09AMT29-10AMT29-11AMT29-12AMT29-13AMT29-14AMT29-15AMT29-16AMT29-17AMT29-18AMT29-19AMT29-20AMT29-21AMT29-22AMT29-23AMT29-24AMT29-25AMT29-26AMT29-27AMT29-28AMT29-29AMT29-30AMT29-31AMT29-32AMT29-33AMT29-34AMT29-35AMT29-36AMT29-37AMT29-38AMT29-39AMT29-40AMT29-41AMT29-42AMT29-43AMT29-44AMT29-45AMT29-46AMT29-47AMT29-48AMT29-49AMT29-50AMT29-51AMT29-52AMT29-53AMT29-54AMT29-55

ArchaeaBacteriaEukaryotaEukaryota:nucl

median BP DR TT

###### Domain copies per unit — median BP DR TT (log10 scale)

14,9621,025,66970,311,3144,819,956,051330,415,903,745

AMT29-02 — Archaea: 1.67912e+08AMT29-03 — Archaea: 1.02724e+08AMT29-04 — Archaea: 2.07251e+07AMT29-05 — Archaea: 7.25875e+07AMT29-06 — Archaea: 4.91825e+07AMT29-07 — Archaea: 3.97428e+07AMT29-08 — Archaea: 1.14783e+07AMT29-09 — Archaea: 1.20714e+07AMT29-10 — Archaea: 7.4056e+06AMT29-11 — Archaea: 1.85384e+07AMT29-12 — Archaea: 1.23134e+07AMT29-13 — Archaea: 1.33488e+07AMT29-14 — Archaea: 7.27143e+06AMT29-15 — Archaea: 8.70087e+06AMT29-16 — Archaea: 1.53602e+07AMT29-17 — Archaea: 2.44204e+06AMT29-18 — Archaea: 1.36645e+07AMT29-19 — Archaea: 1.07118e+07AMT29-20 — Archaea: 1.25643e+07AMT29-21 — Archaea: 1.46101e+07AMT29-22 — Archaea: 4.01658e+07AMT29-23 — Archaea: 2.10677e+07AMT29-24 — Archaea: 5.36552e+07AMT29-25 — Archaea: 4.00875e+07AMT29-26 — Archaea: 9.89905e+07AMT29-27 — Archaea: 1.52531e+08AMT29-28 — Archaea: 5.65141e+07AMT29-29 — Archaea: 2.9707e+08AMT29-30 — Archaea: 1.00929e+08AMT29-31 — Archaea: 1.25925e+08AMT29-32 — Archaea: 4.73871e+07AMT29-33 — Archaea: 1.51226e+08AMT29-34 — Archaea: 1.27689e+08AMT29-35 — Archaea: 2.56707e+06AMT29-36 — Archaea: 1.02622e+09AMT29-37 — Archaea: 4.51782e+07AMT29-38 — Archaea: 1.12194e+08AMT29-39 — Archaea: 3.1946e+07AMT29-40 — Archaea: 2.06234e+07AMT29-41 — Archaea: 2.90042e+09AMT29-42 — Archaea: 1.64958e+07AMT29-43 — Archaea: 6.48199e+06AMT29-44 — Archaea: 2.02502e+06AMT29-45 — Archaea: 2.15948e+07AMT29-46 — Archaea: 1.69025e+07AMT29-47 — Archaea: 2.38748e+07AMT29-48 — Archaea: 6.34158e+06AMT29-49 — Archaea: 1.38477e+07AMT29-50 — Archaea: 1.32996e+07AMT29-51 — Archaea: 1.49563e+07AMT29-52 — Archaea: 1.50114e+07AMT29-53 — Archaea: 7.68609e+07AMT29-54 — Archaea: 5.20099e+06AMT29-55 — Archaea: 9.47269e+07AMT29-02 — Bacteria: 2.5177e+09AMT29-03 — Bacteria: 2.15395e+09AMT29-04 — Bacteria: 1.14897e+09AMT29-05 — Bacteria: 8.60369e+08AMT29-06 — Bacteria: 1.07901e+09AMT29-07 — Bacteria: 9.97401e+08AMT29-08 — Bacteria: 2.42337e+08AMT29-09 — Bacteria: 6.10789e+08AMT29-10 — Bacteria: 5.45926e+08AMT29-11 — Bacteria: 1.06962e+09AMT29-12 — Bacteria: 7.9697e+08AMT29-13 — Bacteria: 1.0261e+09AMT29-14 — Bacteria: 1.33198e+09AMT29-15 — Bacteria: 1.07825e+09AMT29-16 — Bacteria: 1.16001e+09AMT29-17 — Bacteria: 7.6641e+08AMT29-18 — Bacteria: 1.18979e+09AMT29-19 — Bacteria: 1.2894e+09AMT29-20 — Bacteria: 7.30126e+08AMT29-21 — Bacteria: 8.81085e+08AMT29-22 — Bacteria: 2.07199e+09AMT29-23 — Bacteria: 1.41131e+09AMT29-24 — Bacteria: 1.43461e+09AMT29-25 — Bacteria: 1.81233e+09AMT29-26 — Bacteria: 7.12887e+09AMT29-27 — Bacteria: 3.8629e+09AMT29-28 — Bacteria: 3.15087e+09AMT29-29 — Bacteria: 1.38441e+10AMT29-30 — Bacteria: 4.44488e+09AMT29-31 — Bacteria: 4.83711e+09AMT29-32 — Bacteria: 3.04811e+09AMT29-33 — Bacteria: 3.59736e+09AMT29-34 — Bacteria: 5.27385e+09AMT29-35 — Bacteria: 1.79026e+08AMT29-36 — Bacteria: 7.99504e+10AMT29-37 — Bacteria: 3.24399e+09AMT29-38 — Bacteria: 5.24733e+09AMT29-39 — Bacteria: 2.39533e+09AMT29-40 — Bacteria: 1.67863e+09AMT29-41 — Bacteria: 1.63327e+11AMT29-42 — Bacteria: 1.06918e+09AMT29-43 — Bacteria: 8.26185e+08AMT29-44 — Bacteria: 3.32011e+08AMT29-45 — Bacteria: 1.28529e+09AMT29-46 — Bacteria: 1.02149e+09AMT29-47 — Bacteria: 1.50488e+09AMT29-48 — Bacteria: 5.75505e+08AMT29-49 — Bacteria: 7.84954e+08AMT29-50 — Bacteria: 7.52653e+08AMT29-51 — Bacteria: 1.44575e+09AMT29-52 — Bacteria: 9.41264e+08AMT29-53 — Bacteria: 2.89595e+09AMT29-54 — Bacteria: 4.39979e+08AMT29-55 — Bacteria: 9.24389e+08AMT29-02 — Eukaryota: 5.29985e+08AMT29-03 — Eukaryota: 5.64044e+08AMT29-04 — Eukaryota: 2.76974e+08AMT29-05 — Eukaryota: 2.78864e+08AMT29-06 — Eukaryota: 2.28313e+08AMT29-07 — Eukaryota: 1.76153e+08AMT29-08 — Eukaryota: 6.37361e+07AMT29-09 — Eukaryota: 9.31309e+07AMT29-10 — Eukaryota: 6.75453e+07AMT29-11 — Eukaryota: 2.10214e+08AMT29-12 — Eukaryota: 1.41555e+08AMT29-13 — Eukaryota: 1.9084e+08AMT29-14 — Eukaryota: 2.13918e+08AMT29-15 — Eukaryota: 1.40858e+08AMT29-16 — Eukaryota: 1.86318e+08AMT29-17 — Eukaryota: 8.26833e+07AMT29-18 — Eukaryota: 2.20648e+08AMT29-19 — Eukaryota: 9.88994e+07AMT29-20 — Eukaryota: 1.05587e+08AMT29-21 — Eukaryota: 9.05079e+07AMT29-22 — Eukaryota: 1.88083e+08AMT29-23 — Eukaryota: 1.54798e+08AMT29-24 — Eukaryota: 7.94719e+08AMT29-25 — Eukaryota: 1.96715e+08AMT29-26 — Eukaryota: 6.51637e+08AMT29-27 — Eukaryota: 3.46324e+08AMT29-28 — Eukaryota: 3.39031e+08AMT29-29 — Eukaryota: 1.25796e+09AMT29-30 — Eukaryota: 2.83088e+08AMT29-31 — Eukaryota: 2.52584e+08AMT29-32 — Eukaryota: 4.39013e+08AMT29-33 — Eukaryota: 2.44933e+08AMT29-34 — Eukaryota: 6.11882e+08AMT29-35 — Eukaryota: 1.37944e+07AMT29-36 — Eukaryota: 2.96415e+10AMT29-37 — Eukaryota: 2.63654e+08AMT29-38 — Eukaryota: 7.59199e+08AMT29-39 — Eukaryota: 4.1378e+08AMT29-40 — Eukaryota: 2.07266e+08AMT29-41 — Eukaryota: 3.33606e+10AMT29-42 — Eukaryota: 1.02662e+08AMT29-43 — Eukaryota: 8.41159e+07AMT29-44 — Eukaryota: 9.33856e+07AMT29-45 — Eukaryota: 2.07724e+08AMT29-46 — Eukaryota: 1.48398e+08AMT29-47 — Eukaryota: 2.76863e+08AMT29-48 — Eukaryota: 1.77632e+08AMT29-49 — Eukaryota: 1.9553e+08AMT29-50 — Eukaryota: 1.48273e+08AMT29-51 — Eukaryota: 2.03523e+08AMT29-52 — Eukaryota: 1.67309e+08AMT29-53 — Eukaryota: 6.92789e+08AMT29-54 — Eukaryota: 1.68967e+08AMT29-55 — Eukaryota: 1.26108e+09AMT29-30 — Eukaryota:nucl: 391221AMT29-54 — Eukaryota:nucl: 123879AMT29-02AMT29-03AMT29-04AMT29-05AMT29-06AMT29-07AMT29-08AMT29-09AMT29-10AMT29-11AMT29-12AMT29-13AMT29-14AMT29-15AMT29-16AMT29-17AMT29-18AMT29-19AMT29-20AMT29-21AMT29-22AMT29-23AMT29-24AMT29-25AMT29-26AMT29-27AMT29-28AMT29-29AMT29-30AMT29-31AMT29-32AMT29-33AMT29-34AMT29-35AMT29-36AMT29-37AMT29-38AMT29-39AMT29-40AMT29-41AMT29-42AMT29-43AMT29-44AMT29-45AMT29-46AMT29-47AMT29-48AMT29-49AMT29-50AMT29-51AMT29-52AMT29-53AMT29-54AMT29-55

ArchaeaBacteriaEukaryotaEukaryota:nucl

mean BP and DR

###### Domain copies per unit — mean BP and DR (log10 scale)

19,6811,313,35487,644,3465,848,789,043390,308,501,806

AMT29-02 — Archaea: 2.17692e+08AMT29-03 — Archaea: 1.41376e+08AMT29-04 — Archaea: 2.72224e+07AMT29-05 — Archaea: 8.50375e+07AMT29-06 — Archaea: 6.80194e+07AMT29-07 — Archaea: 5.37125e+07AMT29-08 — Archaea: 1.57184e+07AMT29-09 — Archaea: 1.54358e+07AMT29-10 — Archaea: 7.89833e+06AMT29-11 — Archaea: 2.12183e+07AMT29-12 — Archaea: 1.36735e+07AMT29-13 — Archaea: 1.38842e+07AMT29-14 — Archaea: 7.71675e+06AMT29-15 — Archaea: 9.03844e+06AMT29-16 — Archaea: 1.53755e+07AMT29-17 — Archaea: 2.47187e+06AMT29-18 — Archaea: 1.67243e+07AMT29-19 — Archaea: 1.2977e+07AMT29-20 — Archaea: 1.42185e+07AMT29-21 — Archaea: 1.55822e+07AMT29-22 — Archaea: 4.76096e+07AMT29-23 — Archaea: 2.56778e+07AMT29-24 — Archaea: 6.13132e+07AMT29-25 — Archaea: 4.39044e+07AMT29-26 — Archaea: 1.49707e+08AMT29-27 — Archaea: 1.93521e+08AMT29-28 — Archaea: 8.75004e+07AMT29-29 — Archaea: 3.04356e+08AMT29-30 — Archaea: 1.41165e+08AMT29-31 — Archaea: 1.80309e+08AMT29-32 — Archaea: 7.72813e+07AMT29-33 — Archaea: 2.13582e+08AMT29-34 — Archaea: 1.37126e+08AMT29-35 — Archaea: 3.27948e+06AMT29-36 — Archaea: 2.05244e+09AMT29-37 — Archaea: 5.17686e+07AMT29-38 — Archaea: 1.67774e+08AMT29-39 — Archaea: 3.3009e+07AMT29-40 — Archaea: 2.08943e+07AMT29-41 — Archaea: 3.44155e+09AMT29-42 — Archaea: 1.78983e+07AMT29-43 — Archaea: 7.74025e+06AMT29-44 — Archaea: 2.37524e+06AMT29-45 — Archaea: 2.23782e+07AMT29-46 — Archaea: 1.82455e+07AMT29-47 — Archaea: 2.42392e+07AMT29-48 — Archaea: 7.344e+06AMT29-49 — Archaea: 1.42662e+07AMT29-50 — Archaea: 1.52456e+07AMT29-51 — Archaea: 1.74326e+07AMT29-52 — Archaea: 1.7687e+07AMT29-53 — Archaea: 8.13472e+07AMT29-54 — Archaea: 6.74991e+06AMT29-55 — Archaea: 1.05369e+08AMT29-02 — Bacteria: 3.26411e+09AMT29-03 — Bacteria: 2.96441e+09AMT29-04 — Bacteria: 1.50917e+09AMT29-05 — Bacteria: 1.00794e+09AMT29-06 — Bacteria: 1.49228e+09AMT29-07 — Bacteria: 1.34799e+09AMT29-08 — Bacteria: 3.31856e+08AMT29-09 — Bacteria: 7.81017e+08AMT29-10 — Bacteria: 5.82249e+08AMT29-11 — Bacteria: 1.22425e+09AMT29-12 — Bacteria: 8.85001e+08AMT29-13 — Bacteria: 1.06726e+09AMT29-14 — Bacteria: 1.41356e+09AMT29-15 — Bacteria: 1.12008e+09AMT29-16 — Bacteria: 1.16116e+09AMT29-17 — Bacteria: 7.75771e+08AMT29-18 — Bacteria: 1.45621e+09AMT29-19 — Bacteria: 1.56206e+09AMT29-20 — Bacteria: 8.26249e+08AMT29-21 — Bacteria: 9.39707e+08AMT29-22 — Bacteria: 2.45598e+09AMT29-23 — Bacteria: 1.72013e+09AMT29-24 — Bacteria: 1.63937e+09AMT29-25 — Bacteria: 1.98489e+09AMT29-26 — Bacteria: 1.07813e+10AMT29-27 — Bacteria: 4.901e+09AMT29-28 — Bacteria: 4.87848e+09AMT29-29 — Bacteria: 1.41837e+10AMT29-30 — Bacteria: 6.21688e+09AMT29-31 — Bacteria: 6.92612e+09AMT29-32 — Bacteria: 4.97101e+09AMT29-33 — Bacteria: 5.08068e+09AMT29-34 — Bacteria: 5.66362e+09AMT29-35 — Bacteria: 2.28709e+08AMT29-36 — Bacteria: 1.59901e+11AMT29-37 — Bacteria: 3.71721e+09AMT29-38 — Bacteria: 7.84683e+09AMT29-39 — Bacteria: 2.47504e+09AMT29-40 — Bacteria: 1.70069e+09AMT29-41 — Bacteria: 1.93799e+11AMT29-42 — Bacteria: 1.16007e+09AMT29-43 — Bacteria: 9.86561e+08AMT29-44 — Bacteria: 3.89432e+08AMT29-45 — Bacteria: 1.33191e+09AMT29-46 — Bacteria: 1.10265e+09AMT29-47 — Bacteria: 1.52785e+09AMT29-48 — Bacteria: 6.66477e+08AMT29-49 — Bacteria: 8.08676e+08AMT29-50 — Bacteria: 8.6278e+08AMT29-51 — Bacteria: 1.68512e+09AMT29-52 — Bacteria: 1.10903e+09AMT29-53 — Bacteria: 3.06499e+09AMT29-54 — Bacteria: 5.71011e+08AMT29-55 — Bacteria: 1.02824e+09AMT29-02 — Eukaryota: 6.87106e+08AMT29-03 — Eukaryota: 7.76276e+08AMT29-04 — Eukaryota: 3.63805e+08AMT29-05 — Eukaryota: 3.26694e+08AMT29-06 — Eukaryota: 3.15757e+08AMT29-07 — Eukaryota: 2.38071e+08AMT29-08 — Eukaryota: 8.72802e+07AMT29-09 — Eukaryota: 1.19087e+08AMT29-10 — Eukaryota: 7.20394e+07AMT29-11 — Eukaryota: 2.40604e+08AMT29-12 — Eukaryota: 1.5719e+08AMT29-13 — Eukaryota: 1.98494e+08AMT29-14 — Eukaryota: 2.27019e+08AMT29-15 — Eukaryota: 1.46323e+08AMT29-16 — Eukaryota: 1.86503e+08AMT29-17 — Eukaryota: 8.36932e+07AMT29-18 — Eukaryota: 2.70056e+08AMT29-19 — Eukaryota: 1.19812e+08AMT29-20 — Eukaryota: 1.19488e+08AMT29-21 — Eukaryota: 9.65298e+07AMT29-22 — Eukaryota: 2.22939e+08AMT29-23 — Eukaryota: 1.88671e+08AMT29-24 — Eukaryota: 9.08147e+08AMT29-25 — Eukaryota: 2.15445e+08AMT29-26 — Eukaryota: 9.85496e+08AMT29-27 — Eukaryota: 4.39393e+08AMT29-28 — Eukaryota: 5.2492e+08AMT29-29 — Eukaryota: 1.28881e+09AMT29-30 — Eukaryota: 3.95944e+08AMT29-31 — Eukaryota: 3.61668e+08AMT29-32 — Eukaryota: 7.15965e+08AMT29-33 — Eukaryota: 3.45928e+08AMT29-34 — Eukaryota: 6.57103e+08AMT29-35 — Eukaryota: 1.76227e+07AMT29-36 — Eukaryota: 5.92829e+10AMT29-37 — Eukaryota: 3.02115e+08AMT29-38 — Eukaryota: 1.1353e+09AMT29-39 — Eukaryota: 4.27549e+08AMT29-40 — Eukaryota: 2.09989e+08AMT29-41 — Eukaryota: 3.95847e+10AMT29-42 — Eukaryota: 1.1139e+08AMT29-43 — Eukaryota: 1.00444e+08AMT29-44 — Eukaryota: 1.09536e+08AMT29-45 — Eukaryota: 2.15259e+08AMT29-46 — Eukaryota: 1.60188e+08AMT29-47 — Eukaryota: 2.81088e+08AMT29-48 — Eukaryota: 2.0571e+08AMT29-49 — Eukaryota: 2.01439e+08AMT29-50 — Eukaryota: 1.69968e+08AMT29-51 — Eukaryota: 2.3722e+08AMT29-52 — Eukaryota: 1.97129e+08AMT29-53 — Eukaryota: 7.33226e+08AMT29-54 — Eukaryota: 2.19287e+08AMT29-55 — Eukaryota: 1.40276e+09AMT29-30 — Eukaryota:nucl: 547186AMT29-54 — Eukaryota:nucl: 160772AMT29-02AMT29-03AMT29-04AMT29-05AMT29-06AMT29-07AMT29-08AMT29-09AMT29-10AMT29-11AMT29-12AMT29-13AMT29-14AMT29-15AMT29-16AMT29-17AMT29-18AMT29-19AMT29-20AMT29-21AMT29-22AMT29-23AMT29-24AMT29-25AMT29-26AMT29-27AMT29-28AMT29-29AMT29-30AMT29-31AMT29-32AMT29-33AMT29-34AMT29-35AMT29-36AMT29-37AMT29-38AMT29-39AMT29-40AMT29-41AMT29-42AMT29-43AMT29-44AMT29-45AMT29-46AMT29-47AMT29-48AMT29-49AMT29-50AMT29-51AMT29-52AMT29-53AMT29-54AMT29-55

ArchaeaBacteriaEukaryotaEukaryota:nucl

mean BP and TT

###### Domain copies per unit — mean BP and TT (log10 scale)

10,503756,89854,545,3303,930,769,428283,268,030,897

AMT29-02 — Archaea: 9.24343e+07AMT29-03 — Archaea: 5.70574e+07AMT29-04 — Archaea: 1.19437e+07AMT29-05 — Archaea: 3.6543e+07AMT29-06 — Archaea: 2.85623e+07AMT29-07 — Archaea: 2.16735e+07AMT29-08 — Archaea: 6.62742e+06AMT29-09 — Archaea: 6.33142e+06AMT29-10 — Archaea: 4.9824e+06AMT29-11 — Archaea: 1.06897e+07AMT29-12 — Archaea: 7.38541e+06AMT29-13 — Archaea: 8.75224e+06AMT29-14 — Archaea: 4.08391e+06AMT29-15 — Archaea: 5.32631e+06AMT29-16 — Archaea: 9.3265e+06AMT29-17 — Archaea: 1.54817e+06AMT29-18 — Archaea: 8.00807e+06AMT29-19 — Archaea: 5.34869e+06AMT29-20 — Archaea: 8.18785e+06AMT29-21 — Archaea: 8.55867e+06AMT29-22 — Archaea: 2.18303e+07AMT29-23 — Archaea: 9.641e+06AMT29-24 — Archaea: 3.07916e+07AMT29-25 — Archaea: 2.07426e+07AMT29-26 — Archaea: 2.97901e+07AMT29-27 — Archaea: 5.97869e+07AMT29-28 — Archaea: 2.77362e+07AMT29-29 — Archaea: 4.09306e+07AMT29-30 — Archaea: 3.54299e+07AMT29-31 — Archaea: 4.08816e+07AMT29-32 — Archaea: 2.45806e+07AMT29-33 — Archaea: 6.84493e+07AMT29-34 — Archaea: 4.70337e+07AMT29-35 — Archaea: 1.83653e+06AMT29-36 — Archaea: 4.18648e+08AMT29-37 — Archaea: 1.8567e+07AMT29-38 — Archaea: 4.50517e+07AMT29-39 — Archaea: 1.42239e+07AMT29-40 — Archaea: 9.19678e+06AMT29-41 — Archaea: 2.46593e+09AMT29-42 — Archaea: 9.83277e+06AMT29-43 — Archaea: 4.56411e+06AMT29-44 — Archaea: 1.24734e+06AMT29-45 — Archaea: 1.34777e+07AMT29-46 — Archaea: 1.05626e+07AMT29-47 — Archaea: 1.12165e+07AMT29-48 — Archaea: 3.29317e+06AMT29-49 — Archaea: 8.36516e+06AMT29-50 — Archaea: 9.35169e+06AMT29-51 — Archaea: 7.76992e+06AMT29-52 — Archaea: 8.19919e+06AMT29-53 — Archaea: 4.16816e+07AMT29-54 — Archaea: 3.74339e+06AMT29-55 — Archaea: 6.91037e+07AMT29-02 — Bacteria: 1.38597e+09AMT29-03 — Bacteria: 1.1964e+09AMT29-04 — Bacteria: 6.62144e+08AMT29-05 — Bacteria: 4.3314e+08AMT29-06 — Bacteria: 6.26628e+08AMT29-07 — Bacteria: 5.43927e+08AMT29-08 — Bacteria: 1.39922e+08AMT29-09 — Bacteria: 3.20356e+08AMT29-10 — Bacteria: 3.67293e+08AMT29-11 — Bacteria: 6.16769e+08AMT29-12 — Bacteria: 4.78012e+08AMT29-13 — Bacteria: 6.72771e+08AMT29-14 — Bacteria: 7.48094e+08AMT29-15 — Bacteria: 6.60059e+08AMT29-16 — Bacteria: 7.04341e+08AMT29-17 — Bacteria: 4.85877e+08AMT29-18 — Bacteria: 6.97273e+08AMT29-19 — Bacteria: 6.43831e+08AMT29-20 — Bacteria: 4.75804e+08AMT29-21 — Bacteria: 5.16143e+08AMT29-22 — Bacteria: 1.12614e+09AMT29-23 — Bacteria: 6.45841e+08AMT29-24 — Bacteria: 8.23294e+08AMT29-25 — Bacteria: 9.37759e+08AMT29-26 — Bacteria: 2.14535e+09AMT29-27 — Bacteria: 1.51413e+09AMT29-28 — Bacteria: 1.5464e+09AMT29-29 — Bacteria: 1.90746e+09AMT29-30 — Bacteria: 1.56033e+09AMT29-31 — Bacteria: 1.57037e+09AMT29-32 — Bacteria: 1.58112e+09AMT29-33 — Bacteria: 1.62827e+09AMT29-34 — Bacteria: 1.9426e+09AMT29-35 — Bacteria: 1.28079e+08AMT29-36 — Bacteria: 3.26159e+10AMT29-37 — Bacteria: 1.33319e+09AMT29-38 — Bacteria: 2.10707e+09AMT29-39 — Bacteria: 1.06652e+09AMT29-40 — Bacteria: 7.48568e+08AMT29-41 — Bacteria: 1.3886e+11AMT29-42 — Bacteria: 6.3731e+08AMT29-43 — Bacteria: 5.81734e+08AMT29-44 — Bacteria: 2.04508e+08AMT29-45 — Bacteria: 8.02168e+08AMT29-46 — Bacteria: 6.38341e+08AMT29-47 — Bacteria: 7.06998e+08AMT29-48 — Bacteria: 2.98859e+08AMT29-49 — Bacteria: 4.74176e+08AMT29-50 — Bacteria: 5.29233e+08AMT29-51 — Bacteria: 7.51077e+08AMT29-52 — Bacteria: 5.14116e+08AMT29-53 — Bacteria: 1.57047e+09AMT29-54 — Bacteria: 3.16673e+08AMT29-55 — Bacteria: 6.74346e+08AMT29-02 — Eukaryota: 2.91752e+08AMT29-03 — Eukaryota: 3.13295e+08AMT29-04 — Eukaryota: 1.59618e+08AMT29-05 — Eukaryota: 1.4039e+08AMT29-06 — Eukaryota: 1.32591e+08AMT29-07 — Eukaryota: 9.60641e+07AMT29-08 — Eukaryota: 3.68003e+07AMT29-09 — Eukaryota: 4.88467e+07AMT29-10 — Eukaryota: 4.54437e+07AMT29-11 — Eukaryota: 1.21215e+08AMT29-12 — Eukaryota: 8.49025e+07AMT29-13 — Eukaryota: 1.25126e+08AMT29-14 — Eukaryota: 1.20145e+08AMT29-15 — Eukaryota: 8.62272e+07AMT29-16 — Eukaryota: 1.1313e+08AMT29-17 — Eukaryota: 5.24183e+07AMT29-18 — Eukaryota: 1.2931e+08AMT29-19 — Eukaryota: 4.93829e+07AMT29-20 — Eukaryota: 6.88082e+07AMT29-21 — Eukaryota: 5.30199e+07AMT29-22 — Eukaryota: 1.02224e+08AMT29-23 — Eukaryota: 7.08387e+07AMT29-24 — Eukaryota: 4.56072e+08AMT29-25 — Eukaryota: 1.01787e+08AMT29-26 — Eukaryota: 1.96103e+08AMT29-27 — Eukaryota: 1.35747e+08AMT29-28 — Eukaryota: 1.66391e+08AMT29-29 — Eukaryota: 1.73323e+08AMT29-30 — Eukaryota: 9.93751e+07AMT29-31 — Eukaryota: 8.20014e+07AMT29-32 — Eukaryota: 2.27725e+08AMT29-33 — Eukaryota: 1.10864e+08AMT29-34 — Eukaryota: 2.25384e+08AMT29-35 — Eukaryota: 9.86882e+06AMT29-36 — Eukaryota: 1.20923e+10AMT29-37 — Eukaryota: 1.08355e+08AMT29-38 — Eukaryota: 3.04858e+08AMT29-39 — Eukaryota: 1.84235e+08AMT29-40 — Eukaryota: 9.24279e+07AMT29-41 — Eukaryota: 2.83631e+10AMT29-42 — Eukaryota: 6.11941e+07AMT29-43 — Eukaryota: 5.92278e+07AMT29-44 — Eukaryota: 5.75225e+07AMT29-45 — Eukaryota: 1.29643e+08AMT29-46 — Eukaryota: 9.27358e+07AMT29-47 — Eukaryota: 1.30071e+08AMT29-48 — Eukaryota: 9.22439e+07AMT29-49 — Eukaryota: 1.18116e+08AMT29-50 — Eukaryota: 1.04259e+08AMT29-51 — Eukaryota: 1.05732e+08AMT29-52 — Eukaryota: 9.13836e+07AMT29-53 — Eukaryota: 3.75699e+08AMT29-54 — Eukaryota: 1.21613e+08AMT29-55 — Eukaryota: 9.19967e+08AMT29-30 — Eukaryota:nucl: 137334AMT29-54 — Eukaryota:nucl: 89161.5AMT29-02AMT29-03AMT29-04AMT29-05AMT29-06AMT29-07AMT29-08AMT29-09AMT29-10AMT29-11AMT29-12AMT29-13AMT29-14AMT29-15AMT29-16AMT29-17AMT29-18AMT29-19AMT29-20AMT29-21AMT29-22AMT29-23AMT29-24AMT29-25AMT29-26AMT29-27AMT29-28AMT29-29AMT29-30AMT29-31AMT29-32AMT29-33AMT29-34AMT29-35AMT29-36AMT29-37AMT29-38AMT29-39AMT29-40AMT29-41AMT29-42AMT29-43AMT29-44AMT29-45AMT29-46AMT29-47AMT29-48AMT29-49AMT29-50AMT29-51AMT29-52AMT29-53AMT29-54AMT29-55

ArchaeaBacteriaEukaryotaEukaryota:nucl

mean DR and TT

###### Domain copies per unit — mean DR and TT (log10 scale)

13,172865,96956,931,9183,742,908,769246,072,265,340

AMT29-02 — Archaea: 1.05746e+08AMT29-03 — Archaea: 6.72733e+07AMT29-04 — Archaea: 1.38486e+07AMT29-05 — Archaea: 3.94508e+07AMT29-06 — Archaea: 3.40362e+07AMT29-07 — Archaea: 2.52557e+07AMT29-08 — Archaea: 7.85007e+06AMT29-09 — Archaea: 7.14863e+06AMT29-10 — Archaea: 5.20068e+06AMT29-11 — Archaea: 1.15294e+07AMT29-12 — Archaea: 7.85398e+06AMT29-13 — Archaea: 8.97928e+06AMT29-14 — Archaea: 4.22071e+06AMT29-15 — Archaea: 5.20726e+06AMT29-16 — Archaea: 9.32088e+06AMT29-17 — Archaea: 1.56011e+06AMT29-18 — Archaea: 8.96982e+06AMT29-19 — Archaea: 5.85937e+06AMT29-20 — Archaea: 8.85952e+06AMT29-21 — Archaea: 8.88331e+06AMT29-22 — Archaea: 2.38577e+07AMT29-23 — Archaea: 1.0504e+07AMT29-24 — Archaea: 3.31691e+07AMT29-25 — Archaea: 2.17197e+07AMT29-26 — Archaea: 3.31719e+07AMT29-27 — Archaea: 6.52e+07AMT29-28 — Archaea: 3.35708e+07AMT29-29 — Archaea: 4.0796e+07AMT29-30 — Archaea: 3.93691e+07AMT29-31 — Archaea: 4.53192e+07AMT29-32 — Archaea: 3.07509e+07AMT29-33 — Archaea: 7.88719e+07AMT29-34 — Archaea: 4.8257e+07AMT29-35 — Archaea: 2.17447e+06AMT29-36 — Archaea: 3.47721e+08AMT29-37 — Archaea: 1.95921e+07AMT29-38 — Archaea: 5.19643e+07AMT29-39 — Archaea: 1.44308e+07AMT29-40 — Archaea: 9.14391e+06AMT29-41 — Archaea: 2.17515e+09AMT29-42 — Archaea: 1.03145e+07AMT29-43 — Archaea: 5.15406e+06AMT29-44 — Archaea: 1.37195e+06AMT29-45 — Archaea: 1.31895e+07AMT29-46 — Archaea: 1.10719e+07AMT29-47 — Archaea: 1.11378e+07AMT29-48 — Archaea: 3.54441e+06AMT29-49 — Archaea: 8.51607e+06AMT29-50 — Archaea: 1.02738e+07AMT29-51 — Archaea: 7.23594e+06AMT29-52 — Archaea: 8.93767e+06AMT29-53 — Archaea: 4.29667e+07AMT29-54 — Archaea: 4.48397e+06AMT29-55 — Archaea: 7.46e+07AMT29-02 — Bacteria: 1.58557e+09AMT29-03 — Bacteria: 1.41061e+09AMT29-04 — Bacteria: 7.67746e+08AMT29-05 — Bacteria: 4.67605e+08AMT29-06 — Bacteria: 7.4672e+08AMT29-07 — Bacteria: 6.33826e+08AMT29-08 — Bacteria: 1.65735e+08AMT29-09 — Bacteria: 3.61705e+08AMT29-10 — Bacteria: 3.83384e+08AMT29-11 — Bacteria: 6.65218e+08AMT29-12 — Bacteria: 5.08339e+08AMT29-13 — Bacteria: 6.90223e+08AMT29-14 — Bacteria: 7.73153e+08AMT29-15 — Bacteria: 6.45306e+08AMT29-16 — Bacteria: 7.03917e+08AMT29-17 — Bacteria: 4.89623e+08AMT29-18 — Bacteria: 7.81014e+08AMT29-19 — Bacteria: 7.05303e+08AMT29-20 — Bacteria: 5.14835e+08AMT29-21 — Bacteria: 5.3572e+08AMT29-22 — Bacteria: 1.23072e+09AMT29-23 — Bacteria: 7.03652e+08AMT29-24 — Bacteria: 8.86862e+08AMT29-25 — Bacteria: 9.8193e+08AMT29-26 — Bacteria: 2.3889e+09AMT29-27 — Bacteria: 1.65122e+09AMT29-28 — Bacteria: 1.8717e+09AMT29-29 — Bacteria: 1.90119e+09AMT29-30 — Bacteria: 1.73381e+09AMT29-31 — Bacteria: 1.74083e+09AMT29-32 — Bacteria: 1.97801e+09AMT29-33 — Bacteria: 1.87621e+09AMT29-34 — Bacteria: 1.99312e+09AMT29-35 — Bacteria: 1.51647e+08AMT29-36 — Bacteria: 2.70902e+10AMT29-37 — Bacteria: 1.4068e+09AMT29-38 — Bacteria: 2.43037e+09AMT29-39 — Bacteria: 1.08203e+09AMT29-40 — Bacteria: 7.44265e+08AMT29-41 — Bacteria: 1.22486e+11AMT29-42 — Bacteria: 6.68535e+08AMT29-43 — Bacteria: 6.56928e+08AMT29-44 — Bacteria: 2.24937e+08AMT29-45 — Bacteria: 7.85016e+08AMT29-46 — Bacteria: 6.69118e+08AMT29-47 — Bacteria: 7.02041e+08AMT29-48 — Bacteria: 3.21659e+08AMT29-49 — Bacteria: 4.82731e+08AMT29-50 — Bacteria: 5.81416e+08AMT29-51 — Bacteria: 6.99461e+08AMT29-52 — Bacteria: 5.60421e+08AMT29-53 — Bacteria: 1.61889e+09AMT29-54 — Bacteria: 3.79323e+08AMT29-55 — Bacteria: 7.27982e+08AMT29-02 — Eukaryota: 3.33768e+08AMT29-03 — Eukaryota: 3.69389e+08AMT29-04 — Eukaryota: 1.85075e+08AMT29-05 — Eukaryota: 1.51561e+08AMT29-06 — Eukaryota: 1.58001e+08AMT29-07 — Eukaryota: 1.11941e+08AMT29-08 — Eukaryota: 4.35894e+07AMT29-09 — Eukaryota: 5.51515e+07AMT29-10 — Eukaryota: 4.74346e+07AMT29-11 — Eukaryota: 1.30737e+08AMT29-12 — Eukaryota: 9.02892e+07AMT29-13 — Eukaryota: 1.28371e+08AMT29-14 — Eukaryota: 1.24169e+08AMT29-15 — Eukaryota: 8.42999e+07AMT29-16 — Eukaryota: 1.13062e+08AMT29-17 — Eukaryota: 5.28224e+07AMT29-18 — Eukaryota: 1.4484e+08AMT29-19 — Eukaryota: 5.40979e+07AMT29-20 — Eukaryota: 7.44527e+07AMT29-21 — Eukaryota: 5.50309e+07AMT29-22 — Eukaryota: 1.11717e+08AMT29-23 — Eukaryota: 7.71797e+07AMT29-24 — Eukaryota: 4.91287e+08AMT29-25 — Eukaryota: 1.06581e+08AMT29-26 — Eukaryota: 2.18365e+08AMT29-27 — Eukaryota: 1.48038e+08AMT29-28 — Eukaryota: 2.01393e+08AMT29-29 — Eukaryota: 1.72754e+08AMT29-30 — Eukaryota: 1.10424e+08AMT29-31 — Eukaryota: 9.09025e+07AMT29-32 — Eukaryota: 2.84889e+08AMT29-33 — Eukaryota: 1.27745e+08AMT29-34 — Eukaryota: 2.31246e+08AMT29-35 — Eukaryota: 1.16848e+07AMT29-36 — Eukaryota: 1.00436e+10AMT29-37 — Eukaryota: 1.14337e+08AMT29-38 — Eukaryota: 3.51634e+08AMT29-39 — Eukaryota: 1.86915e+08AMT29-40 — Eukaryota: 9.18965e+07AMT29-41 — Eukaryota: 2.50186e+10AMT29-42 — Eukaryota: 6.41922e+07AMT29-43 — Eukaryota: 6.68835e+07AMT29-44 — Eukaryota: 6.32687e+07AMT29-45 — Eukaryota: 1.26871e+08AMT29-46 — Eukaryota: 9.7207e+07AMT29-47 — Eukaryota: 1.29159e+08AMT29-48 — Eukaryota: 9.92812e+07AMT29-49 — Eukaryota: 1.20247e+08AMT29-50 — Eukaryota: 1.14539e+08AMT29-51 — Eukaryota: 9.84654e+07AMT29-52 — Eukaryota: 9.96143e+07AMT29-53 — Eukaryota: 3.87282e+08AMT29-54 — Eukaryota: 1.45673e+08AMT29-55 — Eukaryota: 9.93139e+08AMT29-30 — Eukaryota:nucl: 152603AMT29-54 — Eukaryota:nucl: 106801AMT29-02AMT29-03AMT29-04AMT29-05AMT29-06AMT29-07AMT29-08AMT29-09AMT29-10AMT29-11AMT29-12AMT29-13AMT29-14AMT29-15AMT29-16AMT29-17AMT29-18AMT29-19AMT29-20AMT29-21AMT29-22AMT29-23AMT29-24AMT29-25AMT29-26AMT29-27AMT29-28AMT29-29AMT29-30AMT29-31AMT29-32AMT29-33AMT29-34AMT29-35AMT29-36AMT29-37AMT29-38AMT29-39AMT29-40AMT29-41AMT29-42AMT29-43AMT29-44AMT29-45AMT29-46AMT29-47AMT29-48AMT29-49AMT29-50AMT29-51AMT29-52AMT29-53AMT29-54AMT29-55

ArchaeaBacteriaEukaryotaEukaryota:nucl

 
